# An Ouroboros network: a Black Queen mechanism facilitating the paradox of the plankton

**DOI:** 10.64898/2026.12.02.770847

**Authors:** Marcelo M. Barreto Filho, Avangelos C. Barley, Gwen Jimenez, J. Jeffrey Morris

## Abstract

*Prochlorococcus* and *Parasynechococcus* thrive and coexist in oligotrophic oceans. In co-cultures with the helper bacterium *Alteromonas macleodii* under different pCO₂, these organisms showed negative frequency-dependent interactions, enabling coexistence on a single limiting nutrient. This stability persisted across gradients of temperature, light, and nutrient ratio, and in strains evolved separately for 500 generations, with temperature exerting the strongest effect on relative fitness. By integrating culture experiments, transcriptomics, and mathematical modelling, we showed coexistence was ultimately dependent on the Black Queen helper effect wherein *A. macleodii* protects *Prochlorococcus* from oxidative stress, but also involved phosphorus competition and differential carbon exudation by the two cyanobacteria. Modelling revealed a feasible coexistence space when *Prochlorococcus’* carbon exudation cannot sustain a sufficiently large *A. macleodii* population for protection against hydrogen peroxide and depends on carbon supplementation from *Parasynechococcus* to maximize its growth rate. As a superior phosphorus competitor, *Prochlorococcus* must keep carbon exudation low to preserve this dependence, since matching *Parasynechococcus* would exclude it through phosphorus competition, collapsing *A. macleodii* and raising *Prochlorococcus’* mortality. These interactions formed a self-regulating “Ouroboros network” of feedbacks, where each species’ metabolic success indirectly limits its own fitness, offering an alternative mechanistic resolution to the paradox of the plankton.

## Background

The picocyanobacterial genera *Prochlorococcus* and *Parasynechococcus* play a key role in marine primary production [1,2]. While both taxa coexist throughout the temperate and tropical oceans, both bottom-up (e.g., nutrients, light, temperature), and top-down (e.g., predation, competition, allelopathy) factors control their relative fitness, leading to ratios that vary over many orders of magnitude in different waters [1–7]. Whereas *Parasynechococcus* strains tend to have higher intrinsic growth rates under conditions of nutrient abundance, the small size and streamlined metabolism of *Prochlorococcus* strains make them superior competitors under conditions of nutrient or light limitation. Competition between the two groups can also be influenced by interactions with other members of their communities; for instance, interactions with heterotrophic bacteria can affect nutrient availability [8,9] or determine thermal niches [10]. Moreover, the exchange of various goods and services within marine phytoplankton communities [11] suggests that the evolutionary forces driving *Parasynechococcus:Prochlorococcus* interactions are heavily influenced by Black Queen (BQ) interactions caused by leaky biological functions [12,13]. BQ interactions occur when a biological function is partially available to the broader community, creating an evolutionary incentive for individual community members to stop performing the function and instead to become dependent “beneficiaries” as a resource-saving strategy, leaving other individuals as “helpers” who perform the function for the entire community. As a result, a range of responses is predicted for beneficiaries including decreased gene expression [14] and complete gene loss [13].

BQ interactions can be affected by changing environmental conditions, leading to instability. For example, *Prochlorococcus* lacks the enzyme catalase and relies on co-occurring helper organisms to protect it from hydrogen peroxide [15]. However, in co-cultures under projected future pCO₂ levels, the helper *Alteromonas macleodii* reduced expression of its catalase gene, resulting in growth defects in *Prochlorococcus* [16]. As the majority of catalase transcripts in the ocean come from a minority of taxa [17] and catalase-deficient strains are common [18], similar disruptions may reduce the fitness and productivity of *Prochlorococcus* and other current beneficiaries under future CO₂ conditions. Moreover, BQ interactions can be strengthened or weakened over time. Recent evidence from laboratory evolution experiments with *Prochlorococcus*:*A. macleodii* co-cultures [19] showed that *Prochlorococcus* has the adaptive capacity to reduce its dependence on antioxidant help, raising the question of why it does not do so in more complex natural communities.

*Prochlorococcus* and *A. macleodii* occupy different trophic levels, but BQ interactions also appeared to stabilize coexistence in *Prochlorococcus:Parasynechococcus* co-cultures where strong, direct competition over nutrients occurs [20]. In these experiments, both genera coexisted on a single limiting nutrient, despite *Parasynechococcus* having a higher growth rate in unialgal culture under the experimental conditions. Such coexistence is incompatible with the ‘competitive exclusion’ principle [21], a fundamental paradox in ecology known as the “paradox of the plankton” [22]. Instead, these co-cultures exhibited negative frequency dependence of fitness, with each cyanobacterium having higher relative fitness when it was initially rare. These co-cultures also included *A. macleodii*, which was shown in a similar experiment to cause the competitive exclusion of a different strain of *Parasynechococcus* by *Prochlorococcus* due to competition with *A. macleodii* over limiting N [23].

The stable coexistence of all three strains in this system was suggestive of a non-hierarchical circular interference network between the three [24] similar to the game rock-paper-scissors (RPS). RPS dynamics have been observed in several laboratory co-culture systems, including toxin-producing, toxin-resistant, and toxin-susceptible *Escherichia coli* strains [25] and continuous cultures of bacteriophage with sensitive and resistant strains of their hosts [26–28]. RPS dynamics have also been suggested to stabilize coexistence in natural microbial and plant communities [29,30], and models have been presented that suggest RPS may play a major role in preserving diversity across ecosystems [31]. Other forms of interference network have also been described, including negative feedback loops that can cause oscillations [32,33] and ecological facilitation, where one species suppresses a competitor and indirectly benefits another (‘the enemy of my enemy is my friend’) [34], which can maintain coexistence through mutual positive effects rather than cyclical competition.

Here, we expanded our study of the stable coexistence of *Prochlorococcus* MIT9312, *Parasynechococcus* CC9311, and *A. macleodii* EZ55 co-cultures to include ecological and evolutionary gradients similar to those under which these organisms coexist in the present and/or future ocean. Our goals were i) to determine if the negative frequency dependent relationship was stable or merely a coincidence of the conditions we chose for our initial experiment [20]; ii) to ascertain what mechanisms allowed coexistence, and iii) to investigate whether these mechanisms were relevant to natural communities. Our findings showed that coexistence was generally stable, only beginning to break down under temperatures at the upper edge of *Parasynechococcus*’ tolerance range. We found that interactions among these organisms formed a self-regulating network of negative feedback loops which we propose to call an “Ouroboros network”, where each species’ success limits its own dominance through indirect community effects, stabilizing coexistence without strict resource partitioning.

## Methods

### (a) Strains

All organisms were previously obtained as described in [35]. Five ancestral and four evolved clones each of *Prochlorococcus* sp. MIT9312 and *Parasynechococcus* sp. CC9311 were used. Evolved organisms were obtained by approximately 500 generations of semi-continuous culture growth in single-algal cultures at either modern (400 ppm) or projected year 2100 (800 ppm) pCO₂ [19]. Each organism was previously paired with a pure, clonal culture of the heterotrophic bacterium *A. macleodii* EZ55; evolved cultures contained the *A. macleodii* populations that they evolved alongside.

### (b) Culture conditions

All cultures were grown according to our previously described methods [35]. Stock cultures were maintained in a Percival growth chamber under cool fluorescent lights at 22° C with luminosity at 88 μmol photons m^-2^ s^-1^ on a 14:10 light:dark cycle in PEv medium (N:P ratio 16:1) [19]. For the ecological gradients, tested conditions were modified from these standard conditions by changing one parameter (e.g., temperature, light level, or N:P ratio) per experiment. For nutrient experiments, the N:P ratio was manipulated by lowering or increasing P to 0.2 μM or 20 μM of NaH_2_PO_4_, respectively (N:P ratios either 16:0.1, 16:1, or 16:10 for low, standard, and high respectively). Light levels were manipulated by positioning the culture racks closer to or farther from the light source for *Prochlorococcus*-only cultures or by applying neutral density net screens around the rotating tissue culture wheel for *Parasynechococcus*-only cultures and three-way competing cultures. Due to their small size, *Prochlorococcus* cells do not settle in static tubes, allowing experiments to be performed in space-saving racks instead of rotating culture wheels. For low (LL), standard, and high light (HL) conditions, three consecutive measurements using a light meter (LI-250A, LI-COR Biosciences) were averaged; chosen light levels were 11, 88, and 127 μmol photons m^-2^ s^-1^ respectively. For temperature ranges, Percival growth chambers were set at 20°C, 22°C, 24°C, and 26°C. Evolved cultures were assayed at their evolutionary conditions (either 400 or 800 ppm pCO₂) according to [16,20]. Carbonate chemistry was assessed as previously described [35] and is reported in Table S1.

### (c) Growth experiments

Two-way (each cyanobacterium plus *A. macleodii*) and three-way (both cyanobacteria plus *A. macleodii*) ancestral and evolved competing cultures were performed. Growth was assessed by flow cytometry with a Guava HT1 Flow Cytometer (Luminex Corporation, Austin, TX, USA). Cyanobacterial populations were gated using forward scatter (FSC) versus FL3 (i.e., red/660 nm) two-dimensional dot plots which clearly segregated *Prochlorococcus* and *Parasynechococcus* populations. Daily sampling was performed and whenever cell densities reached a cell concentration of approximately 1×10^6^ cells mL^-1^ for *Prochlorococcus* and/or 1×10^5^ cells mL^-1^ for *Parasynechococcus,* cultures were diluted 26-fold into fresh media set to the same conditions.

Prior to data collection, *Prochlorococcus* and *Parasynechococcus* two-way cultures were acclimated to the experimental conditions for approximately 10 generations (i.e., two transfer cycles). Three-way cultures were obtained by pairing cultures of ancestral (n=5) or evolved (n=4) *Prochlorococcus* and *Parasynechococcus*. A minimum of 3 subsequent transfers were performed for each pair. Initial cell ratios were determined by varying the initial amount of *Prochlorococcus* added: the initial concentration of *Parasynechococcus* was kept at 10^4^ cells mL^-1^, while the concentration of *Prochlorococcus* was either 10^5^ cells mL^-1^ (ratio 10:1 *Prochlorococcus*:*Parasynechococcus*) or 10^3^ cells mL^-1^ (ratio 1:10). Transfers were performed whenever either organism reached its cut-off concentration.

*A. macleodii* abundance was determined every second day using SYBR Green according to [36,37]. Briefly, samples were diluted 1:10 and stained with a 10X (1:1000 (vol/vol)) SYBR Green I solution followed by 30 min incubation in the dark. Bacterial populations were then gated using FSC versus FL1 (i.e., green/528 nm) two-dimensional dot plots.

For RNA preparations, evolved two-way as well as three-way co-cultures were grown under standard conditions. Acclimated cultures were split from a single co-culture to five technical replicate tubes, which were allowed to reach their cut-off concentrations. For three-way competing cultures, unique clone pairs at two different starting ratios (i.e., 10:1 and 1:10) were pooled together totaling five and four biological replicates for ancestral and evolved cultures, respectively. Thus, the *Prochlorococcus:Parasynechococcus* ratio at the time of RNA collection was averaged across high and low frequencies of *Prochlorococcus* cultures. Biomass was harvested by manual syringe filtration using 0.2 μm polycarbonate filters mounted in bleach-cleaned Swinnex (Millipore) filter holders [16]. Transcripts from ancestral two-way co-cultures were obtained previously [16,35].

### (d) Nutrient limitation experiments

The potential effect of nutrient-limitation in competing cultures was also analyzed. Briefly, three-way cultures were grown as in standard conditions and spent media were collected by removing cells by vacuum filtration through 0.2 μm polycarbonate filters. Previously acclimated and exponentially growing *Prochlorococcus* and *Parasynechococcus* two-way cultures were then inoculated into spent media with either no addition or amended with N and P to match fresh PEv concentrations.

### (e) Photosynthetic efficiency

Active fluorescence parameters were measured with a Satlantic Fast Induction and Relaxation (FIRe) fluorometer according to [38]. Variable fluorescence (Fv/Fm) was determined using rapid single turnovers (ST) of PSII. Fm(MT) was determined using a longer series of flashes to induce multiple turnovers that exhausted the plastoquinone pool. Fm(MT/ST) is an estimate of the ratio of plastoquinone to other downstream components of the electron transport chain in photosystem II reaction centers [39]. *Prochlorococcus* was assayed using the standard settings of 80 μs per ST flash and a 20 ms MT exposure. Phycoerythrin-rich *Parasynechococcus* strains like CC9311 have divergent light-harvesting strategies [40] and are slower to saturate than other phytoplankton [41]; we thus modified the FIRe protocol for *Parasynechococcus* by extending the ST flash to 400 μs and the MT exposure to 500 ms.

### (f) RNA library preparation and sequencing

RNA extraction was performed with the RNeasy Mini Kit (Qiagen, Valencia, CA, USA) with a small modification of the lysis step [16]. Library preparation began with quality assessment of the RNA using the Agilent 2100 Bioanalyzer (Agilent, Santa Clara, CA). RNA with an RNA Integrity Number (RIN) of ≥7.0 was used for sequencing library preparation. The RNA was converted to a sequencing ready library using the NEBNext Ultra II Directional RNA library kit with polyA selection as per the manufacturer’s instructions (NEB, Ipswich, MA). The cDNA libraries were quantitated using qPCR in a Roche LightCycler 480 with the Kapa Biosystems kit for Illumina library quantitation (Kapa Biosystems, Woburn, MA) prior to cluster generation. mRNA sequencing was performed on the Illumina NovaSeq6000 as described by the manufacturer (Illumina Inc., San Diego, CA) in the UAB Heflin Center Genomics Core Laboratory.

### (g) Gene expression analysis

Differentially expressed genes (DEGs) were determined separately for ancestral and evolved conditions. All reads from our prior investigation with ancestral two-way *Prochlorococcus*, *Parasynechococcus*, and *A. macleodii* at 400 ppm pCO₂ [16,35] and all reads from this study were used collectively. Sequence reads were processed at the sequencing facility into FASTQ files. The function *qualityScores* was used to evaluate FASTQ quality score distribution.

We performed a modified version of our earlier pipeline [35] in R v4.3.1 [42], with the difference that the alignment was performed with STAR [43]. Reference genomes were obtained as before [35]. Some of the options to STAR were modified from standard to allow the alignment of shorter reads with only few mismatches (outFilterScoreMinOverLread 0.2, outFilterMatchNminOverLread 0.2, outFilterMismatchNoverLmax 0.1) [44]. Prior to alignment, genome indices were created using the function *genomeGenerate* from STAR. The generated BAM files were counted using the function *featureCounts* from Rsubread [45] with the field “strandSpecific” in the config file set to 2 (i.e., reads that map only to the reverse strand were counted). Because the libraries were stranded for the three-way competing batch but unstranded for our earlier two-way co-cultures, the latter yielded roughly twice as many mapped reads when processed with unstranded counting. To ensure consistency and comparability across batches, we applied reverse-strand-only counting uniformly to all samples. This approach is suitable for bacterial RNA-seq when the primary focus is gene-level differential expression, and we confirmed that both batches yielded similar percentages of reads mapped to the reference genomes under this harmonized counting mode.

DEG statistical analysis was conducted with edgeR [46]. Prior to analysis, libraries were normalized to account for batch differences using the function *downsampleCounts* from the package metaseqR2 [47,48]. Subsequently, the function filterByExpr was used to determine which genes had sufficiently large counts to be retained in the analysis. Remaining counts were normalized using the function calcNormFactors to eliminate composition bias between libraries. Common, trend, and tag-wise dispersions were estimated using the functions *estimateGLMCommonDisp, estimateGLMTrendedDisp,* and *estimateGLMTagwiseDisp.* Design matrices were prepared to test for DEGs between three-way and two-way culture conditions. Three-way *A. macleodii* was also compared to *A. macleodii* from two-way *Prochlorococcus* (i.e., the effect of introducing *Parasynechococcus*) and *Parasynechococcus* (i.e., the effect of introducing *Prochlorococcus*) cultures separately. Then, the function *glmQLFit* was used to fit quasi-likelihood negative binomial generalized log-linear models to our normalized count data considering the effects of our experimental design parameters. Subsequently, genewise statistical tests were performed using the function glmQLFTest for each contrast. Significant differential expression was defined as false discovery rate (FDR) ≤ 0.05 and absolute log fold change (|logFC|) ≥ 1 in pairwise comparisons within our model. DEGs were analyzed using Over Representation Analysis (ORA) with the function enrichKEGG in clusterProfiler [49]. Shared overrepresented pathways across conditions were identified using the venn.diagram function in the R package VennDiagram [50].

The main goal of our transcriptomics analysis was to identify functional genes (e.g., carbon, N and P metabolism, and stress response) which could explain continued coexistence in three-way competing cultures across ecological gradients and after evolutionary change. It is important to point out that we did not make any contrast comparisons between ancestral and evolved cultures. This is because after 500 generations of evolution, evolved strains became genetically different with distinct metabolic functions compared to the ancestral lineages [19]. This could further complicate interpretations of DEG results between three and two-way cultures and was left for future evolution-specific work. Moreover, the pCO₂ effect was not considered in evolved cocultures. After applying the function *selectModel* of the R package limma, which selects the best fitting linear model for each gene by Bayesian Information Criterion (BIC), the optimal model considered the difference between three and two-way competing co-cultures. The different evolutionary pCO₂ conditions were comparatively unimportant (the model without pCO₂ was preferred for >85% of genes). Thus, we eliminated the pCO₂ effect to simplify our models.

### (h) Cell death experiments

Markers of regulated cell death (RCD) — genetically controlled, stress-induced mortality [51,52]—were investigated in two- and three-way cultures using flow cytometry, including DEVDase activity — enzymatic cleavage of the DEVD (Asp-Glu-Val-Asp) peptide substrate, typically performed by executioner caspases-3/7 in metazoans [53,54] — and intracellular HOOH. Intracellular HOOH content was measured according to our previously described methods in *A. macleodii* using the mean log green fluorescence of DCFH-DA (Sigma Aldrich) stained cells [35]. A HOOH-positive control was conducted by treating exponentially growing healthy *Prochlorococcus* and *Parasynechococcus* cells with 1 mM HOOH for 1 h to induce oxidative stress (electronic supplementary material, figure S1). DEVDase activity was measured using the Caspase 3/7 Activity kit (AAT Bioquest, catalog no. 22823, USA). For protocol validation we used *Saccharomyces cerevisiae* strains with wild type (BY4741), RCD-resistant metacaspase (mca1), and RCD-sensitive knockout strains (fis1) [55], inducing RCD by exposure to 3 mM HOOH for 200 min [56]. DEVDase activity was assessed after a 3 h incubation with Caspase-3/7 Green and Propidium Iodide (PI) reagents according to the manufacturer’s protocol. Cells were analyzed by flow cytometry with red (660 nm) and green channels (528 nm) (electronic supplementary material, figure S2). For each cyanobacterium, DEVDase-positive controls for setting flow cytometry green channel gates were prepared by exposing exponentially growing cultures to 1 mM HOOH for 200 min (electronic supplementary material, figure S3). For DEVDase detection experiments, 0.5 mL aliquots were harvested every second day, incubated with caspase 3/7 detection reagent at standard growth conditions for 3 h, washed twice by centrifugation (10,000 × g for 5 min), and resuspended in 0.5 mL filtered PEv medium for flow cytometric analyses.

Since all cultures had *A. macleodii*, a control was performed to determine if *A. macleodii* would interfere with these assays. Because the Caspase-3/7 Green reagent stain is also green, staining with SYBR Green was not possible. Therefore, to allow visualization of *A. macleodii* in the flow cytometer, cells were first fixed with 0.05% (w/v) glutaraldehyde (final concentration at 0.005%) for 15 min and then stained with PI, which can only enter cells with compromised membranes. Since all cells were dead, *A. macleodii* cells exhibited red fluorescence. According to the Caspase-3/7 Activity kit manufacturer’s instructions (AAT Bioquest, catalog no. 22823, USA), DEVDase detection is not affected by the fixation procedure. No DEVDase activity could be detected in *A. macleodii* (electronic supplementary material, figure S4).

### (i) Statistical analysis

All statistical analyses were performed with R (v4.3.1) [42]. Growth parameters were estimated using the *lr* function. The exponential (μ) and Malthusian (*m*) growth rates were determined for all transfers of each clonal replicate across treatments following Hennon et al. [16]. The distinction between these two growth metrics lies in the fact that Malthusian growth rates are determined by the overall duration needed for a culture to achieve a specified transfer cell density after being moved into fresh media. This calculation includes the post-transfer lag periods and other deviations from exponential population growth. For μ, cell densities were log-transformed and at least 3 consecutive points were selected for linear regression, with the resulting slope representing μ [57]. Only values with regression R^2^ > 0.9 were used for further analysis. For determining *m*, the initial (*N_0_*) and final (*N_t_*) cell concentrations and the elapsed time *t* were selected and applied to *m =* ln(*N_t_*/*N_0_*)/*t*. Subsequent analysis was conducted for μ and *m* as well as photophysiological parameters using linear models with treatments and phytoplankton strain as categorical variables. Post-hoc analyses were performed with estimated marginal means (EMMs) [58] using the package *emmeans* [59]. Contrasts were performed between and within strains, and P values were from Tukey tests for multiple comparisons. Where both treatment and strain were significant linear predictors of the dependent variable, we tested for significant interactions between the two. Linear model fits were checked visually for normality and homoscedasticity of residuals; where these were violated, we used the Box-Cox procedure to find an optimal power transformation [60].

For three-way cultures we calculated several parameters describing relative fitness and negative frequency dependence. Relative fitness of *Prochlorococcus* was calculated by subtracting the *Parasynechococcus* growth rate from the *Prochlorococcus* growth rate [61]. The strength of negative frequency dependence was calculated as the slope of the regression of relative fitness on initial *Prochlorococcus* frequency for a given condition, and the equilibrium frequency (*E_f_*) was defined as the x-intercept of this regression line. Statistical significance of differences in negative frequency dependence slopes between conditions was estimated using the function *emtrends* in the package *emmeans*. P values for comparisons were from Bonferroni-corrected Tukey tests. To determine statistical significance of differences in *E_f_* between conditions, the 95% confidence intervals for *E_f_* were calculated for each condition by bootstrap-t bias-corrected, accelerated bootstrapping (BCa) [62] of the x-intercept data using the R functions *boot* and *boot.ci* of the package *boot* [63]. The bootstrap-t BCa was chosen because it is recommended for dealing with skewness and small datasets. The association between *E_f_* and *Prochlorococcus’* relative fitness across treatments was quantified using the Spearman correlation coefficient calculated using *cor.test* in R.

Cyanobacterial growth curve slopes were compared across spent media treatments using linear models with emtrends (Tukey-adjusted). For cell death analyses, DEVDase activity (%) and intracellular ROS levels (i.e., mean log of green fluorescence) were analyzed using linear models and *emmeans* as previously described. The linear relationships between intracellular ROS burden, measured as log-scale green fluorescence from flow cytometry, and the initial relative abundance of *Prochlorococcus* in three-way co-cultures were assessed using Pearson’s correlation coefficient (r). This approach was justified as the log-transformed fluorescence values met the parametric linear model assumptions of normality and homoscedasticity. Conversely, the relationship between DEVDase activity, indicated by the percentage of caspase-positive cells, and the initial relative abundance of *Prochlorococcus* was analyzed using the non-parametric Spearman’s rank correlation (ρ). This method was chosen due to the raw percentage data’s positive right-skewness and non-normal residuals, which contravened the assumptions of linear regression. Prior to statistical analysis of *A. macleodii* cell counts, log transformation was performed. The effect of each treatment, three-way vs two-way conditions and species on *A. macleodii* abundance was assayed using linear models and *emmeans* as before. A regression model for the association of *A. macleodii* abundance with cyanobacterial growth rates, Fv/Fm, Fm(MT/ST) and ecological gradients was also performed.

### (j) Mathematical modelling

One-, two-, and three-way cultures were modeled as chemostats using differential equations. Our experiments were performed as semi-continuous cultures, which are approximations of chemostats using batch culture methods [16]. In general, the assumptions of a chemostat system should make coexistence more difficult to achieve compared to the more complex conditions (e.g., changing cell densities, diel light conditions) of our experiments, so we expected that this modelling choice was a conservative approach for examining the robustness of our hypothesized coexistence model. The full modeling approach is described in the electronic supplemental material (Appendix 1). Symbolic solutions for mathematical models were achieved with algebraic assistance from Wolfram v. 14.3. Numerical solutions were computed using the *ode* function in the *deSolve* package in R [64]. Heatmap visualizations were created using the *pheatmap* R package.

## Results

### (a) Growth rates

#### Cyanobacterial two-way competing growth rates

In two-way cultures, N:P ratio did not significantly affect growth rates of either *Prochlorococcus* or *Parasynechococcus* (electronic supplementary figure S5a,d). There were no within-genus differences in exponential growth rate (μ), but *Prochlorococcus* Malthusian growth rate (*m*) was significantly decreased in the lowest light condition and *Parasynechococcus m* was significantly lower in the “standard” light conditions compared to higher or lower intensities (electronic supplementary figure S5b,e). *Prochlorococcus* and *Parasynechococcus* populations collected after experimental evolution for 500 generations under either present day or year 2100 pCO₂ conditions [19] grew significantly faster than their ancestors (electronic supplementary figure S5g,h). *Parasynechococcus* had significantly higher growth rates compared to *Prochlorococcus* under all nutrient, light, and evolutionary conditions.

For temperature, substantial variation for both μ and *m* was found within strains (electronic supplementary figure S5c,f). *Prochlorococcus* growth rates generally increased with temperature. *Parasynechococcus* growth rates, however, peaked at 24°C with a significant decrease at 26°C for *m*. Between genera, *Parasynechococcus* grew significantly faster than *Prochlorococcus* at lower temperatures, but this gap decreased as temperature increased and the growth rates of the two were nearly identical at the highest temperature tested, 26°C. When we considered all the data together (excluding the evolved pCO₂ lines), temperature and genus remained the only variables significantly affecting growth rates in two-way cultures, with nearly identical trends to those observed when non-temperature variables were held at standard values (Fig. 1).

**Figure 1.**
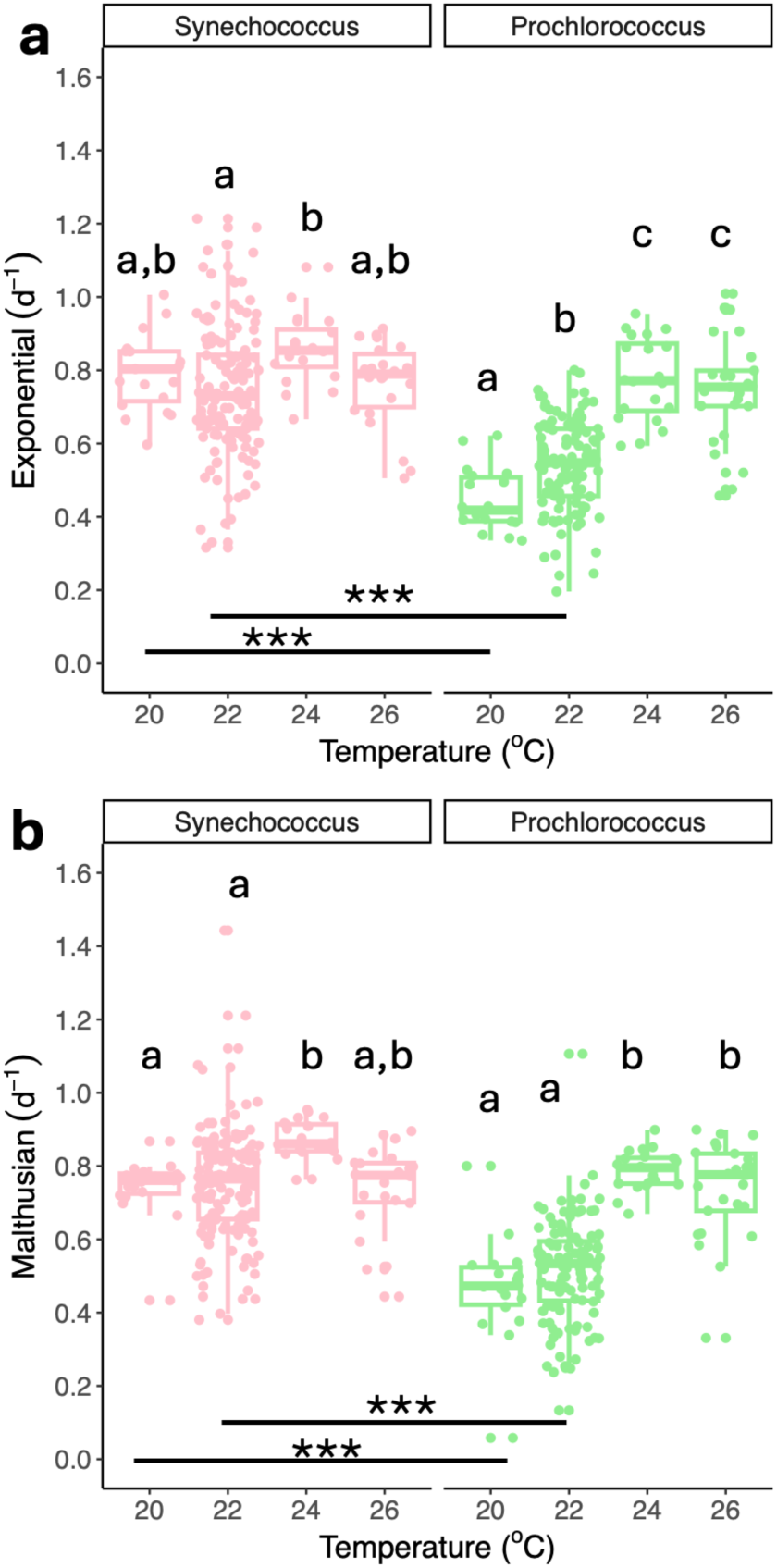
Exponential (a) and Malthusian (b) growth rates of *Parasynechococcus* (pink) and *Prochlorococcus* (green) across temperatures in two-way co-cultures. Boxes show interquartile range with median; whiskers extend to 1.5×IQR; points are individual observations. Letters indicate within-strain differences across temperatures (Tukey, p < 0.05); brackets with asterisks indicate between-strain differences (*** p < 0.001).

#### Cyanobacterial three-way competing growth rates and equilibrium conditions

As we observed in previous work [20], the growth rates of *Prochlorococcus* and *Parasynechococcus* were negatively frequency dependent (NFD) in 3-way co-cultures. Linear models examining *Prochlorococcus*’ relative fitness as a function of its initial frequency across all experiments revealed strong NFD for both μ and *m* under almost all tested conditions (Fig. 2, electronic supplemental material Fig. S6). While certain light, temperature, and evolutionary status treatments produced significant differences in the regression intercepts, interaction terms between experimental treatment and frequency were not significant for any of the experiments. Thus, the slopes of NFD were not statistically different due to treatment within any ecological gradient.

**Figure 2.**
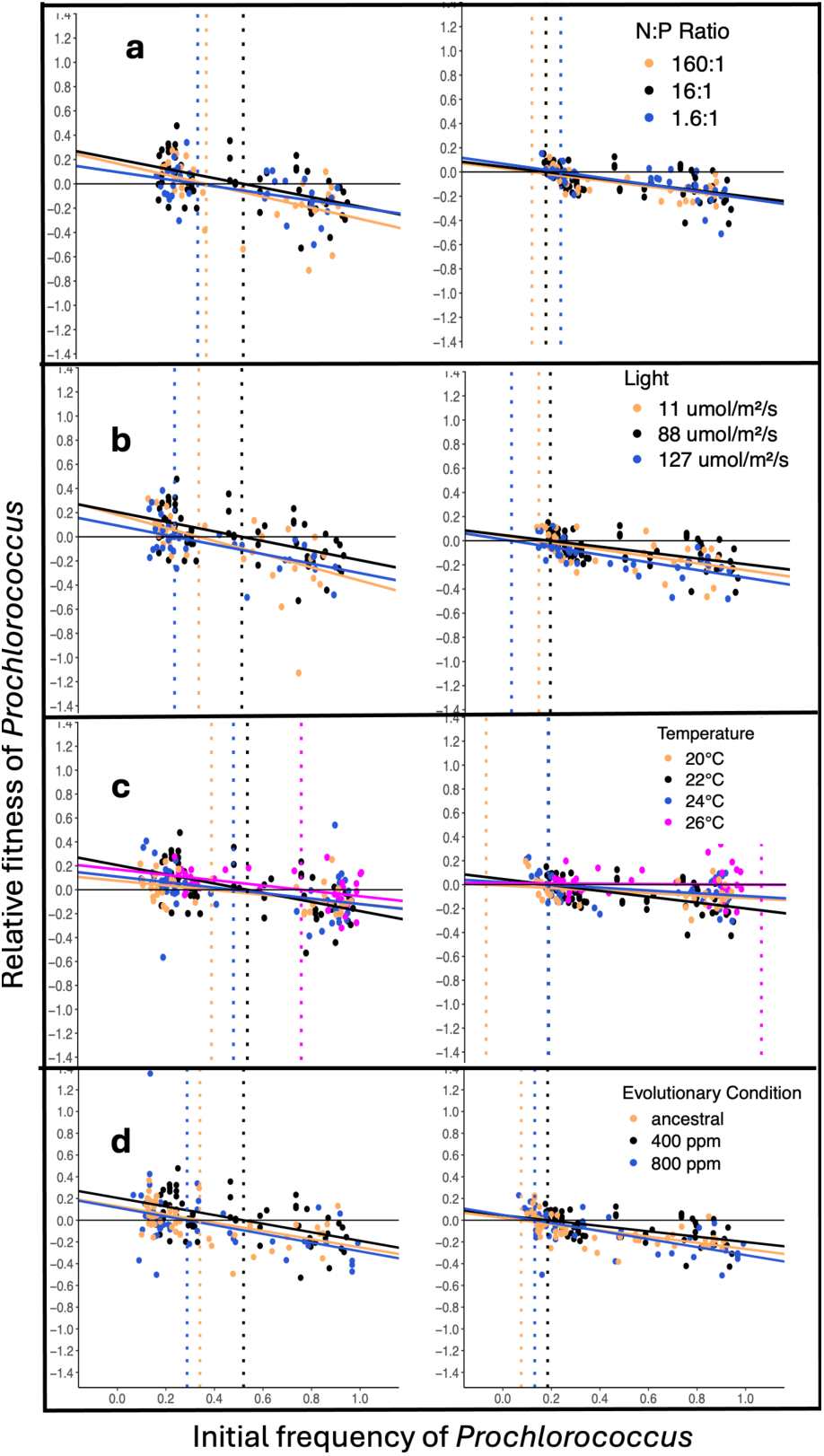
Relative fitness of *Prochlorococcus* in direct competition with *Parasynechococcus.* Fitness was calculated as the difference in exponential (left column) or Malthusian (right column) growth rates. Regression lines were fitted per treatment for **(a)** N:P ratio, **(b)** light intensity, **(c)** temperature, and **(d)** evolutionary condition. Vertical dashed lines mark the estimated equilibrium frequency (*E_f_*) of *Prochlorococcus*; slopes indicate negative frequency dependence.

The NFD equilibrium frequency (*E_f_*) occurs when *Prochlorococcus* and *Parasynechococcus* have equal predicted fitness (i.e., the vertical dashed lines in Fig. 2). As long as the predicted *E_f_* falls between 0 and 1, both organisms are predicted to coexist indefinitely. If *E_f_* falls below 0, this predicts eventual *Prochlorococcus* extinction, whereas if it falls above 1, this predicts eventual *Parasynechococcus* extinction. We used a bootstrap protocol to estimate the 95% confidence intervals of *E_f_* for each tested condition (figure 3a and electronic supplementary material, figure S7) and found that the center points of the distributions for all fitnesses calculated with μ fell between 0 and 1, with the 95% confidence interval only extending into the *Parasynechococcus* extinction zone for the highest temperature tested. With fitnesses calculated using *m*, *E_f_* confidence intervals were more variable. The midpoint *E_f_* fell in the *Prochlorococcus* extinction range at the lowest temperature, and the 95% confidence intervals extended into this range for numerous conditions. In contrast, the *E_f_* confidence interval only extended into the *Parasynechococcus* extinction range at the highest temperature. The differences between *E_f_* predictions based on the two growth rate methods likely reflect the well-documented post-transfer lag periods and die-offs to which *Prochlorococcus* cultures are subject [16,20], which are captured by *m* but not μ. We conclude that, under steady-state growth conditions, the two strains should stably coexist indefinitely under most conditions, but *Prochlorococcus* may be more susceptible to stochastic, stress-related fluctuations in its abundance, particularly under relatively extreme environmental conditions.

**Figure 3.**
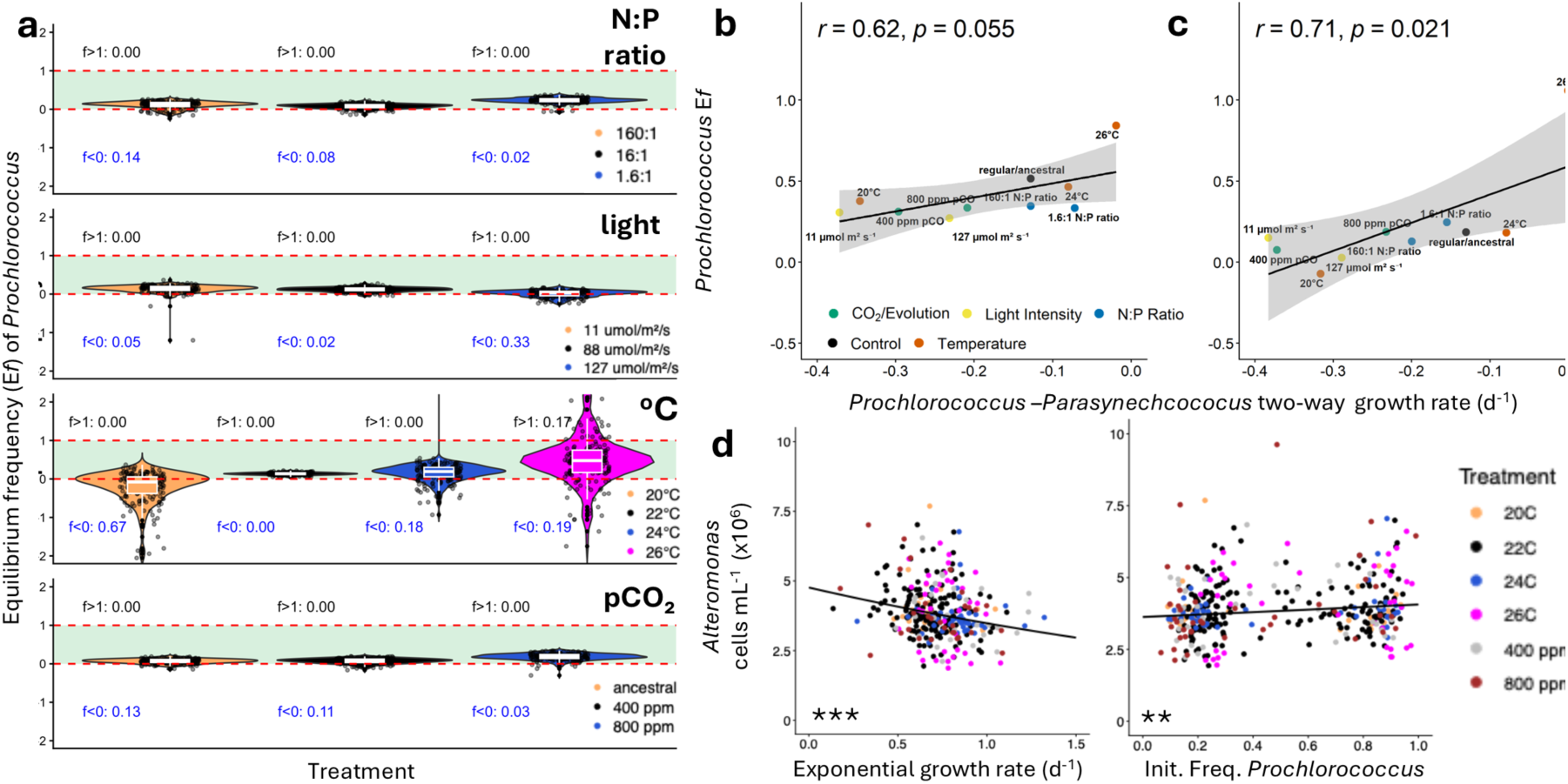
*Prochlorococcus* equilibrium frequency, growth-rate correlations, and *A. macleodii* abundance. (A) Bootstrap distributions (*n* = 200 resamples) of the equilibrium frequency (*E_f_*) for *Prochlorococcus* MIT9312 across ecological gradients and evolutionary treatments, estimated from Malthusian fitness. Red dashed lines indicate *E_f_* = 0 and *E_f_* = 1. The green-shaded region represents the coexistence interval (0 ≤ *E_f_* ≤ 1); values outside this interval indicate extinction of one competitor. Black annotations, *f*(*E_f_* > 1), and blue annotations, *f*(*E_f_* < 0), indicate the fractions of bootstrap estimates above and below the coexistence interval, respectively. The corresponding exponential-fitness analysis is shown in Fig. S6. (B–C) Spearman correlation between *Prochlorococcus* E*f* and the *Prochlorococcus*–

We also sought to test the hypothesis that the differences in *E_f_* could be explained simply by the difference between *Parasynechococcus* and *Prochlorococcus* two-way growth rates, or if other factors related to three-way co-culture may have been involved. We found that *Prochlorococcus E_f_* was positively correlated with higher *Prochlorococcus* growth rates relative to *Parasynechococcus* in unialgal cultures, although this correlation was significant only for *m* (figure 3b,c). However, growth rate alone cannot explain the observed coexistence dynamics: *Parasynechococcus* outgrew *Prochlorococcus* under most conditions in unialgal culture (Fig. 1 and electronic supplementary material figure S5), predicting *Parasynechococcus* dominance in pairwise competition; yet *Prochlorococcus*’ growth rate often exceeded that of *Parasynechococcus* in three-way cultures, suggesting that an interaction specific to the three-way assemblage, potentially facilitation by *Parasynechococcus*, alleviated the competitive disadvantage of *Prochlorococcus*.

#### Three-way co-cultures were P-limited

Our semi-continuous culture design was intended to simulate steady-state growth similar to that experienced by these organisms in the ocean. In a fully continuous culture (i.e., a chemostat), growth would simultaneously be exponential and nutrient-limited, as opposed to a batch culture where exponential growth precedes nutrient limitation. Transfers occurred before the cessation of exponential growth was observed for either *Prochlorococcus* or *Parasynechococcus* in three-way cultures; to confirm nutrient limitation, we supplemented spent media from three-way competing cultures with either nitrogen or phosphorus and assessed growth responses for fresh unialgal cultures of each organism (electronic supplementary material, figure S8). There was no statistical difference between cyanobacterial growth in unamended and N-supplemented media, but the P-amended treatment supported further growth throughout the experiment. Final *A. macleodii* concentrations under both coculture and heterotrophic bacteria-only conditions were also significantly higher under the P treatment. We therefore conclude that three-way communities were P-limited under the conditions of our experiments, consistent with the chemostat framework we used to model their dynamics (see below).

### (b) Photosynthetic measurements

The photosynthetic efficiency measured by single-turnover Fv/Fm of *Parasynechococcus* was higher than that of *Prochlorococcus* in 2-way cultures under all environmental conditions. Multiple-turnover Fv/Fm was likewise always higher for *Parasynechococcus* except for the highest N:P ratio (i.e., conditions of strong P limitation), where there was no significant difference. *Prochlorococcus* Fv/Fm was not significantly affected by N:P ratio, whereas *Parasynechococcus* increased Fv/Fm as N:P decreased (electronic supplementary material, figure S9). For both *Prochlorococcus* and *Parasynechococcus* Fv/Fm decreased as light intensity increased. The decline induced by high light exposure is attributed to chronic photoinhibition and damage to the D1 protein [65]. Given that this inactivation is not quickly reversible, formal dark adaptation was not conducted in *Prochlorococcus*. Fv/Fm for both organisms was generally highest under the 24°C treatment and lowest at 20°C. Finally, there was no significant difference between evolutionary conditions for Fv/Fm in either organism; however, evolved *Parasynechococcus* no longer had an advantage over evolved *Prochlorococcus*, in contrast to our observations of ancestral cultures. Photosynthetic efficiency was not assessed in 3-way cultures because of the different protocols required to measure it in the two cyanobacteria.

### (c) *A. macleodii* abundance

Across both two-way and three-way experiments, *A. macleodii* abundance was not significantly impacted by N:P ratio, but did vary with light and temperature treatments (electronic supplementary material, figures S10A-C). Abundances were lowest at high light and at low (20°C) temperature, with no significant differences based on phytoplankton partner(s) (*Prochlorococcus*, *Parasynechococcus*, or both). Abundance was significantly higher in cultures with ancestral phytoplankton compared to evolved strains, and was significantly higher in *Prochlorococcus* unialgal cultures that evolved at 400 ppm than those that evolved at 800 ppm, consistent with our previous observations of enhanced competition between *A. macleodii* and *Prochlorococcus* at 800 ppm [19] (electronic supplementary material, figure S10D). *A. macleodii* counts were also significantly lower in evolved *Parasynechococcus* cultures than in evolved *Prochlorococcus* cultures, and in 3-way cultures with strains that evolved at 400 ppm pCO_2_.

Because light, temperature, and evolutionary condition were also predictors of phytoplankton growth (Fig. 1, supplementary material Fig. S5), we wondered if their impact on *A. macleodii* abundance might have reflected second-order effects related to access to phytoplankton-derived C substrates. In two-way cultures, this appeared to be the case with *Parasynechococcus*, where *A. macleodii* abundance decreased as phytoplankton growth rate increased, but a similar effect was not observed when paired with *Prochlorococcus* (electronic supplementary material figure S11). In three-way cultures, however, an opposite trend was observed: *A. macleodii* abundance decreased significantly as *Prochlorococcus* exponential (but not Malthusian) growth rate and relative fitness increased, with no comparable effect from *Parasynechococcus* (electronic supplementary material figures S12A-C). These effects remained even after controlling for the independent effects of environmental parameters on *A. macleodii* abundance (Fig. 3D). Interestingly, when we included *Prochlorococcus* exponential growth metrics or frequency in the model, the effect of light condition on *A. macleodii* density disappeared, suggesting that this effect was indeed a second-order property related to the effect of light on *Prochlorococcus*. Temperature and evolutionary condition, on the other hand, had an effect on *A. macleodii* independent of its effect on the cyanobacteria.

We also observed frequency dependence, with *A. macleodii* density increasing significantly as *Prochlorococcus* initial frequency increased (and, therefore, decreasing with *Parasynechococcus* initial frequency), an effect which also persisted in models including temperature and evolutionary status. Because growth rate was also negatively frequency dependent we considered the possibility that the correlation between *Prochlorococcus* growth rate and *A. macleodii* density was merely a corollary of different *Prochlorococcus* abundance. Arguing against this possibility is the absence of a similar correlation between *A. macleodii* density and Malthusian growth rate, as well as the fact that models incorporating exponential growth rate produced much better fits to the data than models relying on *Prochlorococcus* abundance. We thus conclude that *A. macleodii* abundance was negatively impacted by robust *Prochlorococcus* growth in three-way cultures, and by robust *Parasynechococcus* growth in two-way cultures, suggesting that *A. macleodii’s* success depended on competition with, and ecological interactions between, the two cyanobacteria.

### (d) Gene expression analysis

Our analysis of the transcriptional responses of each partner between two-way and three-way co-culture suggested three major foci of acclimation: i) changing patterns of C assimilation and release, ii) a response to strong P limitation in three-way co-culture, and iii) changing stress regimes. We summarize our synthesis of these changes in Figure 4, where bars represent regulatory up- or down-regulation from two-way to three-way condition; the discussion below and the electronic supplementary material provide further detail for each proposed system of changes.

**Figure 4.**
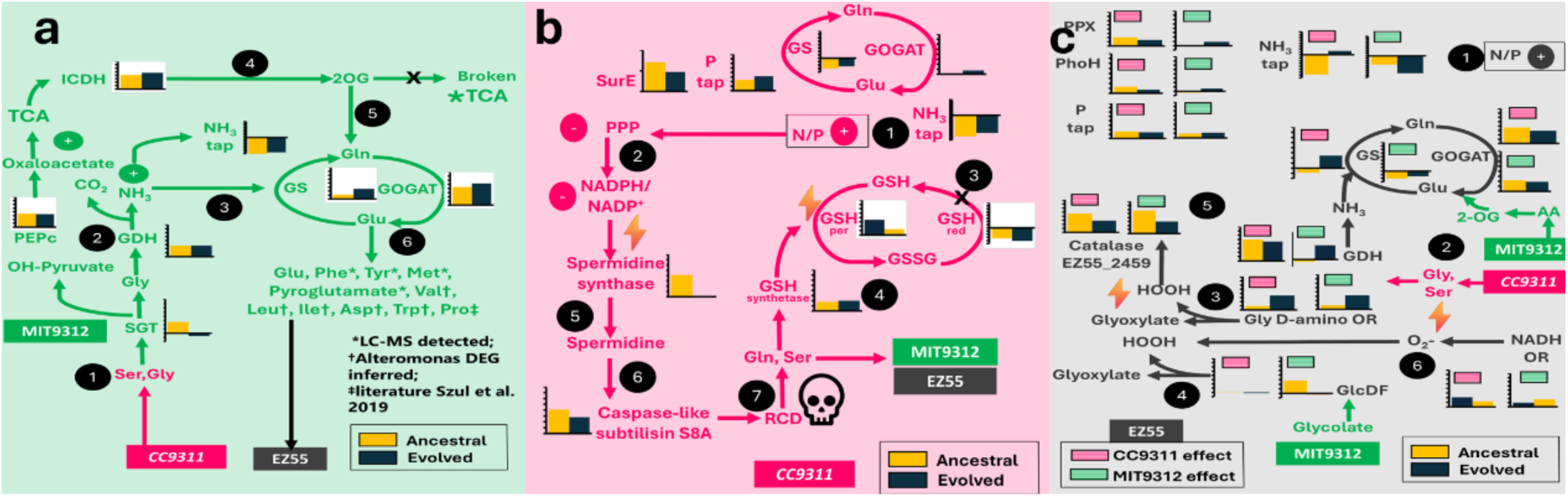
Transcriptional responses in three-way coexistence. **(a)** *Prochlorococcus* assimilated RCD-derived Ser and Gly via SGT **(1),** releasing NH₃ for GS-GOGAT **(2–3).** TCA upregulation increased 2-OG for Gln/Glu synthesis **(4–5)**, but incomplete TCA cycling (lacking 2-OGDC and SSADH) drove amino acid exudation as redox-balancing overflow **(6)**. **(b)** *Parasynechococcus* downregulated GS-GOGAT despite elevated N/P (SurE and P transporters up; NH₄⁺ transporters down) **(1)**. P limitation suppressed the PPP **(2)**, reducing NADPH, impairing GSH regeneration, and inducing oxidative stress; GSH reductase was down while GSH synthase and peroxidase were up **(3–4)**. Spermidine accumulation **(5)** activated caspase-like subtilisin S8A, triggering RCD **(6–7)** and releasing Gly/Ser for partner assimilation**. (c)** *A. macleodii* showed partner-specific responses. The *Parasynechococcus* effect elevated N/P (PPX, PhoH up; NH₄⁺ transporters down) **(1)** with GOGAT upregulation reflecting 2-OG assimilation or RCD amino acid degradation via GDH **(2)**. The *Prochlorococcus* effect upregulated GlcDF, producing photorespiratory HOOH **(3–4)** and inducing catalase **(5)**; additional ROS arose from NADPH oxidoreductase activity (6). Abbreviations: SGT: Ser/Gly transaminase; GDH: glycine dehydrogenase; GS-GOGAT: glutamine synthase–glutamate synthase; 2-OG: 2-oxoglutarate; SurE: sulfate-dependent phosphatase; GSH/GSSG: glutathione/glutathione disulfide; PPP: pentose phosphate pathway; PPX: Ppx/GppA phosphatase; GlcDF: HAD superfamily hydrolase; NADPH OR: Na⁺-transporting NADH:ubiquinone oxidoreductase.

#### Ancestral cyanobacterial response to three-way co-culture

*Prochlorococcus* and *Parasynechococcus* had 181 and 671 significant DEGs (|logFC| ≥ 1, FDR ≤ 0.05) between the three- and two-way conditions (electronic supplementary material, figure S13a,b; tables S2 and S3). For *Prochlorococcus*, photosynthesis, ribosome, oxidative phosphorylation, nucleotide excision repair (NER) and TCA cycle genes were significantly over-represented amongst DEGs (electronic supplementary material, figure S14a, *p* <0.05). Transcripts for NER and the TCA cycle were predominantly upregulated, as were transcripts involved in N acquisition and mixotrophy (e.g., glycine, serine and glyoxylate catabolism and interconversion genes and the key NH_3_ assimilation gene glutamate synthase). In contrast, transcripts involved with photosynthesis were downregulated. Response to stress was unclear; ROS-protecting thioredoxin peroxidases were downregulated, but NER genes and stress-related protein chaperones HSP70 and Cpn60/TCP-1 were upregulated.

For *Parasynechococcus*, glutathione metabolism, the pentose phosphate pathway (PPP), carotenoid biosynthesis, lysine biosynthesis and NER were significantly over-represented (electronic supplementary material, figure S14b, *p* <0.05). Except for PPP, DEGs were mostly upregulated in three-way cultures for the remaining pathways. Transcripts encoding multiple peroxidases potentially involved with the removal of ROS were overexpressed, as were transcripts involved with the synthesis of antioxidant carotenoids (i.e., phytoene synthase, lycopene beta cyclase, beta-carotene hydroxylase). Many genes involved with S, Fe, and P uptake were upregulated, as well as various phosphatases. In contrast, N acquisition genes (e.g., ammonium, nitrate, nitrite and urea transporters and the nitrogen regulatory protein P-II) were downregulated. Unlike *Prochlorococcus*, transcripts in glycine degradation and NH_3_ assimilation were significantly downregulated. Several putative drug pump transcripts were upregulated including a type II secretion pathway protein D precursor and a multi drug efflux family protein. Glutathione synthesis and recycling were regulated differently, with glutathione reductase (a critical marker of oxidative stress) significantly downregulated but glutathione synthetase and peroxidase upregulated.

Interestingly, *Parasynechococcus* in three-way co-cultures upregulated transcripts for the peptidase S8A (subtilisin) family protein (sync_2914), a serine protease with Asp-specific proteolytic activity [53,54] reported to induce RCD in *Karenia brevis* [66]. BLASTp analysis revealed the conserved subtilisin-like catalytic triad (Asp/His/Ser) at positions 156/262/441 in the predicted peptide, consistent with a catalytically active serine protease; whether this enzyme specifically targets Asp-directed substrates such as DEVD remains to be tested biochemically. Transcripts for two other RCD-related genes, a phospholipase D domain protein and a spermidine synthase gene, were also upregulated in three-way co-cultures.

### Ancestral A. macleodii response to three-way co-culture

Three-way competing *A. macleodii* had 1020 (electronic supplementary material, figure S13c; table S4) and 1497 (electronic supplementary material, figure S13d; table S5) DEGs depending on whether it was compared with two-way *Parasynechococcus* (i.e., measuring the effect of adding *Prochlorococcus*) or two-way *Prochlorococcus* (i.e., the effect of adding *Parasynechococcus*) co-cultures, respectively.

For *A. macleodii*, 36 and 52 pathways were found for the specific effects of introducing *Prochlorococcus* and *Parasynechococcus* in three-way co-cultures (electronic supplementary material, figure S14c,d). Given the substantially greater number of differentially expressed genes in *A. macleodii* relative to the cyanobacteria, a more stringent threshold (p < 0.01, vs. p < 0.05 for the cyanobacteria) was applied to constrain the analysis to the most robust transcriptional responses in the heterotrophic partner. It is worth noting that the media where our cocultures were grown did not contain exogenous carbon sources other than trace contaminants from the highly purified (>99.9%) salts in ASW. Thus, *A. macleodii* depended on exudates from the cyanobacteria to grow, and it is reasonable to infer that many DEGs reflected changes in the availability of organic compounds between three or two-way cocultures. Most DEGs were upregulated in three-way cocultures, with over-represented pathways related to C catabolism, growth (e.g., ribosome assembly, biosynthesis of amino acids and cofactors) and motility (e.g., bacterial chemotaxis, flagellar assembly).

Three-way *A. macleodii* also had partner-specific DEGs in comparison with either *Prochlorococcus* or *Parasynechococcus* two-way co-cultures. For example, several transporters involved with C acquisition were upregulated when *Prochlorococcus* was added to the system (electronic supplementary material, figure S15a). Furthermore, the branched-chain amino acid catabolism pathway was upregulated when *Prochlorococcus* was added, but decreased when *Parasynechococcus* was added (figure S19, a and b, respectively). In contrast, fatty acid degradation was upregulated in response to the addition of *Parasynechococcus* but downregulated when *Prochlorococcus* was added. Moreover, pyruvate metabolism was generally upregulated in *A. macleodii* three-way co-cultures, but interestingly, transcripts for the enzymes necessary to shuttle pyruvate into the TCA cycle, pyruvate kinase and both subunits of pyruvate dehydrogenase complex (PDC), were downregulated in response to the addition of *Parasynechococcus* but upregulated in response to *Prochlorococcus*. Consistent with the literature [23,35], this differential regulation suggests that *Prochlorococcus* provided more labile photosynthates than *Parasynechococcus*, driving enhanced pyruvate and other C catabolism in *A. macleodii* compared to co-culture with *Parasynechococcus*.

As with *Prochlorococcus,* and in contrast to the generally downregulated N acquisition pathways for *A. macleodii* in three-way co-culture, transcripts in the glycine cleavage system and in glycine-serine interconversions were significantly upregulated in response to the addition of *Parasynechococcus*. These results are in accordance with our previous work showing that glycine catabolism transcripts were upregulated in coculture with *Parasynechococcus* strains [35], suggesting that *Parasynechococcus* secreted glycine and serine that was available for catabolism by the other partners. Consistent with evidence that three-way co-cultures were P limited (electronic supplementary material, Fig. S8), genes involved in P metabolism were upregulated by *A. macleodii* under three-way conditions, specifically in response to the addition of *Parasynechococcus* (electronic supplementary material, figure S16a). We thus infer that the addition of *Parasynechococcus* shifted the competition regime toward P limitation, perhaps due to the abundant provision of N exudates by *Parasynechococcus* alleviating N limitation for both *Prochlorococcus* and *A. macleodii*.

Finally, stress-related DEGs depended specifically on which cyanobacterium was introduced in the system, with the addition of *Prochlorococcus* stimulating an apparently stronger antioxidant response than the addition of *Parasynechococcus* (electronic supplementary material, figure S16b). For example, four different catalase genes were upregulated upon addition of *Prochlorococcus*, whereas only one copy was upregulated due to *Parasynechococcus*. This observation is consistent with the well-characterized helper effect of *A. macleodii* on *Prochlorococcus,* and may be related to the metabolism of photorespiratory glycolate from *Prochlorococcus*. *Prochlorococcus* lacks the enzymes necessary to recycle the phosphoglycolate produced by photorespiration and therefore must secrete this toxic waste product into its environment [35]. Previous work demonstrated that growth on glycolate led to the generation of HOOH in *A. macleodii* [35]; the putative *A. macleodii* glycolate oxidase gene GlcDF identified in that study (EZ55_01786) was also highly upregulated in three-way co-cultures but only in response to *Prochlorococcus* addition (Figure 4c). Also consistent with *Prochlorococcus*-induced oxidative stress, transcripts for the RNA polymerase stationary-phase sigma factor (rpoS), which plays a key role in survival under conditions of DNA damage, were significantly downregulated only in response to adding *Parasynechococcus*.

#### Response of evolved strains to three-way co-culture

Evolved *Prochlorococcus* and *Parasynechococcus* showed 127 and 628 DEGs, respectively, between three-way and two-way conditions (electronic supplementary material, figure S17A-B; tables S6, S7), both largely mirroring ancestral DEG patterns. *Prochlorococcus* upregulated TCA cycle and mixotrophic amino acid degradation/assimilation pathways (glyoxylate/dicarboxylate metabolism, glycine catabolism, GS-GOGAT), while strongly downregulating photosynthesis (electronic supplementary material, figure S18a). NER and chaperones remained overrepresented. *Parasynechococcus* retained ancestral upregulation of stress/antioxidant genes (e.g., subtilisin S8A, GSH synthetase and peroxidase), phosphatases (exopolyphosphatase, SurE), and P/Fe uptake, with downregulation of nitrogen assimilation (GS-GOGAT) and N transporters (electronic supplementary figure S18b).

Evolved *A. macleodii* showed 604 and 765 DEGs when *Prochlorococcus* or *Parasynechococcus*, respectively, was added (electronic supplementary material, figure S17c,d; tables S8, S9). Pathway responses largely mirrored ancestral patterns (34 and 40 pathways, respectively, with 18 shared; electronic supplementary material figures S18C-D; S19), with most pathways remaining upregulated; however, in contrast to ancestral cultures fatty acid metabolism/degradation was upregulated in response to *Prochlorococcus* but downregulated in response to *Parasynechococcus*, while ribosome genes showed the opposite pattern.

Fewer C acquisition transcripts were upregulated in response to *Prochlorococcus* compared to ancestral cultures (electronic supplementary material, figure S20a vs. S15a), suggesting reduced C release. N-acquisition/assimilation transcripts were strongly downregulated in response to *Prochlorococcus* but upregulated in response to *Parasynechococcus* (electronic supplementary material, figures S20b vs. S15b): GS and the ammonium transporter were upregulated only in response to *Parasynechococcus*, possibly indicating greater inorganic N competition between *Alteromonas* and *Parasynechococcus* in evolved cultures, while GOGAT and glycine/D-amino acid oxidase-like deaminating protein were upregulated in response to both evolved cyanobacteria, suggesting increased organic N availability. P-acquisition transporter genes were upregulated in response to both cyanobacteria, contrasting with ancestral *A. macleodii*, which upregulated them mainly in response to *Parasynechococcus* (electronic supplementary material, figures S21a vs. S16a). PhoH-like P starvation protein was significantly upregulated only in response to *Parasynechococcus*, indicating persistent P competition.

Stress-related gene expression also diverged: catalase EZ55_00433 (electronic supplementary material, figures S21b vs. S16b) and GlcDF (Fig. 4c) were downregulated in response to *Prochlorococcus* (vs. upregulated in ancestral), possibly reflecting reduced photorespiratory byproducts [35], while catalase peroxidase and other ROS-removal genes were upregulated in response to *Parasynechococcus* (vs. downregulated in ancestral), consistent with increased *rpoS* expression and greater N and P co-limitation.

We conclude that these strains likely evolved greater metabolic efficiency compared to their ancestors, with fewer waste products (e.g. glycolate, organic acids) and amino acids excreted into the medium. Nevertheless, the same balancing forces that existed in the ancestral co-cultures – *A. macleodii* helping *Prochlorococcus*, P-limitation, organic N supplementation by *Parasynechococcus* – persisted in evolved co-cultures, explaining why negative frequency-dependent stabilization persisted, maintaining coexistence through evolutionary change (Fig. 2d).

### (e) Regulated Cell Death indicators

DEG analysis suggested the possibility that *Parasynechococcus* may have differentially regulated RCD processes in three-way co-cultures (figure 4b). To test this, ROS and DEVDase activity were measured over one transfer cycle in two- and three-way co-cultures. Unexpectedly, *Parasynechococcus* consistently exhibited higher intracellular ROS levels than *Prochlorococcus* across all conditions (*p* < 0.05; Fig. 5A-B). No significant differences in ROS levels were observed between two- and three-way co-cultures for *Parasynechococcus* (p > 0.05), but *Prochlorococcus* displayed significantly higher ROS in three-way co-cultures (p = 0.035). Higher *Prochlorococcus* abundance was associated with lower ROS in 3-way cultures for both organisms (figure 5C-D, p < 0.05). These patterns align with *A. macleodii* exhibiting greater hydrogen peroxide removal in co-culture with *Prochlorococcus* than with *Parasynechococcus* [15,16,35].

**Figure 5.**
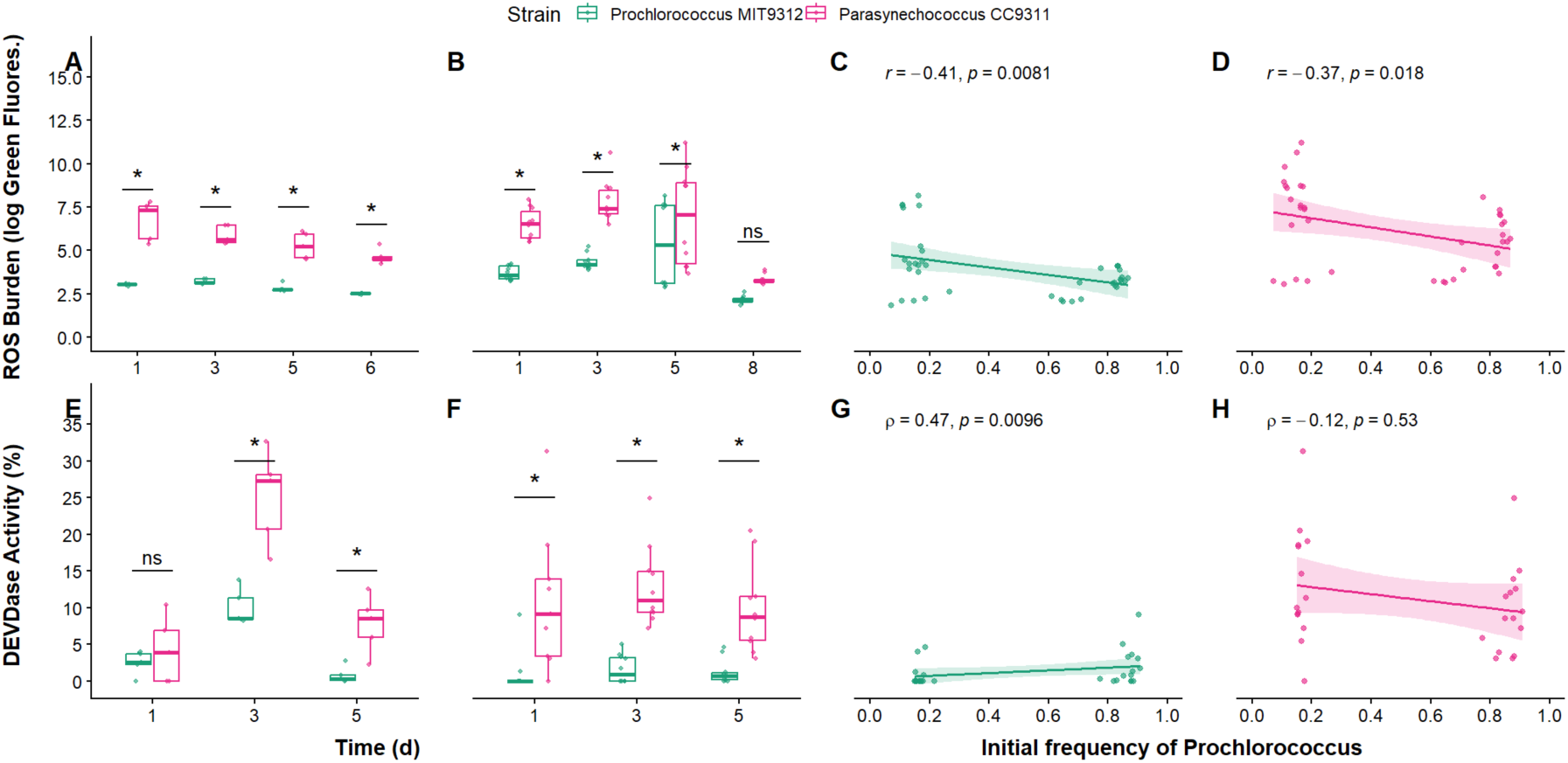
Regulated cell death indicators in co-cultures across one transfer cycle. (**A–D)** ROS burden (mean log green fluorescence) and (E–H) DEVDase activity (% caspase-positive cells) for *Prochlorococcus* MIT9312 (green) and *Parasynechococcus* CC9311 (pink). **(A, B, E, F)** Time-series boxplots with raw data points for (A, E) two-way (+ *Alteromonas*) and (B, F) three-way co-cultures (*Pro* + *Syn* + *Alt*). Asterisks indicate significant strain differences (*p* < 0.05, Tukey HSD); ’ns’ indicates *p* > 0.05. **(C, D)** ROS burden vs. initial *Prochlorococcus* frequency fitted with Pearson correlation coefficients (*r*). **(G, H)** DEVDase activity vs. initial *Prochlorococcus* frequency fitted with Spearman rank correlation coefficients (*ρ*). Shaded bands represent 95% confidence intervals.

DEVDase activity, potentially indicative of RCD, was also significantly higher in *Parasynechococcus* than *Prochlorococcus* across all conditions, except on the first day of two-way cultures (Fig. 5E-F). In three-way co-cultures, *Parasynechococcus* DEVDase activity remained stable, unaffected by relative abundance (Fig. 5H). Conversely, *Prochlorococcus* DEVDase activity increased with its relative abundance (Fig. 5G, Spearman’s rho = 0.47, p = 0.0096).

### (f) Analysis of two- and three-way coexistence within a mathematical model of the system

We developed a chemostat differential equation model of our system to better understand the dynamics that might allow long-term coexistence of all three organisms despite limitation by a single nutrient. The system, described in detail in electronic supplemental material Appendix 1, explicitly models all three organisms as well as P (limiting for all organisms) and C (only produced by *Prochlorococcus* and *Parasynechococcus* at rates *x_π_* and *x_s_*, respectively, and only required by *A. macleodii*); we explicitly represented exudation because it accounts for a measurable fraction of phytoplankton daily primary productivity in empirical studies [67–70] and was suggested to substantially affect model-data agreement [71]. *Prochlorococcus* dies at a particular rate in the model defined by the parameter *d*, but the lethal factor (e.g., HOOH) is not explicitly modeled; rather, we used an inverse Monod function to reduce *d* toward 0 as *A. macleodii* cell density increases, reaching 0.5*d* when *r A. macleodii* cells are present. We also scaled C exudation by *Prochlorococcus* to its growth rate, such that faster-growing *Prochlorococcus* would sustain a smaller population of *A. macleodii* as observed in our laboratory experiments (figure 3d). Finally, we constrained the acceptable parameters such that *Prochlorococcus* must be a superior competitor for P compared to the other two, and *A. macleodii* has a much higher maximum growth rate when P and C are plentiful.

Numerical simulations with realistic parameter values recapitulated coexistence of *A. macleodii* and phytoplankton in two-way cultures, including parameter sets where *Prochlorococcus* was unable to persist in the absence of *A. macleodii* (electronic supplemental material Figure A3-4). Stable coexistence between the two cyanobacteria was only possible when *A. macleodii* was also present, and only when *d* > 0 (i.e., *Prochlorococcus* has the BQ trait of benefiting from *A. macleodii’s* help) (electronic supplemental material Figures A2,A7). Interestingly, analytical solutions for the extinction criteria of each cyanobacterium in three-way cultures indicated that coexistence was controlled by the rate of C exudation by the other cyanobacterium. If *Prochlorococcus* produced enough C to sustain a sufficiently large *A. macleodii* population to maximize its growth rate, *Parasynechococcus* was driven to extinction. On the other hand, across a wide variety of parameter values, if *Parasynechococcus* had a lower maximal C exudation rate than *Prochlorococcus*, the latter was driven extinct. These conditions produced a broad space wherein the two competitors could coexist, and the higher the value of *d*, the broader this space became (figure 6a, electronic supplemental material figure A9).

**Figure 6.**
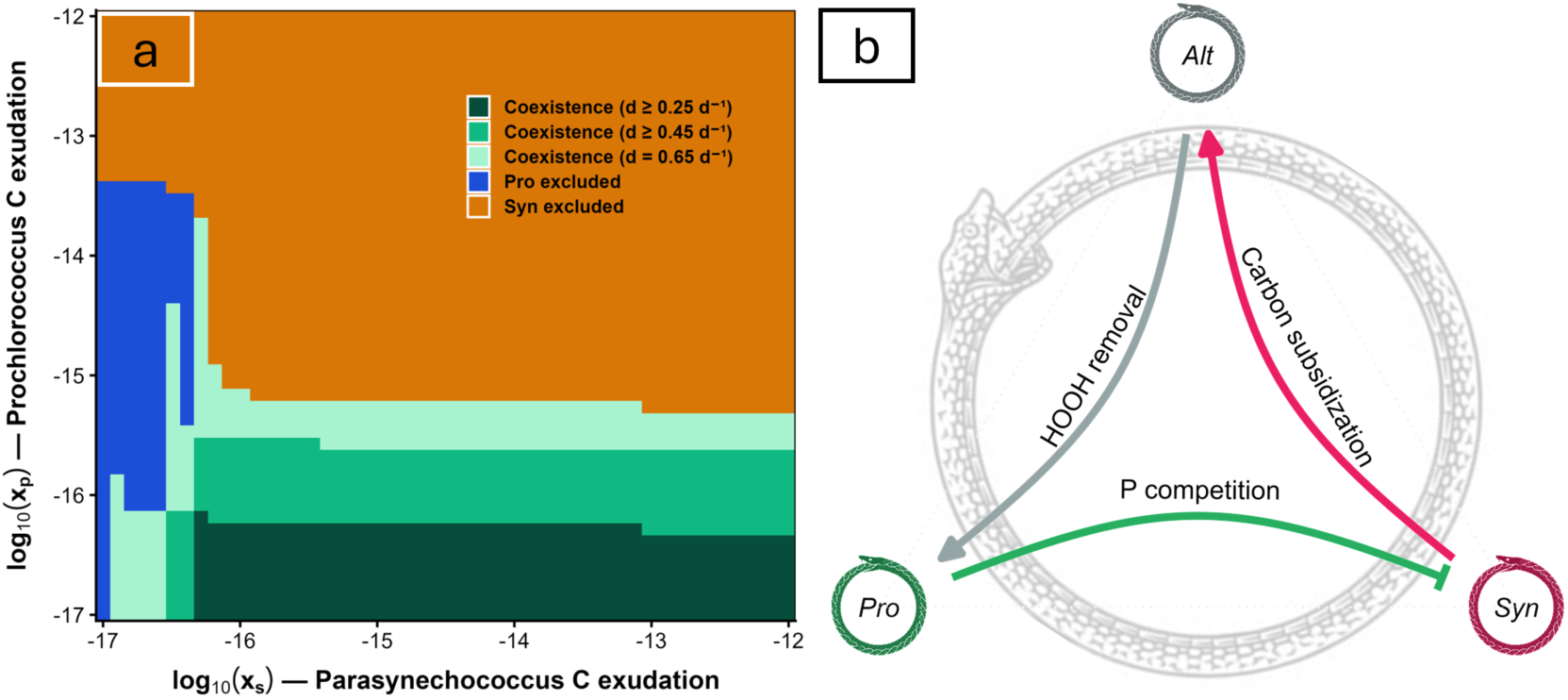
Coexistence of *Prochlorococcus*, *Parasynechococcus* and *A. macleodii*. **(a)** Coexistence space as a function of *Prochlorococcus* (*x_π_*) and *Parasynechococcus* (*x_s_*) maximum carbon exudation rates. Green shading indicates three-way coexistence; shade intensity reflects robustness across the *Prochlorococcus* death rate d (light: d ≥ 0.25 d⁻¹, robust; medium: d ≥ 0.45 d⁻¹, moderate; dark: d = 0.65 d⁻¹ only, fragile). Blue: *Prochlorococcus* exclusion; red: *Parasynechococcus* exclusion. Default values (xπ = xs = 10⁻¹⁶ mol cell⁻¹ d⁻¹) fall within the coexistence region. **(b)** Ouroboros network stabilizing three-way coexistence: *Parasynechococcus* subsidizes *A. macleodii* through carbon excretion (pink arrow); *A. macleodii* facilitates *Prochlorococcus* via HOOH detoxification (gray arrow); *Prochlorococcus* competitively suppresses *Parasynechococcus* via phosphorus limitation (flat-headed green arrow). The ouroboros symbol at each node reflects self-regulation: individual fitness-maximizing behaviour collectively produces community stability.

## Discussion

The “paradox of the plankton” contemplates the mystery of how taxonomically diverse yet nutritionally similar phytoplankton coexist in resource-limited, homogeneous environments [22]. Previously, we examined pairwise interactions among *Prochlorococcus*, *Parasynechococcus*, and *A. macleodii*, including axenic controls [35], and demonstrated that all three organisms could coexist stably due to NFD caused by an unknown interaction [20]. Here, we investigated the source of the NFD using a mixture of co-culture experiments, metatranscriptome analysis, and mathematical modeling. We found that diversity was maintained by network effects driven by resource competition and ecological facilitation, and was ultimately dependent on the BQ dependency of *Prochlorococcus* on HOOH detoxification by *A. macleodii*.

### (a) The Ouroboros Network: a self-regulating web of negative feedback loops

We found that NFD in *Prochlorococcus* and *Parasynechococcus* growth rates was stable across ecological gradients and during adaptation to a changed environment (figure 2). The *E_f_* of *Prochlorococcus* in three-way cocultures generally tracked relative unialgal growth rates of both cyanobacteria across gradients and evolutionary change, with temperature having the only significant effect on *E_f_* (figure 3a). *E_f_* ranged into the *Parasynechococcus* extinction zone at 26°C and into the *Prochlorococcus* extinction zone at 20°C, consistent with the known thermal niches of the two strains [4,7,72,73]. However, since *Parasynechococcus* consistently grew faster than *Prochlorococcus* in unialgal cultures (figure 1), growth rates alone could not explain the observed dynamics; as we previously noted, *Prochlorococcus* generally grew faster in three-way than in two-way cultures, suggesting some form of facilitation by *Parasynechococcus* [20]. This facilitation most likely was indirect, with *A. macleodii* benefitting from *Parasynechococcus* and subsequently transmitting a greater helper effect to *Prochlorococcus*, increasing its growth rate. Supporting this hypothesis, we observed that *A. macleodii* abundance declined significantly as *Prochlorococcus* growth rate increased in three-way cultures (figure 3d), but there was not a similar effect with *Parasynechococcus*.

We initially thought that faster-growing *Prochlorococcus* may have been better able to deny limiting N or P to *A. macleodii*; however, it was not clear why the same effect would not be observed with increasing *Parasynechococcus* growth rate. We therefore tentatively concluded that *Prochlorococcus* must have produced less (or less labile) C when it was growing faster. While we do not have direct evidence of this change, it is a reasonable speculation, as C exudation reflects inefficient overflow metabolism [67,71,74,75]; faster growth rates may reflect more C being channeled into complex biomass and less into exudation of simple carbohydrates or organic acids. The lack of a similar response in *Parasynechococcus* may reflect differences in the two species’ ecological specialization, with oligotrophic *Prochlorococcus* having a much more streamlined and efficient metabolism than its competitor. Lower *Prochlorococcus* growth rates may also reflect increased oxidative stress and cell death which may result in greater C release through lysis. Importantly, when we modeled the system with decreasing C output by faster-growing *Prochlorococcus*, this along with *Prochlorococcus’* BQ dependency was sufficient to recapitulate three-way coexistence across a broad range of realistic parameters (Fig. 6A).

We thus have a system of facilitation and competition interactions amongst the three microorganisms that appears to stabilize coexistence through indirect negative feedbacks. *Prochlorococcus* is protected by *A. macleodii*, but exudes less C as it becomes healthier, making its survival dependent on *Parasynechococcus*’ supplementary C output; it displaces *Parasynechococcus* through P competition, but therefore starves *A. macleodii* and restores the oxidative mortality it would otherwise escape. *Parasynechococcus* prevents its own competitive exclusion by over-producing C, but this builds *A. macleodii* to a density that only enhances its P starvation. *A. macleodii* rescues *Prochlorococcus*, but this action decreases the C produced by *Prochlorococcus* and indirectly reduces *Parasynechococcus* C production through P competition with *Prochlorococcus*. Each action taken by any of the players causes it an immediate benefit but, when it travels around the circle, subsequently has the opposite effect.

We envision our consortium as an Ouroboros network, after the ancient symbol of a serpent consuming its own tail (figure 6b). In its oldest surviving depiction in the tomb of the Egyptian pharaoh Tutankhamun, the Ouroboros is coupled with the story of the sun god Ra merging with the underworld deity Osiris, representing the eternal cycle of solar creation and chthonic decomposition that was central to Egyptian spirituality [76]. Here, we apply it to the unity of solar-powered autotrophs and heterotrophic decomposers, where each player both feeds and devours itself through its interactions with the other players.

### (b) Phosphate competition, stress response, and regulated cell death

Consistent with our experimental evidence (electronic supplementary figure S8), three-way cultures showed transcriptional evidence of P limitation, as shown by upregulation of P transporters and phosphatases in *Parasynechococcus* and *A. macleodii* (figure 4b,c; numbered steps indicate metabolic sequence). This contrasts with our earlier transcriptomic study of two-way cyanobacteria/*A. macleodii* co-cultures, which showed more signs of N limitation [35]. While *Prochlorococcus* is likely to be a superior competitor for any limiting nutrient, it is especially favored under P limitation due to its lower P quotas and more efficient P uptake compared to other phytoplankton [77]. *Prochlorococcus* and *A. macleodii* each upregulated genes related to amino acid catabolism (specifically, glycine and serine) in three-way culture, possibly indicating release of these compounds by *Parasynechococcus*, a process which could have provided sufficient N to *Prochlorococcus* via mixotrophy (see below) to switch the system from N to P limitation.

Both *Parasynechococcus* and *A. macleodii* also showed signs of cellular stress responses related to P starvation. *A. macleodii* upregulated PPX and PhoH, indicating a stringent response [78,79]. *Parasynechococcus* downregulated the PPP, likely to conserve P by limiting ribose-5-phosphate and nucleotide synthesis [80] as seen in other marine phytoplankton under P limitation [81]. The PPP is a primary source of NADPH in the dark or during metabolic stress, and thus its downregulation may also have restricted NADPH-dependent stress response enzymes such as glutathione reductase and overall antioxidant capacity. This could explain the compensatory shift in *Parasynechococcus* toward de novo glutathione synthesis, alongside reduced transcription of glutathione reductase to maintain oxidative stress protection under resource limitation (figure 4b).

We also observed upregulation of spermidine synthase and subtilisin S8A proteins in *Parasynechococcus* in three-way co-culture (figure 4b), consistent with activation of RCD. Spermidine can trigger RCD via autophagy induction, ROS production, and cytochrome *c* release [82–84] while subtilisin S8A is a serine protease with Asp-specific proteolytic activity proposed to act as an alternative RCD executioner in organisms lacking canonical caspases [66,85], including *Parasynechococcus* CC9311 and *Prochlorococcus* MIT9312, which lack detectable metacaspase orthologs [86,87]. Consistently, DEVDase activity was higher in *Parasynechococcus* than in *Prochlorococcus* (Fig. 5), but was also detectable in *Prochlorococcus*, where it was positively frequency-dependent (Fig. 5), consistent with previous observations of autotoxicity in denser *Prochlorococcus* cultures [19]. RCD has been linked to nutrient limitation [88–91] and general stress in other phytoplankton, where it is proposed to enhance fitness of surviving cells [92–94]. If RCD occurred here, it could have released DOM (e.g., serine and glycine), contributing to N sufficiency and the transition to P limitation in three-way cultures. It may also have stabilized three-way coexistence, particularly in *Prochlorococcus*, where positive frequency-dependence of RCD would exert a density-limiting effect; this remains speculative, however, and future work is needed to determine what evolutionary benefit such self-restraint would confer on *Prochlorococcus*.

### (c) The helper effect is necessary for three-way coexistence

The evidence for strong P limitation suggested an important question: why was *Parasynechococcus* able to persist at all in the presence of the superior competitor *Prochlorococcus*? A key clue lies in the asymmetric dependence of the two cyanobacteria on *A. macleodii*: *Prochlorococcus* relies on *A. macleodii* for HOOH removal, whereas *Parasynechococcus* does not [65,95]. If *Parasynechococcus* declines, total C production may fall below the threshold required to sustain a sufficiently large *A. macleodii* population, increasing *Prochlorococcus* mortality. Conversely, higher *Parasynechococcus* frequency supports *A. macleodii*, restores the helper effect, and increases *Prochlorococcus* carrying capacity, but reduces *Parasynechococcus* fitness under P limitation. Thus, all three species are mutually dependent, and each species’ success can limit its own persistence.

We intuitively suspected that the BQ helper effect was a necessary prerequisite for coexistence between the two cyanobacteria, and this position was supported by our mathematical model. When the *Prochlorococcus* death rate parameter *d* was set to 0 (i.e., eliminating the BQ dependency) or when *Alteromonas* was absent, coexistence became effectively impossible, with the superior P competitor eventually driving the other cyanobacterium to extinction (electronic supplemental material figures A2, A8). However, this apparent weakness on the part of *Prochlorococcus* was not in itself enough to guarantee coexistence. Instead, *Parasynechococcus* could only persist within the parameter space where *Prochlorococcus* did not excrete sufficient C to sustain a large enough *A. macleodii* population on its own to compensate for its death rate (figure 6a, electronic supplemental material figure A10). In this way, *Parasynechococcus’* C exudation also acts as a leaky BQ function, increasing the complexity of the system of BQ exchanges and stabilizing a more diverse community marketplace as predicted by the original BQ Hypothesis [12,13].

The transcriptional data also shed light on the molecular basis of the *A. macleodii* helper effect. *A. macleodii* upregulated GlcDF, a putative glycolate-metabolizing enzyme, in response to *Prochlorococcus*, consistent with our previous transcriptomic observations in two-way cultures [35]. *Prochlorococcus* lacks the enzymes necessary to process 2-phosphoglycolate and glycolate, the primary products of photorespiration, necessitating exudation of these toxic waste products and creating a potential C flux for heterotrophic growth. Glycolate metabolism was previously observed to increase HOOH flux in *A. macleodii*, perhaps increasing the need for catalase expression in culture with *Prochlorococcus.* While the specific mechanisms of glycolate catabolism in *A. macleodii* remain to be confirmed, this exchange dynamic would help explain the stability of the helper interaction and the evolutionary loss of catalase from all *Prochlorococcus* genomes.

### (d) Ecological and evolutionary significance: a new framework for the paradox of the plankton

The Ouroboros network shares with rock-paper-scissors (RPS) and other non-transitive systems the capacity to maintain multiple strategies through circular interference [24,25,31], yet warrants a distinct label. RPS players directly suppress one another; here, benefits propagate indirectly through a heterogeneous circuit combining competition, BQ dependency, and asymmetric carbon exudation, with stability arising from indirect self-limitation rather than a shared antagonist, as in “enemy of my enemy” facilitation [34]. The framework offers a complementary resolution to the paradox of the plankton [22]: two phytoplankton may coexist on a single limiting nutrient when asymmetric reliance on a leaky helper closes a self-limiting loop around the superior competitor. The configuration is evolutionarily stable, occupying an interior Pareto front in exudation space [96]. Given that *Prochlorococcus* and *Parasynechococcus* drive roughly one-quarter of marine primary production [1], such feedbacks may sustain microbial diversity across the oligotrophic ocean. Analogues are easily imagined in other ecologically critical marine microbial systems such as *Trichodesmium*–epibiont consortia [97] and communities organized around leaky functions like B₁₂ provision or siderophore exchange [12].

The *Prochlorococcus*:*Parasynechococcus*:*A. macleodii* consortium was the first test of these ideas, and its persistence across ecological and evolutionary gradients suggests Ouroboros dynamics should emerge in any three-way system with similar asymmetries. The framework could be tested by perturbing this asymmetry in controlled assemblies: adding a fourth, non-BQ phytoplankton that feeds *A. macleodii* without needing its HOOH-scavenging service should, in a closed system, relax the dependency that protects *Parasynechococcus* and let direct phosphate competition with *Prochlorococcus* dominate — a boundary condition real ocean communities may escape through overlapping, nested Ouroboros loops involving multiple helpers and currencies, which together sustain the microbial diversity that motivates the paradox of the plankton.

## Acknowledgements

The authors declare no conflict of interest. We thank the Cheaha supercomputer by UAB ITRC for providing the HPC support necessary for bioinformatics analyses of the NGS data; Dr. John Hartman from the Genetics Research Division at UAB for kindly providing the mutant yeast strains used in the cell death experiments; and Mike Crowley and the Heflin Center Genomics Core for sequencing assistance.

## Data accessibility

Our sequences files are accessible from the National Center for Biotechnology Information (BioProject PRJNA377729, Sequence Read Archive accession numbers SRX2619948-SRX2619957, SRX3033334-SRX3033345 and SRX14411251-SRX14411274; BioProject PRJNA1566735, BioSample accession numbers SAMN65732222-SAMN65732234). All data generated or analyzed from our sequence files as well as the raw data from our culture-based experiments are archived at bco-dmo.org as datasets XXXXXXXXXXX. Code and data supporting the results are available on GitHub (https://github.com/mmalisanobar/ouroboros-network).

