## Supplemental Figures and Tables for "An Ouroboros network: a Black Queen mechanism facilitating the paradox of the plankton"

### An Ouroboros network: the role of feedback loops in explaining the paradox of plankton

MMBF: ORCID number 0000-0001-8392-5006

JAB: ORCID number 0000-0002-5533-7570

MT: 0000-0002-3036-2833

JJM: ORCID number 0000-0001-9079-0082

[1] Department of Biology, University of Alabama at Birmingham, Birmingham, AL, USA.

*Corresponding author

Email address: evolve@uab.edu


**This document includes:**

Supplemental Figs S1 to S21

Supplemental Tables S1 to S9

Appendix 1

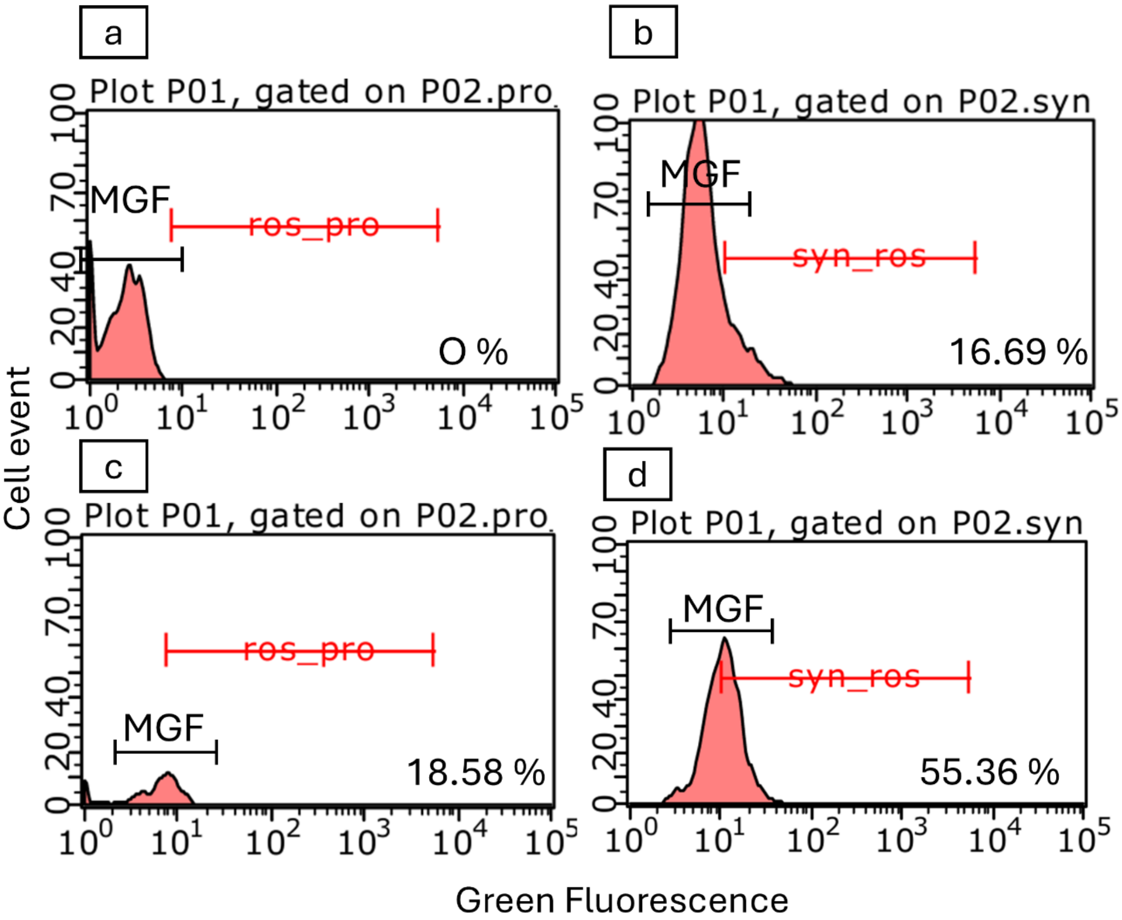


**Figure S1. A positive control for reactive oxygen species (ROS) determination was established in *Prochlorococcus* strain MIT9312 and *Parasynechococcus* strain CC9311**. Cyanobacterial populations were gated using red chlorophyll fluorescence (660 nm) versus side scatter height channels (not shown) and visualized in histogram plots of of mean green fluorescence (MGF). Populations exhibiting elevated green fluorescence (ros_pro and syn_ros), indicative of ROS-mediated oxidation of DCFH to DCF, were identified. Gates were calibrated using exponentially growing cells of MIT9312 **(a)** and CC9311 **(b).** Treatment with 1 mM hydrogen peroxide (HOOH) for 1 h induced a rightward shift in MGF histograms for both MIT9312 **(c)** and CC9311 **(d)**, reflecting an increased percentage of ROS-positive cells (18.58% and 55.36%, respectively) relative to untreated controls (0% and 16.69%, respectively).

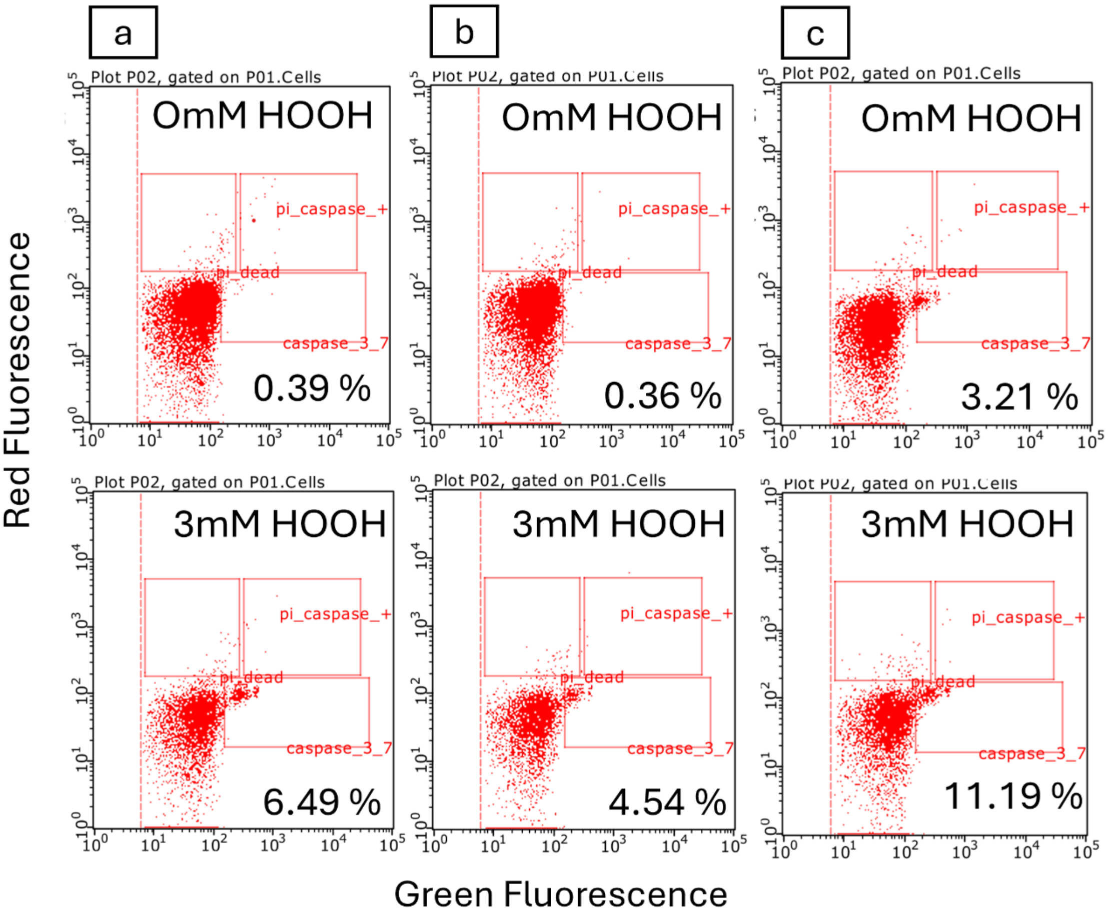



**Figure S2. DEVDase analysis protocol development.** A positive control for DEVDase activity, indicative of regulated cell death (RCD), was established in *Saccharomyces cerevisiae* using the (a) Wild-type (WT) and knockout strains (b) RCD-resistant metacaspase-deficient (YCA1), and (c) RCD-sensitive (FIS1). Exponentially growing (upper panels) and hydrogen peroxide treated (3 mM, 200 min; lower panels) yeast cells were stained with Caspase-3/7 Green reagent and propidium iodide (PI) to assess caspase and incidental cell death, respectively. The Caspase-3/7 Green reagent irreversibly binds activated caspases, emitting fluorescence detected in the green channel (530 nm, x-axis). PI, indicating compromised membranes, binds DNA and emits fluorescence in the red channel (660 nm, y-axis). Quadrant gates distinguish cell populations by caspase activation and membrane integrity: pi_dead (upper left) denotes PI-positive, caspase-negative cells; pi_caspase_+ (upper right) denotes cells positive for both PI and caspase activity; the unlabeled lower-left quadrant denotes healthy cells, negative for both markers; and caspase_3_7 (lower right) denotes caspase-positive, PI-negative cells. The percentage indicated in each panel corresponds to the caspase_3_7-positive population, used to quantify DEVDase activity as a proxy for RCD. As expected, FIS1 exhibited significantly higher RCD than WT and YCA1, while YCA1 displayed the lowest RCD levels.

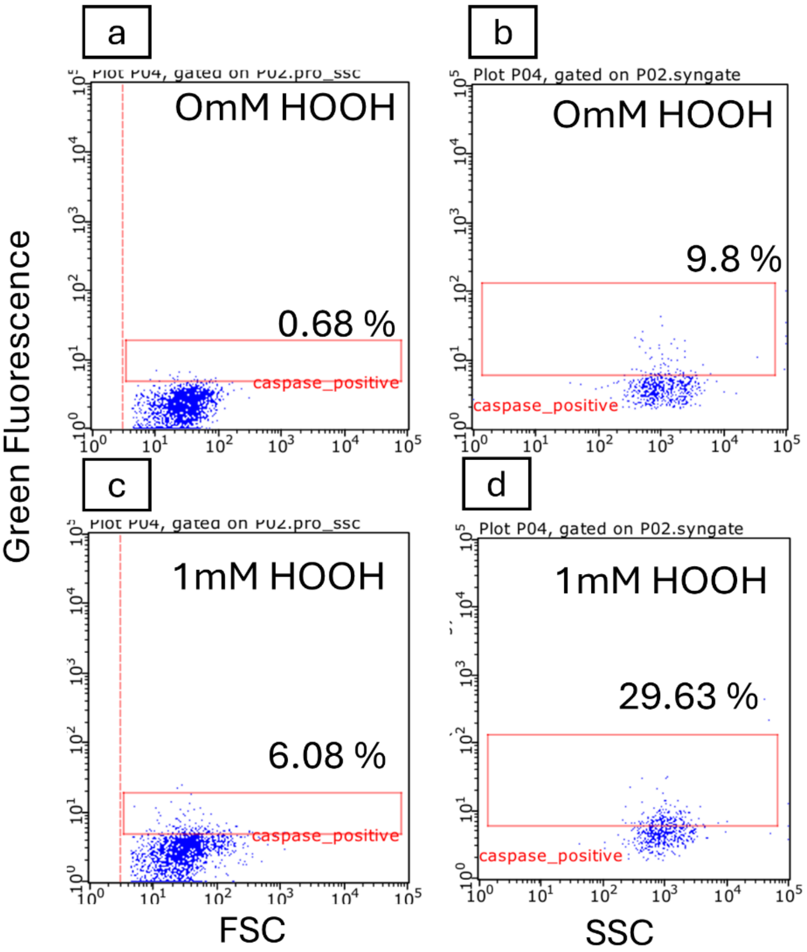


**Figure S3. Positive control for DEVDase activity determination in cyanobacteria.** A positive control for DEVDase activity was established in *Prochlorococcus* MIT9312 and *Parasynechococcus* CC9311 using a modified protocol adapted from *Saccharomyces cerevisiae*. Exponentially growing cells of **(a)** MIT9312 and **(b)** CC9311 as well as HOOH-treated (1 mM, 200 min) **(c)** MIT9312 and **(d)** CC9311 samples were stained with Caspase-3/7 Green reagent to assess RCD. Propidium iodide (PI) was not used due to chlorophyll's red fluorescence interference. Caspase-3/7 Green reagent fluorescence was detected in the green channel (530 nm, y-axis), with forward scatter (FSC) or side scatter (SSC) plotted on the x-axis. DEVDase gates were determined using exponentially growing cyanobacteria. The percentage indicated in each panel corresponds to the proportion of cells within the caspase_positive gate, reflecting the fraction of the population exhibiting DEVDase activity. Notice that HOOH-treated cells exhibited elevated DEVDase activity compared to untreated controls, with the percentage of caspase-positive cells increasing from 0.68% to 6.08% in MIT9312 and from 9.8% to 29.63% in CC9311.

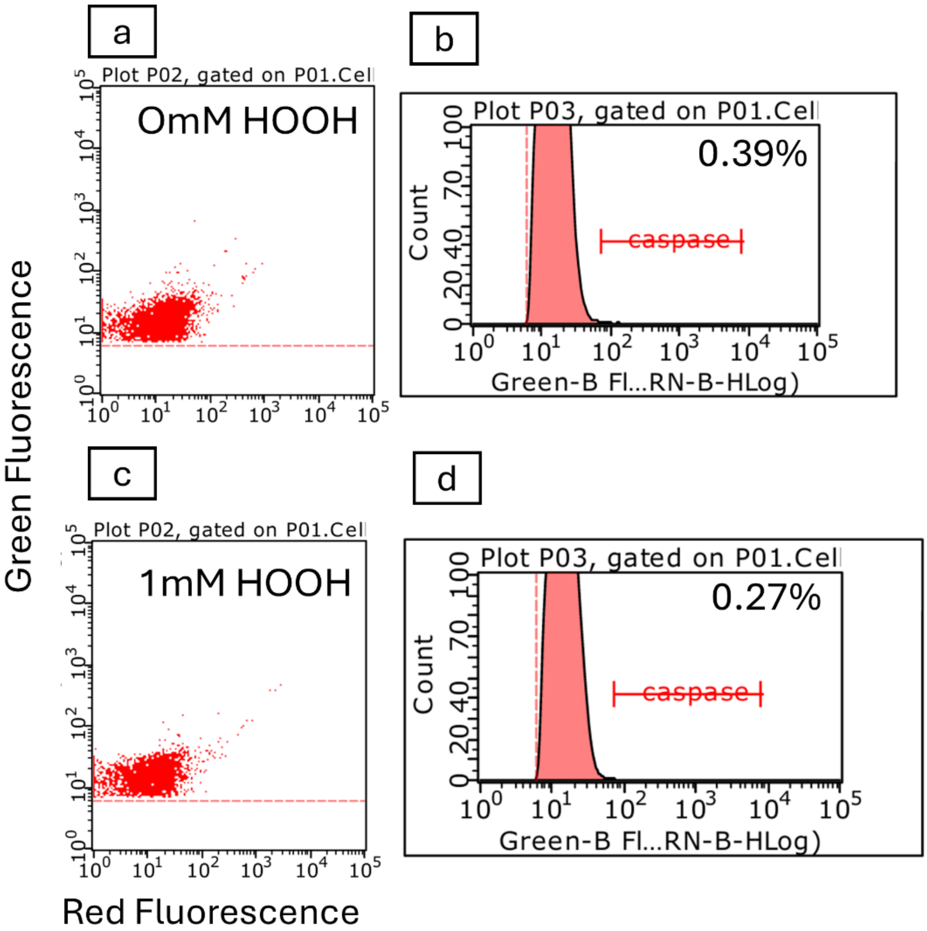


**Figure S4. The unmodified DEVDase detection yeast protocol was applied to fixed *Alteromonas* EZ55 cells. (a, c)** Dot plots of green versus red fluorescence for cells treated with 0 mM or 1 mM HOOH, respectively, gated on the *A. macleodii* population. **(b, d)** Corresponding histograms of green fluorescence (Green-B) for the 0 mM and 1 mM conditions; only 0.39% and 0.27% of events, respectively, fell within the caspase-positive gate.

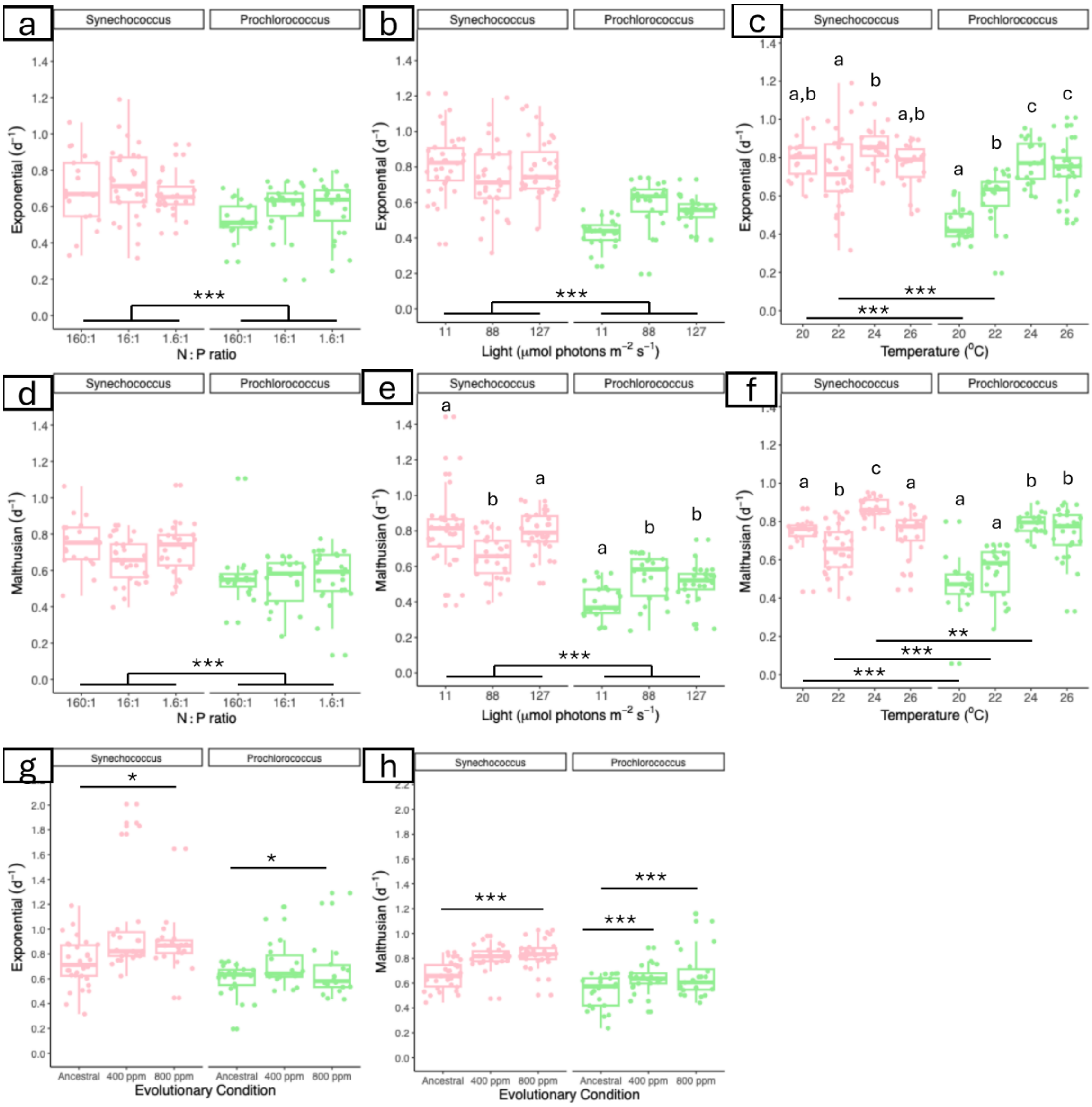



**Figure S5. Exponential (μ) and Malthusian (m) growth rates of *Parasynechococcus* (pink) and *Prochlorococcus* (green) across ecological gradients (a–f) and evolutionary $pCO_2$ conditions (g–h).** Boxes show interquartile range with median lines; whiskers extend to 1.5×IQR; points beyond are outliers. Data are from at least three transfers across five (a–f) or four (g–h) independent biological replicates. Letters above boxes indicate significant within-strain differences across treatments (Tukey post-hoc, $p < 0.05$); panels without letters indicate no significant within-strain differences. Brackets with asterisks indicate significant differences between *Parasynechococcus* and *Prochlorococcus* across all treatment levels (*** $p < 0.001$; ** $p < 0.01$; * $p < 0.05$).

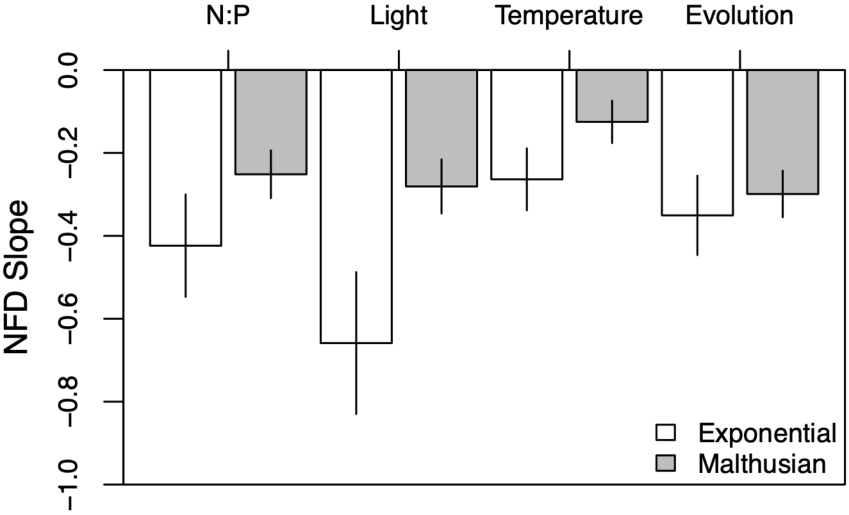


**Figure S6. Negative frequency dependence of fitness in 3-way cultures.** Bars show estimates of the slope of the regression of *Prochlorococcus* relative fitness on *Prochlorococcus* initial frequency for the different ecological and evolutionary gradients that were tested. Estimates were derived from linear models with initial frequency and treatment level included as non-interacting terms; the interaction term was not statistically significant for any of the experiments. Fitness values were calculated with either exponential (white bars) or Malthusian (gray bars) growth rates. Error bars represent the 95% confidence interval of the model parameter obtained from the *emtrends* function in R.

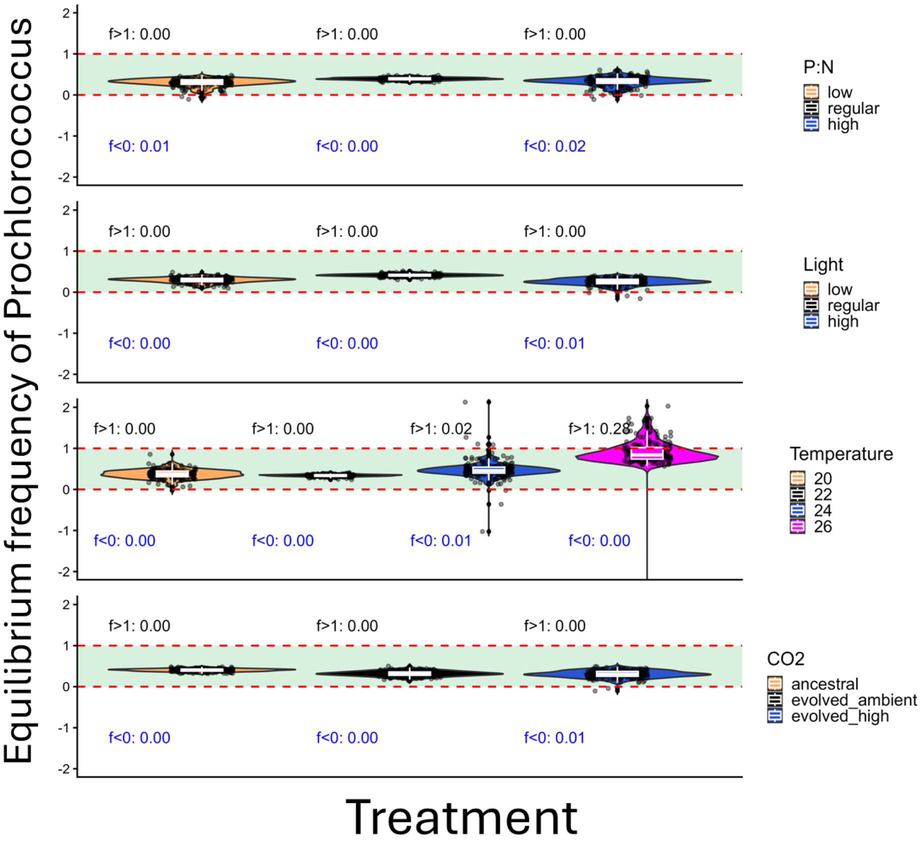



**Figure S7. Bootstrap distributions (n= 200 resamples) of the equilibrium frequency ($E_f$) for *Prochlorococcus* MIT9312 across ecological gradients and evolutionary treatments.** Red dashed lines indicate $E_f = 0$ and $E_f = 1$. The green-shaded region indicates the coexistence interval ($0 \leq E_f \leq 1$); values below $E_f = 0$ or above $E_f = 1$ indicate extinction of one competitor. The black annotations, $f(E_f > 1)$, and blue annotations, $f(E_f < 0)$, report the fractions of bootstrap estimates falling above or below the coexistence interval, respectively. Rows, from top to bottom, show P:N ratio, light, temperature, and evolutionary history ($CO_2$ treatment). Columns show Malthusian and exponential fitness estimates, respectively. BCa refers to the bias-corrected and accelerated bootstrap confidence-interval method used for the accompanying interval analysis.

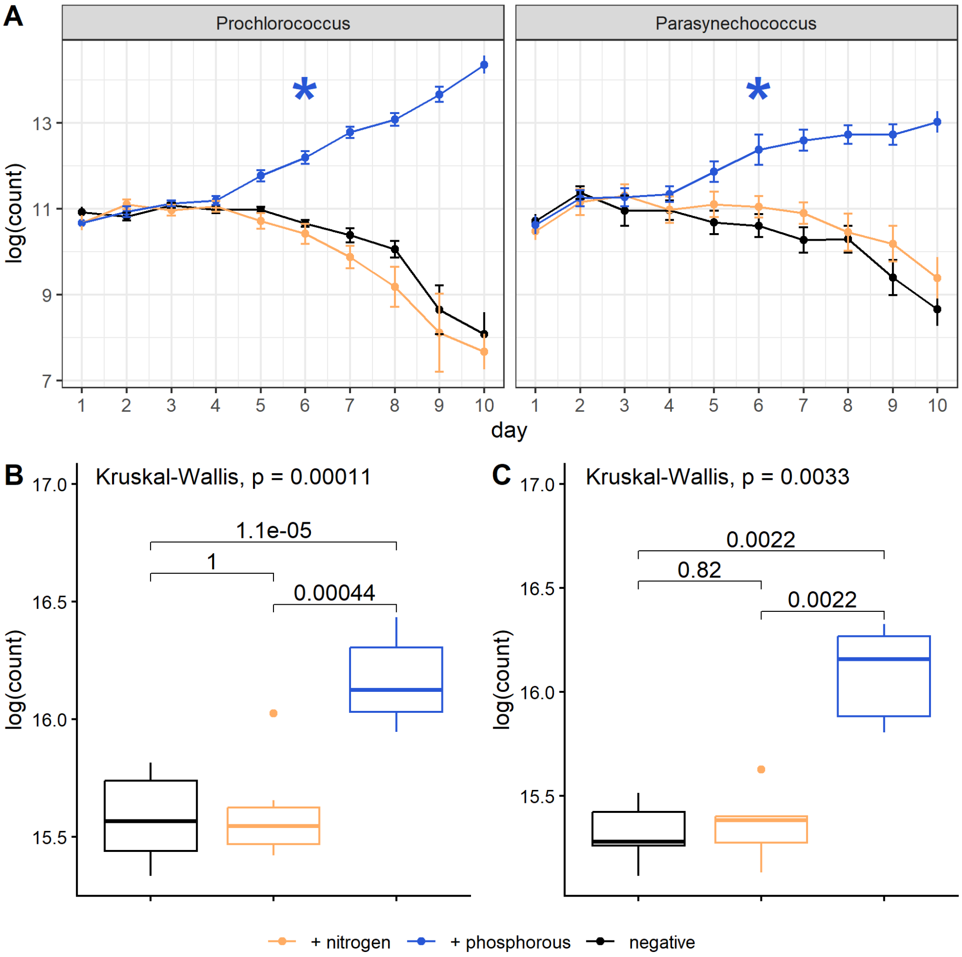


**Figure S8. The effect of spent media supernatant from three-way competing cultures on culture growth.** (A) *Prochlorococcus* and *Parasynechococcus*; (B) *Alteromonas* in coculture with cyanobacteria; (C) *Alteromonas* in bacteria-only cultures. Orange: spent media amended with N; Blue: Spent media amended with P; Black: unamended spent media. Statistical significance between slopes ($p < 0.05$) of P-growing cultures (blue) and either N-amended or unamended cultures is indicated by the blue asterisk (A).

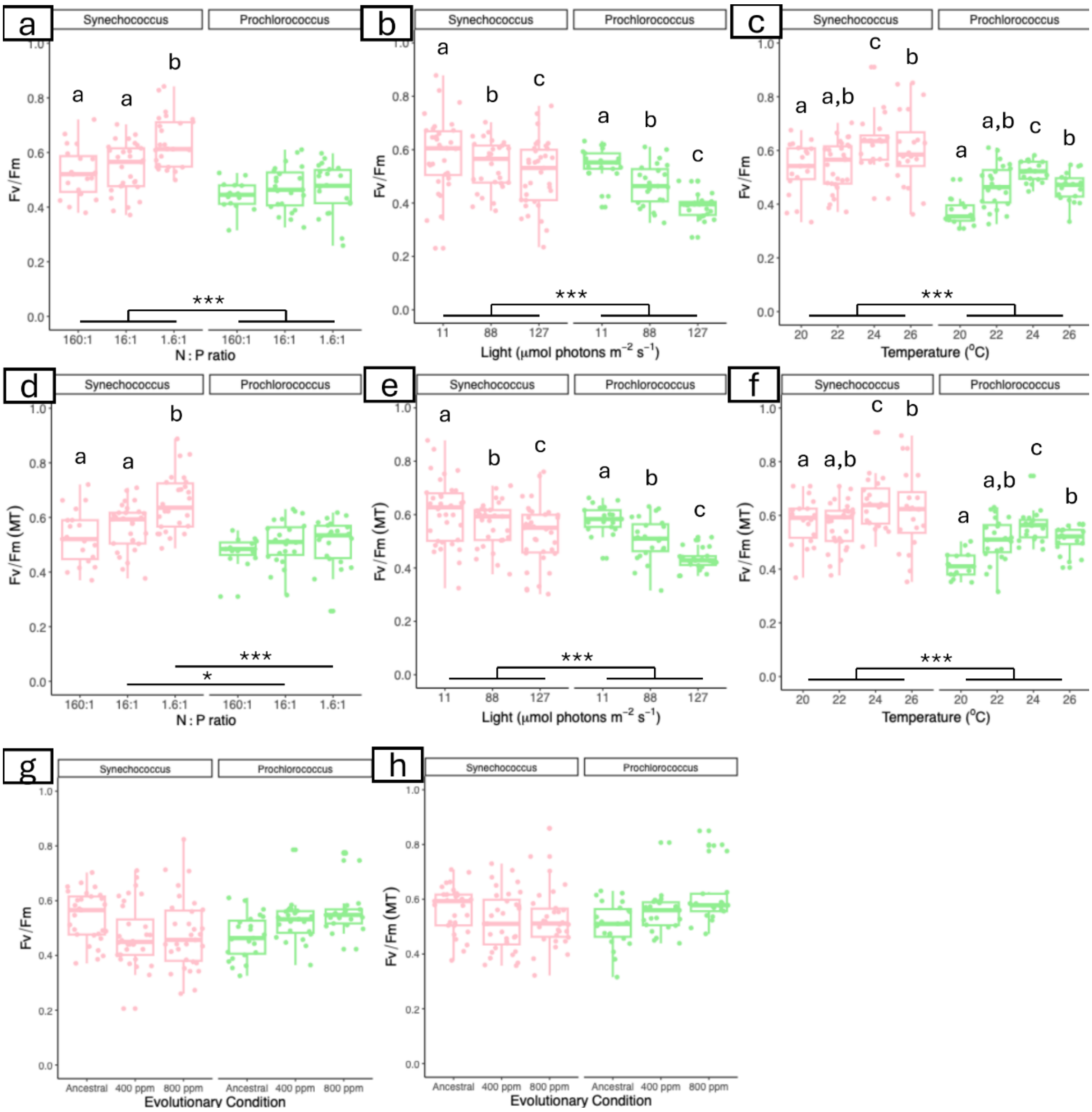



**Figure S9. Photosynthetic efficiency from single (Fv/Fm) and multiple turnover fluorescence (Fv/Fm(MT)) experiments of *Parasynechococcus* (pink) and *Prochlorococcus* (green) across ecological gradients.** Boxes show N:P ratio (a, d), light (b, e), temperature (c, f), and evolutionary $pCO_2$ conditions (g, h). Boxes show interquartile range with median lines; whiskers extend to 1.5×IQR; points beyond are outliers. Data are from at least three transfers across five (a–f) or four (g–h) independent biological replicates. Letters indicate significant within-strain differences across treatments (Tukey post-hoc, $p < 0.05$); panels without letters indicate no significant within-strain differences. Brackets with asterisks indicate significant between-strain differences (*** $p < 0.001$; * $p < 0.05$).

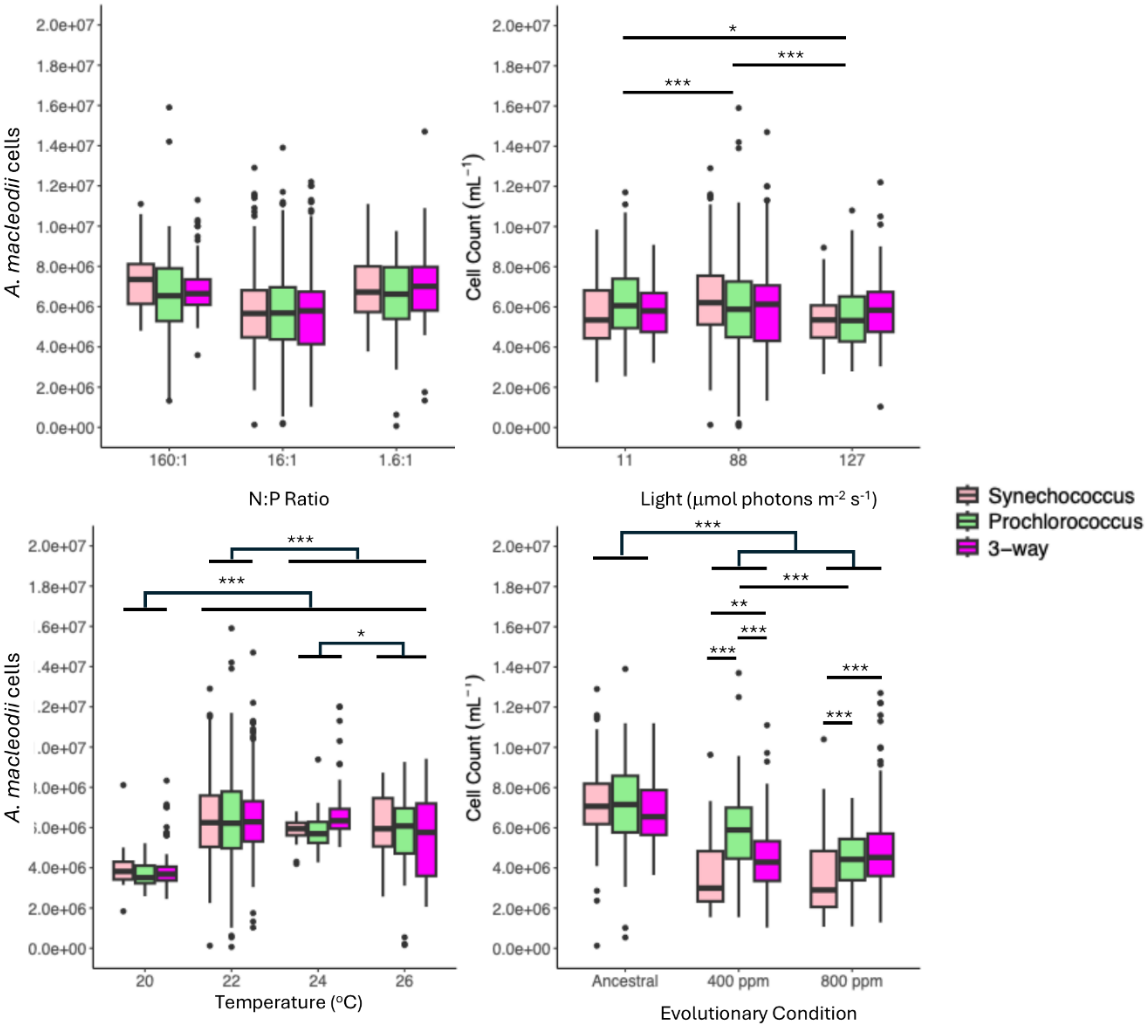



**Figure S10. *Alteromonas* cell densities under different experimental treatments.** Two-way cultures with *Parasynechococcus* (pink) or *Prochlorococcus* (green), and three-way co-cultures (magenta) are shown across N:P ratio (A), light intensity (B), temperature(C), and evolutionary $pCO_2$ history (D). Boxes show interquartile range, center lines medians, and points outliers. Brackets indicate significant differences based on *emmeans* analysis (* $p < 0.05$, ** $p < 0.01$, *** $p < 0.001$).

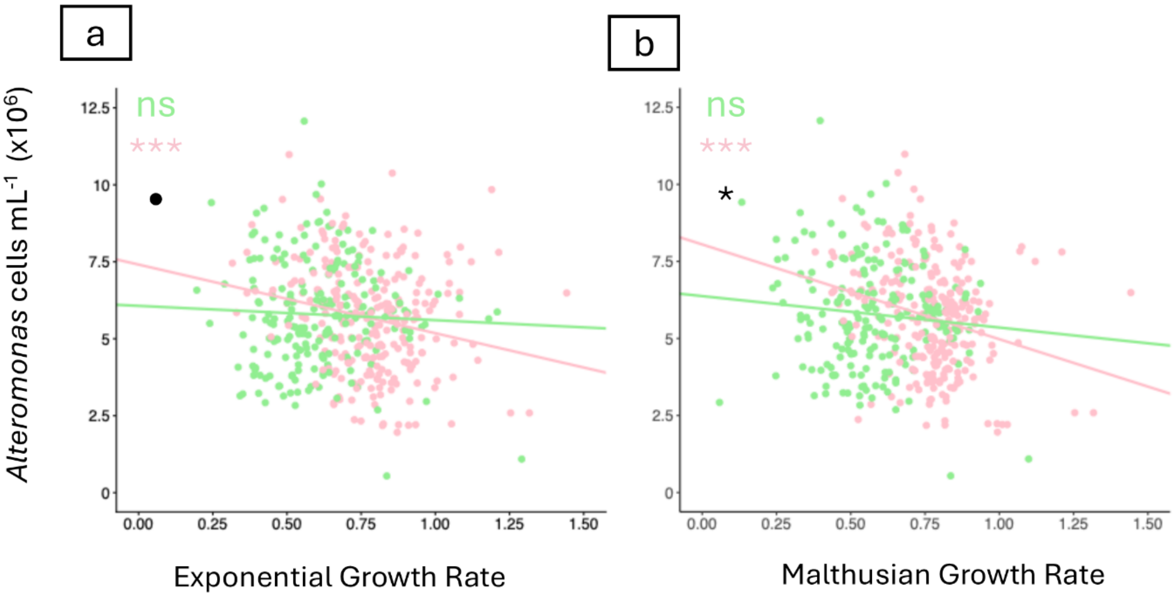


**Figure S11. *Alteromonas* cell abundance as a function of cyanobacterial (a) exponential and (b) malthusian growth rates in two-way co-cultures.** Points show individual observations for *Parassynechococcus* CC9311 (pink) and *Prochlorococcus* MIT9312 (green). Lines show linear model fits with strain as a covariate. Statistical results are shown in the top left corner of each panel; green and pink values indicate statistical support for a negative slope; black values indicate results of a test of a difference between the slopes of the two strains. •, $p < 0.1$; **, $p < 0.01$; ***, $p < 0.001$, ns, $p > 0.1$.

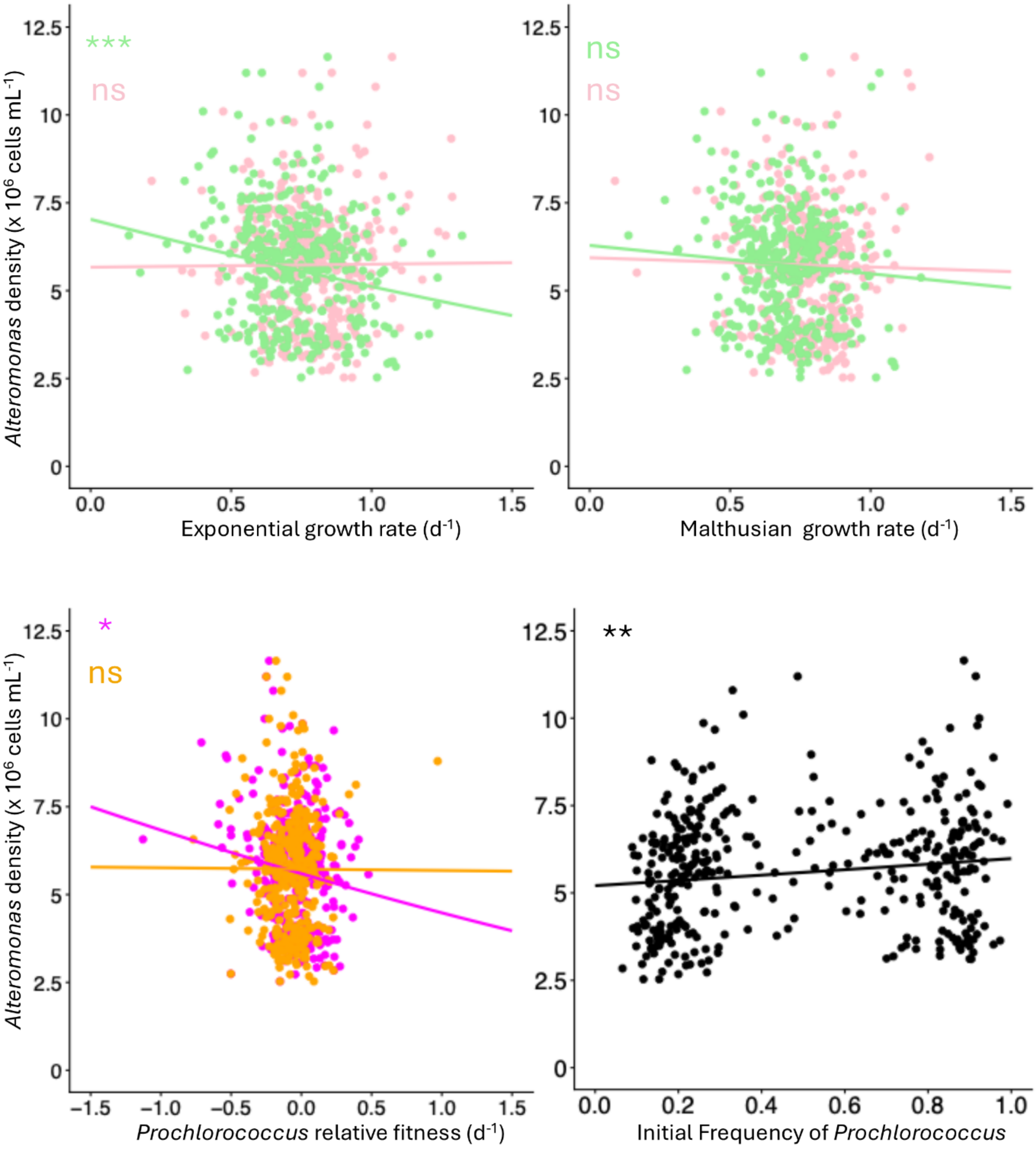


**Figure S12. Alteromonas cell abundance as a function of cyanobacterial parameters in three-way co-cultures.** (A) *Alteromonas* densities as a function of *Parasynechococcus* (pink) or *Prochlorococcus* (green) exponential growth rates. (B) As panel A, but showing Malthusian growth rates. (C) *Alteromonas* densities as a function of *Prochlorococcus* relative fitness calculated from exponential (magenta) or Malthusian (orange) growth rates. (D) Regression of *Alteromonas* density on initial *Prochlorococcus* frequency. Lines show linear model fits with strain as a covariate. Statistical comparisons of the indicated slopes to 0 are shown in the top left corner of each panel and correspond to the line with the same color; •, $p < 0.1$; *, $p < 0.05$, **, $p < 0.01$; ***, $p < 0.001$, ns, $p > 0.1$.

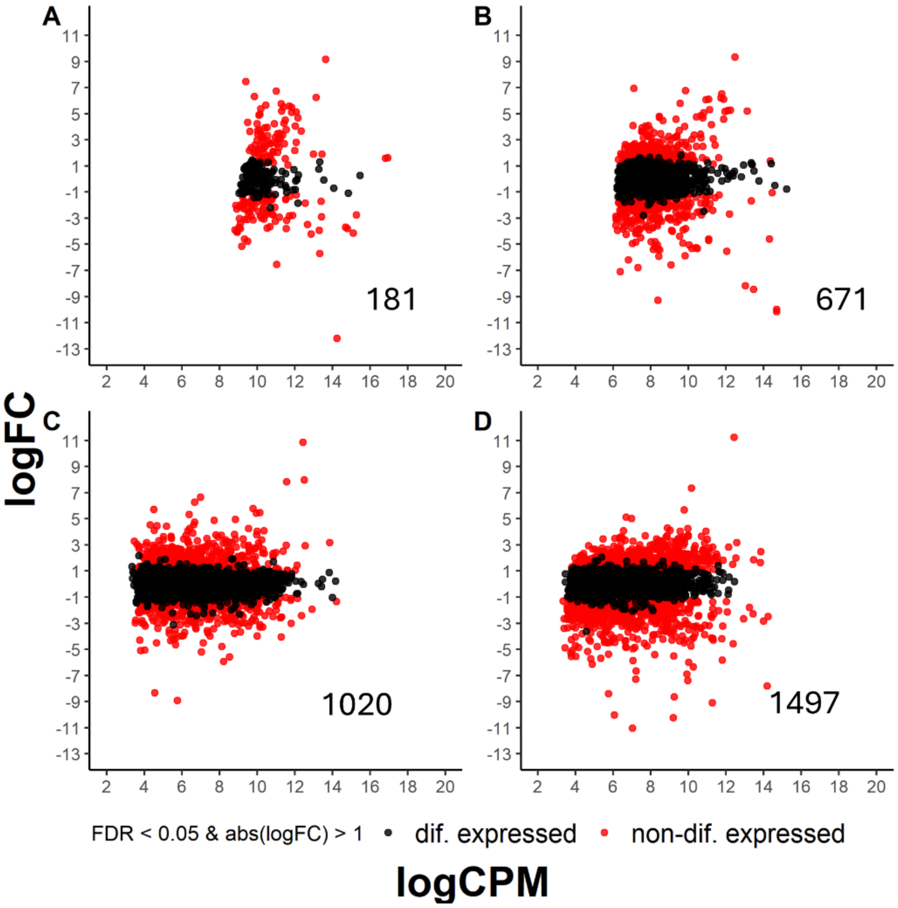


**Figure S13. Differential gene expression in ancestral *Prochlorococcus* (A), *Parasynechococcus* (B), and *Alteromonas* (C & D).** Panel C shows the impact of adding *Parasynechococcus* to a *Prochlorococcus*/*Alteromonas* two-way culture, and panel D shows the impact of adding *Prochlorococcus* to a *Parasynechococcus*/*Alteromonas* two-way culture. Expression for each gene is shown on the x-axis as the average abundance in $\log_2$ counts per million (CPM), and the $\log_2$ of the fold change (FC) on the y-axis. Significant differentially expressed genes (DEGs) (FDR < 0.05 and $|\log_2(FC)| > 1$) are highlighted in red. Values in the bottom right corner of each plot indicate the number of DEGs in each case.

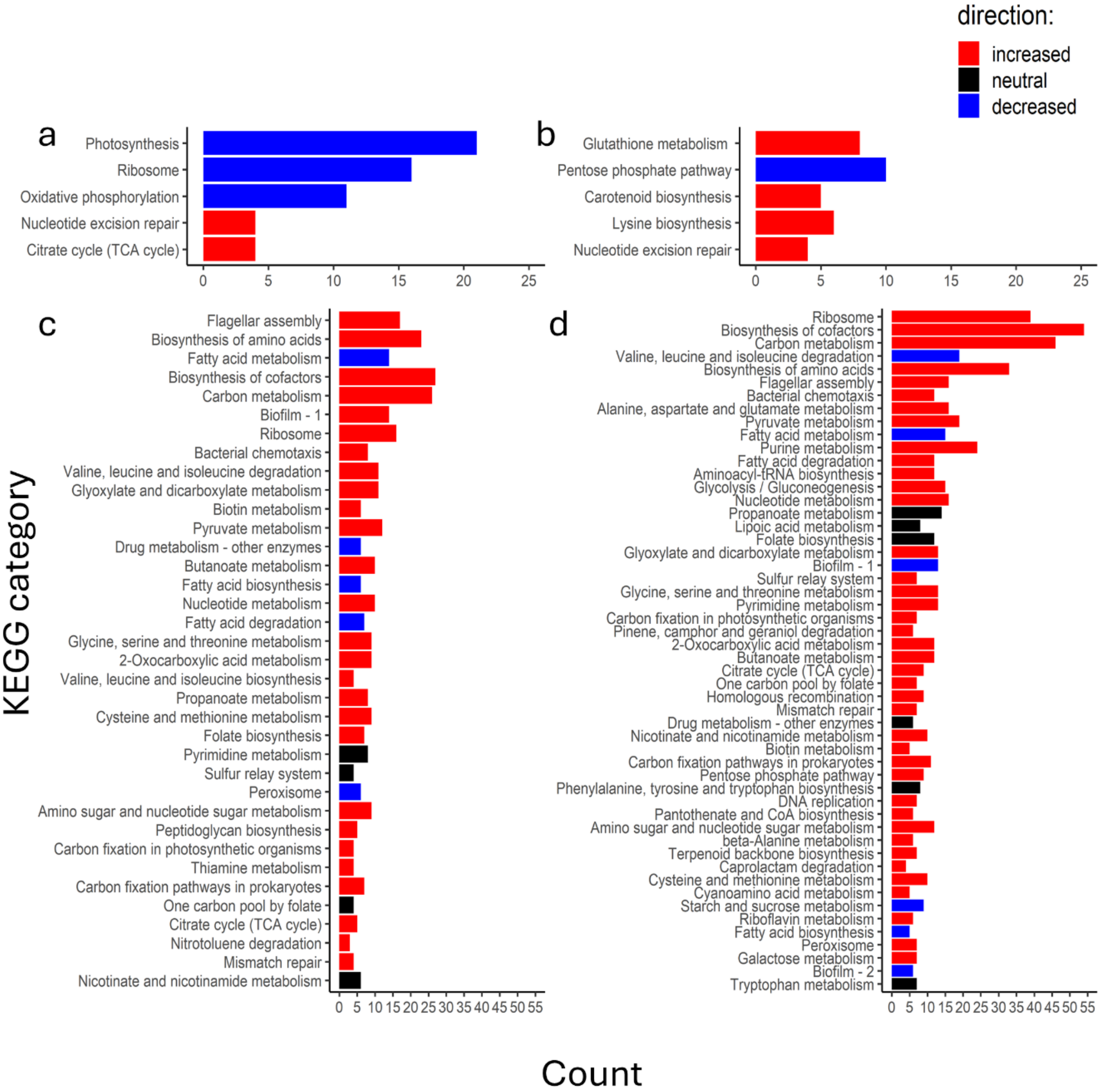


**Figure S14. Over-representation analysis (ORA) of significantly changed KEGG pathways.** (A) ancestral *Prochlorococcus* ($p < 0.05$); (B) ancestral *Parasynechococcus* ($p < 0.05$); (C) the effect on *Alteromonas* gene expression from adding *Parasynechococcus* to a *Prochlorococcus/Alteormonas* two-way culture; (D) the effect on *Alteromonas* of adding *Prochlorococcus* to a *Parasynechococcus/Alteromonas* two-way culture. Count indicates the number of differentially expressed genes annotated to each KEGG pathway. For each pathway, direction was determined by summing the sign of the log fold-change (logFC) across all genes annotated to that pathway (+1 for logFC $> 0$, $-1$ for logFC $< 0$): a positive sum was classified as increased, a negative sum as decreased, and a sum of zero as neutral.

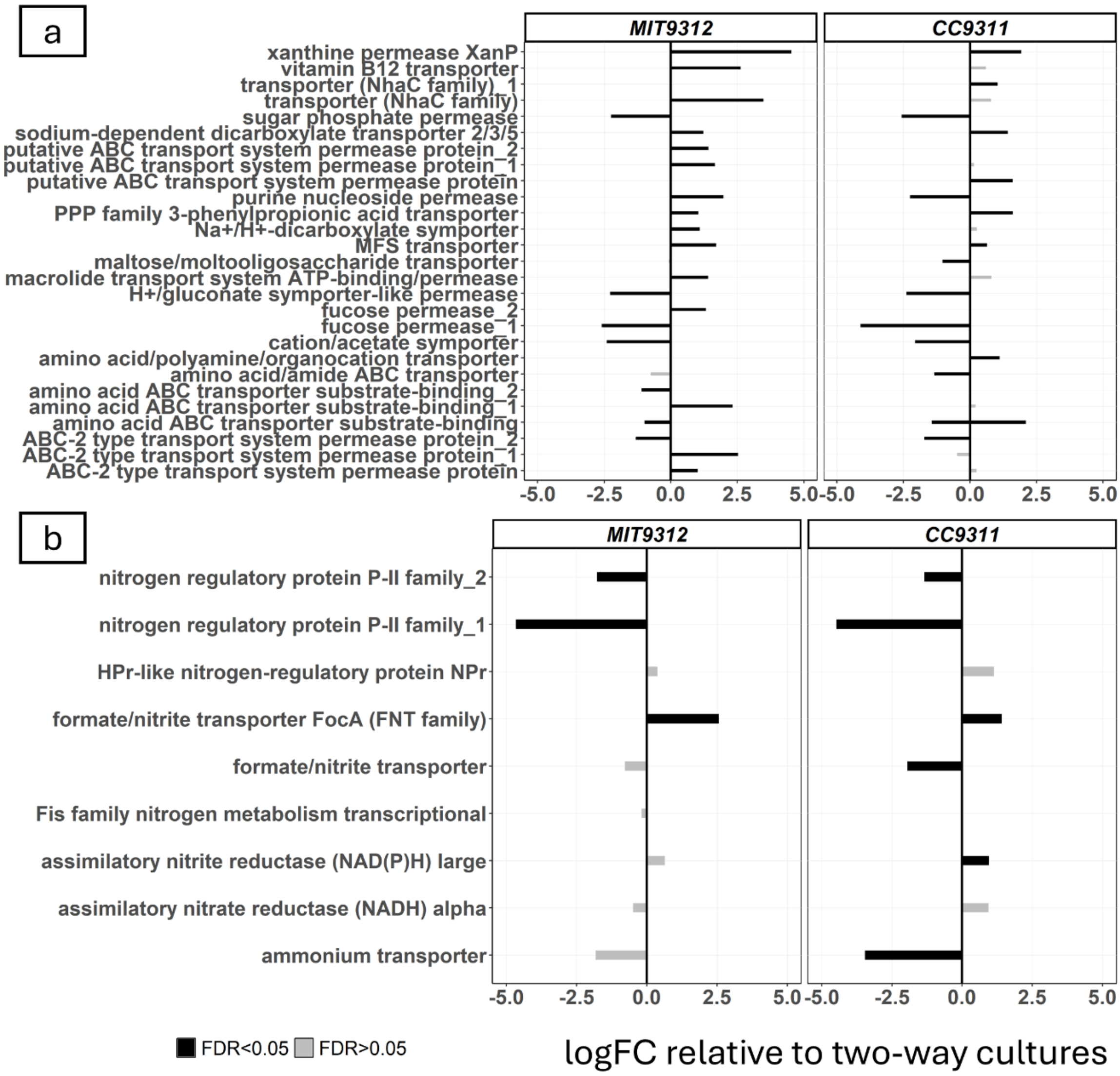


**Figure S15. Carbon-related (a) and nitrogen-related genes (b) in *Alteromonas* in response to the introduction of *Prochlorococcus* MIT9312 and *Parasynechococcus* CC9311 in ancestral three-way co-cultures**. $Log_2$ fold change (logFC) is plotted relative to two-way co-cultures with each cyanobacterium respectively. Black bars indicate FDR < 0.05; grey bars indicate FDR > 0.05.

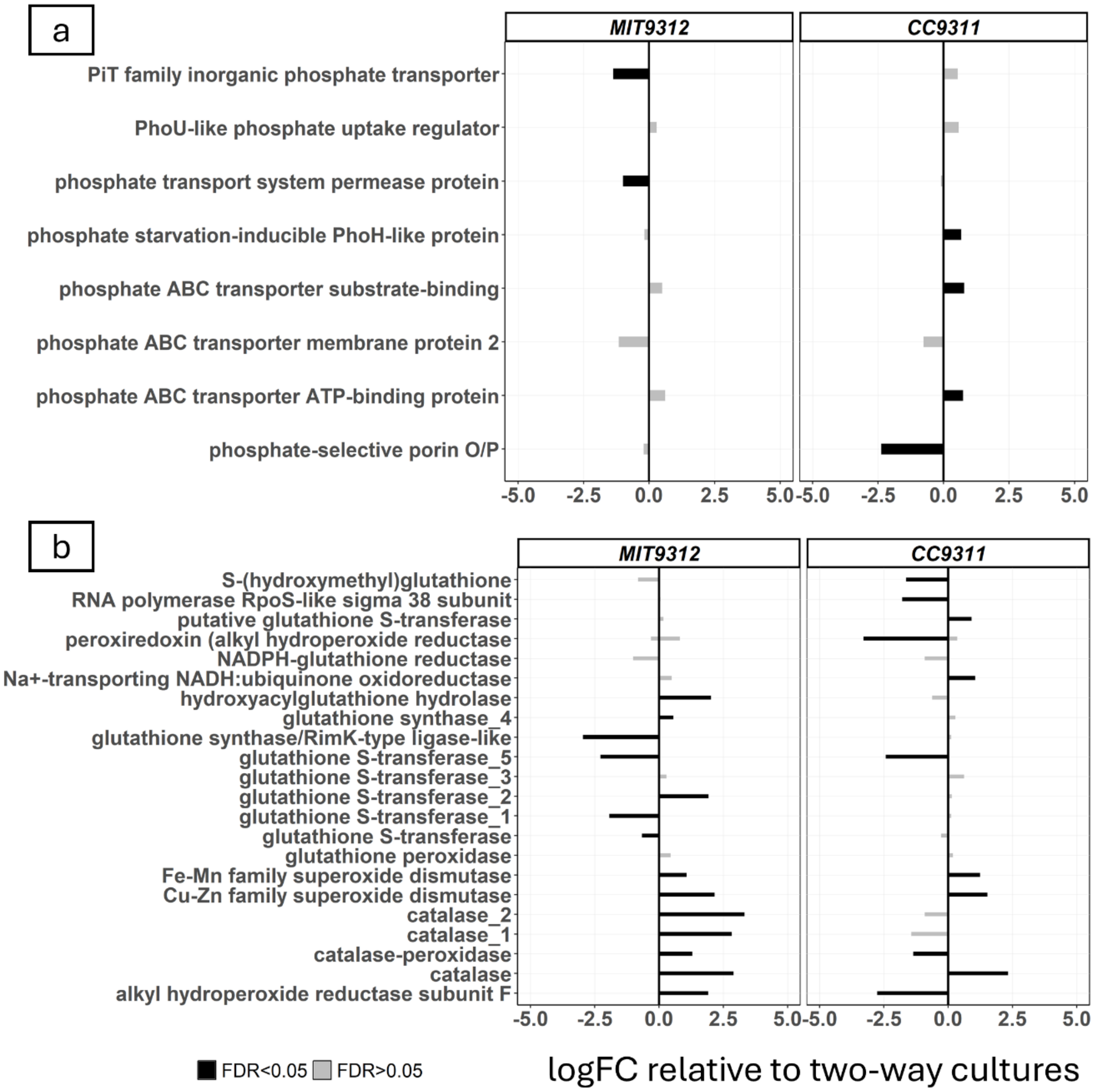


**Figure S16. Phosphate-related (a) and stress-related genes (b) in *Alteromonas* in response to the introduction of *Prochlorococcus* MIT9312 and *Parasynechococcus* CC9311 in ancestral three-way co-cultures**. $Log_2$ fold change (logFC) is plotted relative to two-way co-cultures with each cyanobacterium respectively. Black bars indicate FDR < 0.05; grey bars indicate FDR > 0.05.

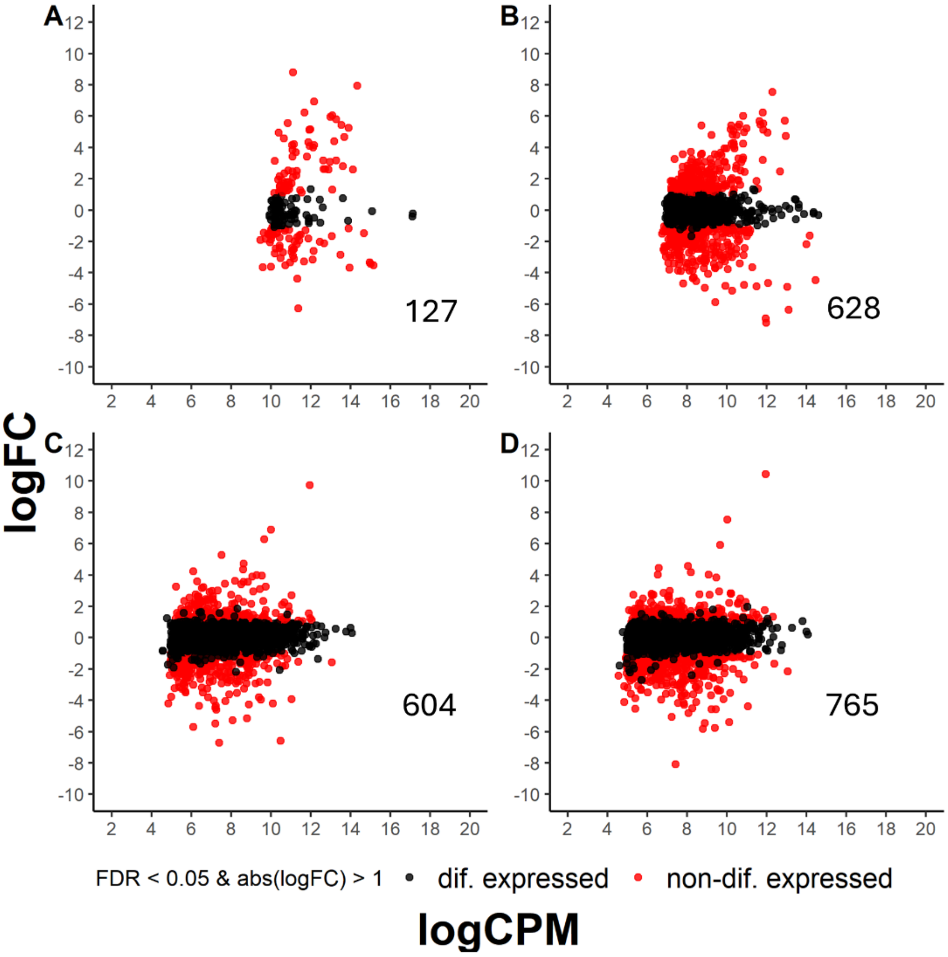


**Figure S17. Differential gene expression in evolved *Prochlorococcus* (A), *Parasynechococcus* (B), and *Alteromonas* (C & D) between three- and two-way co-culture conditions.** Panel C shows the impact of adding *Parasynechococcus* to a *Prochlorococcus/Alteromonas* two-way culture, and panel D shows the impact of adding Prochlorococcus to a *Parasynechococcus/Alteromonas* two-way culture. Expression for each gene is shown on the x-axis as the average abundance in $\log_2$ counts per million (CPM), and the $\log_2$ of the fold change (FC) on the y-axis. Genes which are significantly differentially expressed (FDR $< 0.05$ and $|\log_2(FC)| > 1$) are highlighted in red. Values in the bottom right corner of each plot indicate the number of genes significantly differentially regulated in each case.

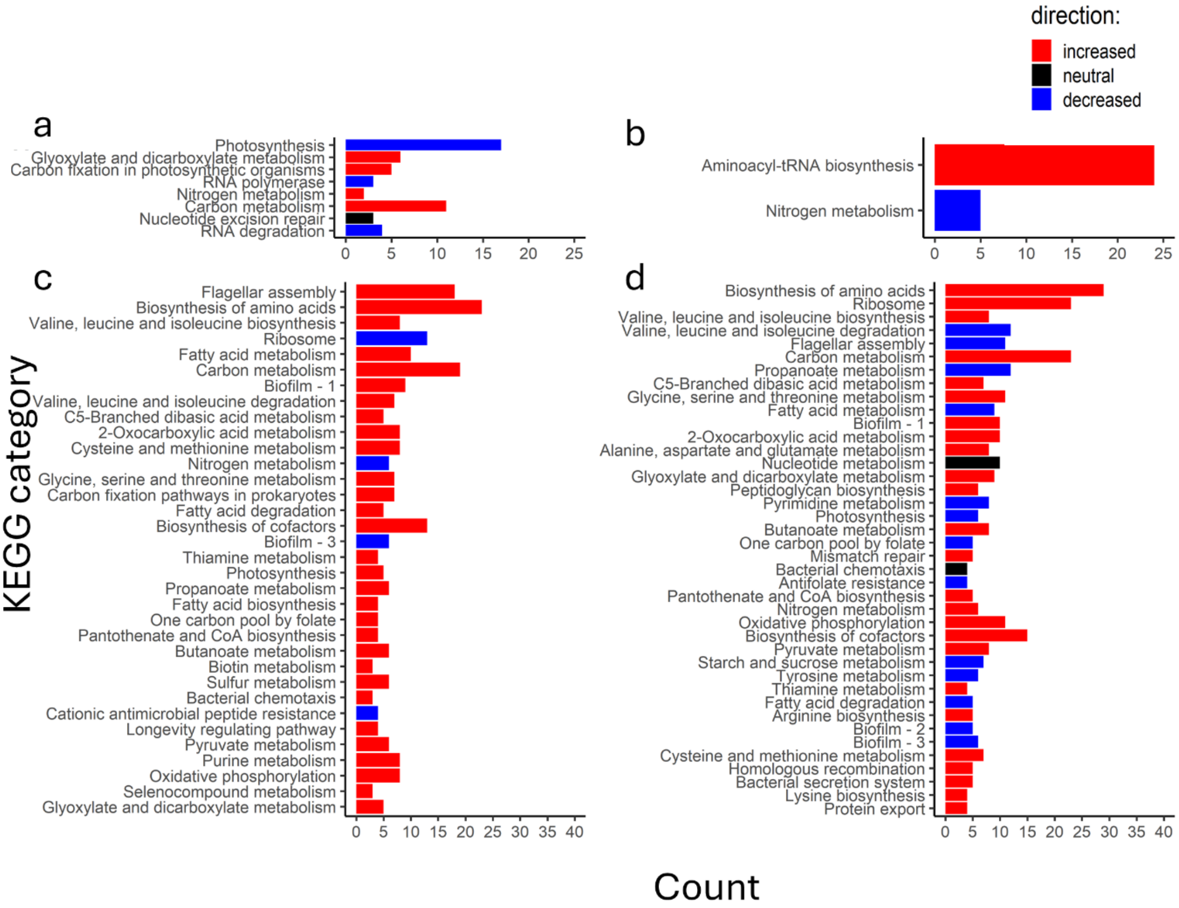


**Figure S18. Plots for over-representation analysis (ORA) of significantly changed KEGG pathways in evolved cultures between two- and three-way co-cultures.** (A) *Prochlorococcus* MIT9312 ($p < 0.05$), (B) *Parasynechococcus* CC9311 ($p < 0.05$), (C) and (D) *Alteromonas* ($p < 0.01$). Panel C shows the impact of adding *Parasynechococcus* to a *Prochlorococcus/Alteromonas* two-way culture, and panel D shows the impact of adding *Prochlorococcus* to a *Parasynechococcus/Alteromonas* two-way culture. Count indicates the number of differentially expressed genes annotated to each KEGG pathway. For each pathway, direction was determined by summing the sign of the log fold-change (logFC) across all genes annotated to that pathway (+1 for logFC > 0, −1 for logFC < 0): a positive sum was classified as increased, a negative sum as decreased, and a sum of zero as neutral.

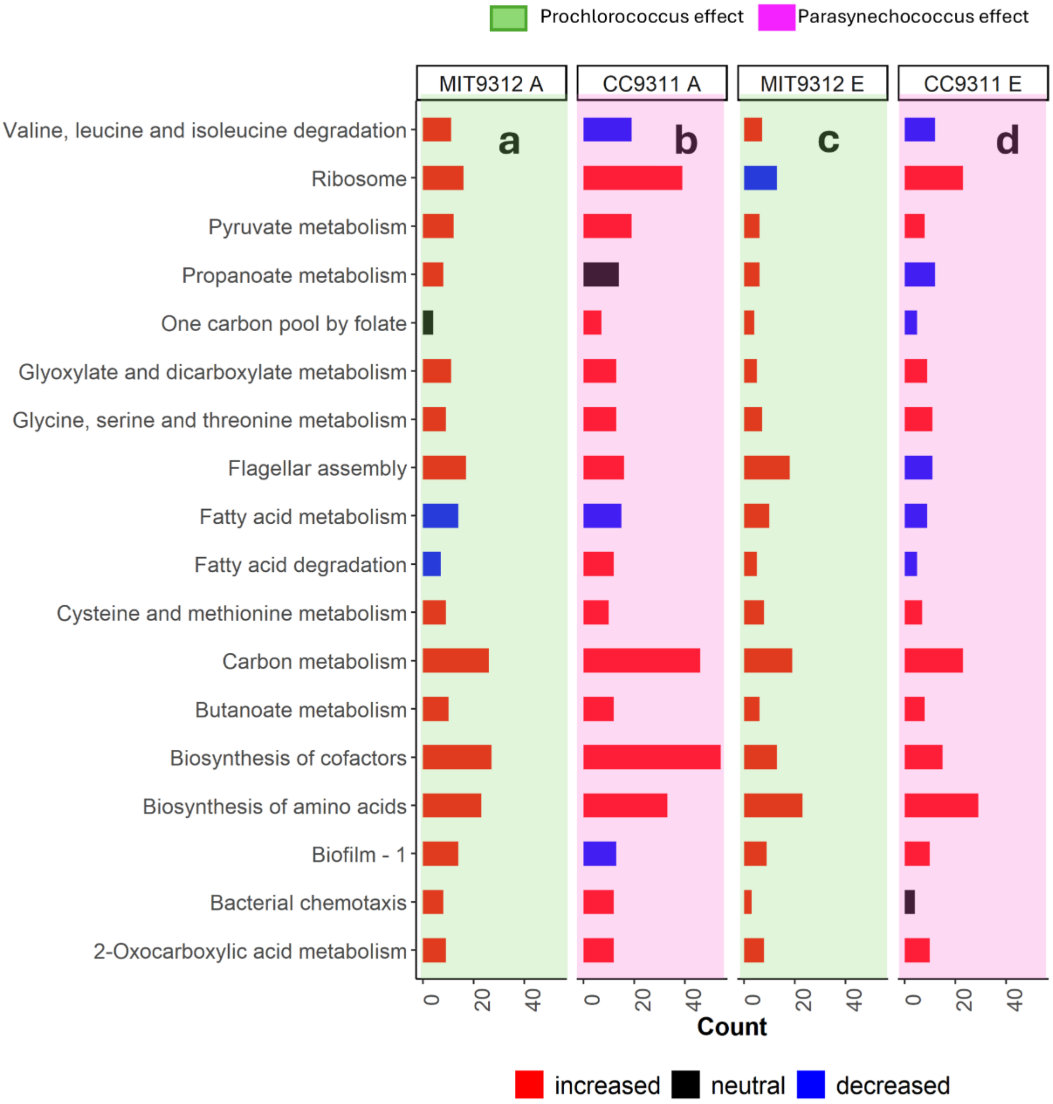


**Figure S19. Shared overrepresented ($p < 0.01$) KEGG pathways in *Alteromonas* response to *Prochlorococcus* MIT9312 and *Parasynechococcus* CC9311 effects in ancestral (A) and evolved (E) in three-way cocultures.** Differentially expressed genes due to the *Prochlorococcus* (a, c) and *Parasynechococcus* (b, d) effects are relative to *Alteromonas*/*Parasynechococcus* and *Alteromonas*: *Prochlorococcus* cocultures, respectively.

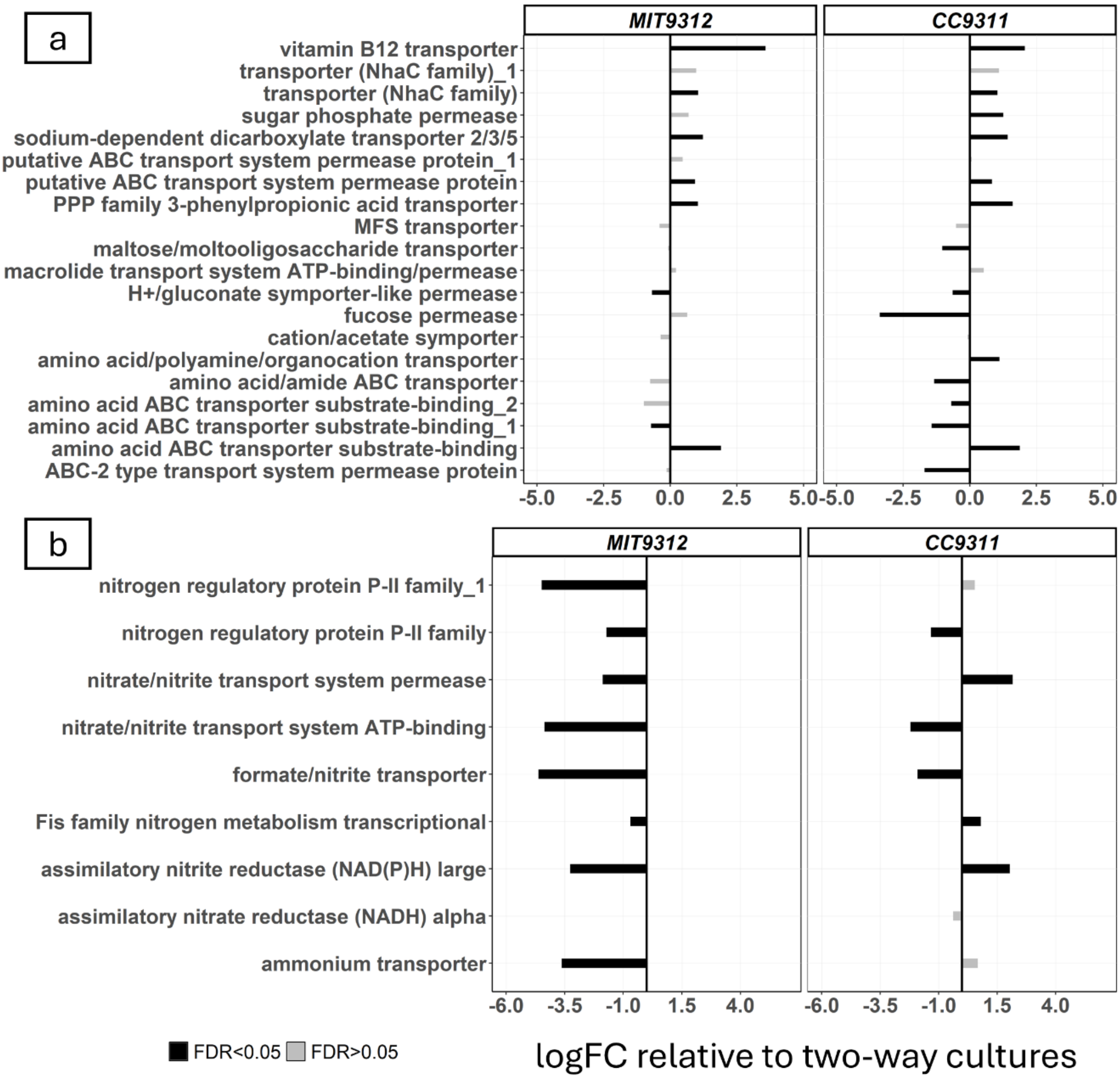


**Figure S20. Response of carbon-related (a) and nitrogen-related (b) genes in *Alteromonas* to the introduction of *Prochlorococcus* MIT9312 and *Parasynechococcus* CC9311 in evolved three-way co-cultures**. $Log_2$ fold change (logFC) is plotted relative to two-way co-cultures with each cyanobacterium respectively. Black bars indicate FDR < 0.05; grey bars indicate FDR > 0.05.

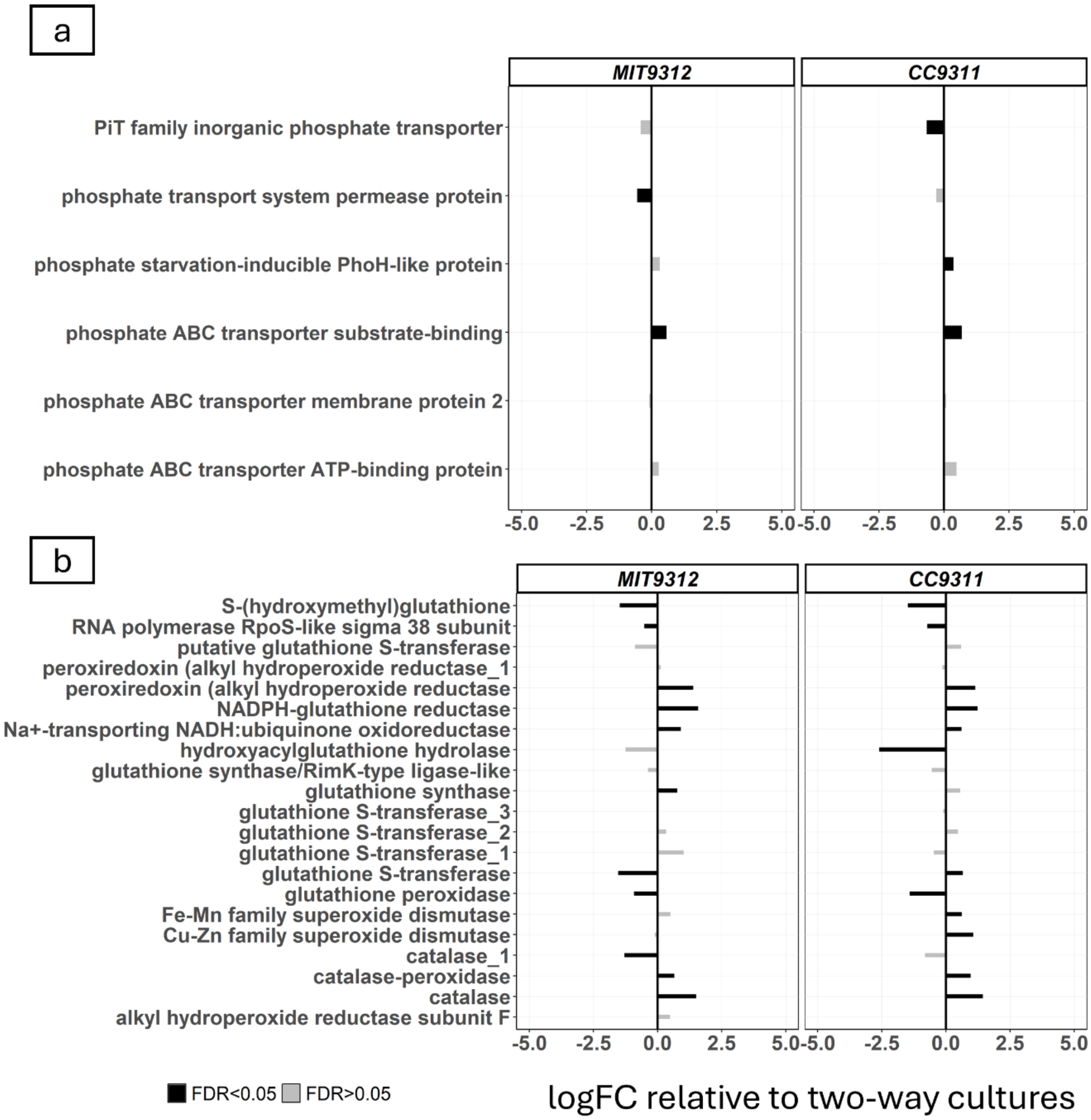



**Figure S21. Phosphate-related (a) and stress-related genes (b) in *Alteromonas* in response to the introduction of *Prochlorococcus* MIT9312 and *Parasynechococcus* CC9311 in evolved three-way co-cultures**. $Log_2$ fold change (logFC) is plotted relative to two-way co-cultures with each cyanobacterium respectively. Black bars indicate FDR < 0.05; grey bars indicate FDR > 0.05.

**Table S1.** Carbonate chemistry for cyanobacteria co-cultures. Alkalinity, pH, and salinity were used as the input values in the *oa* function of the *seacarb* package to calculate chemical media additions necessary to mimick current (i.e., ~8.05 pH) and projected year 2100 (i.e., ~7.78 Ph) $pCO_2$ conditions. Media from batches 8-11 were not manipulated because pH were close to current ocean $pCO_2$ condition.

| batch | Evolutionary $CO_2$ condition | Assay $pCO_2$ condition | pH (before additions) | Alkalinity (before additions) | Salinity | Temp. | Treatment | pH (after additions) |
|---|---|---|---|---|---|---|---|---|
| 1 | 400 ppm | 400 ppm | 7.89 ± 0.03 | 2296 | 36.6 | 22 | Evolution | 8.17 ± 0.02 |
| | 400 ppm | 800 ppm | | | | 22 | Evolution | 7.75 ± 0.1 |
| 2 | 400 ppm | 400 ppm | 8.02 ± 0.009 | 2403 | 36.6 | 22 | Evolution | 8.11 ± 0.006 |
| | 800 ppm | 800 ppm | | | | 22 | Evolution | 7.77 ± 0.004 |
| 3 | 400 ppm | 400 ppm | 8.05 ± 0.01 | 2451 | | 22 | Evolution | 8.06 ± 0.006 |
| | 800 ppm | 800 ppm | | | 36.3 | 22 | Evolution | 7.77 ± 0.008 |
| 4 | ancestral | 400 ppm | 7.92 ± 0.008 | 2342 | 34.9 | 22 | Eco. gradient N:P | 8.08 ± 0.009 |
| 5 | ancestral | 400 ppm | 7.98 ± 0.06 | 2358 | 36.3 | 22 | Eco. gradient N:P | 8.10 ± 0.05 |
| 6 | ancestral | 400 ppm | 7.96 ± 0.04 | 2392 | 36.6 | 22 | Eco. gradient N:P | 8.04 ± 0.005 |
| 7 | ancestral | 400 ppm | 7.99 ± 0.09 | 2482 | 35.9 | 22 | Eco. gradient N:P | 8.02 ± 0.005 |
| 8 | ancestral | 400 ppm | 8.04 ± 0.01 | | 36.4 | 22 | Eco. gradient light | 8.04 ± 0.01 |
| 9 | ancestral | 400 ppm | 8.05 ± 0.05 | | 35.7 | 22 | Eco. gradient light | 8.05 ± 0.005 |
| 10 | ancestral | 400 ppm | 8.02 ± 0.05 | | 34.2 | 26 | Eco. gradient temp. | 8.02 ± 0.005 |
| 11 | ancestral | 400 ppm | 8.008 ± 0.09 | | 35.1 | 26 | Eco. gradient temp. | 8.008 ±0.009 |
| 12 | ancestral | 400 ppm | 7.90 ± 0.003 | 2360 | 35.5 | 24 | Eco. gradient temp. | 8. 06 ± 0.01 |
| 13 | ancestral | 400 ppm | 7.95 ± 0.003 | 2407 | 34.9 | 24 | Eco. gradient temp. | 8.06 ± 0.006 |
| 14 | ancestral | 400 ppm | 7.94 ± 0.004 | 2373 | 35.6 | 20 | Eco. gradient temp. | 8.03 ± 0.005 |
| 15 | ancestral | 400 ppm | 7.99 ± 0.007 | 2481 | 34.6 | 20, 22,26 | supernatant | 8.07 ± 0.006 |

**Supplemental Tables 2-9 are .csv files available with the supplemental material**

**Table S2.** For ancestral cultures, differentially regulated genes between three and two-way competition conditions for *Prochlorococcus* MIT9312

**Table S3.** For ancestral cultures, differentially regulated genes between three and two-way competition conditions for *Synechococcus CC9311*

**Table S4.** For ancestral cultures, differentially regulated genes between three and two-way competition conditions for *Alteromonas* relative to two-way CC9311 co-cultures.

**Table S5.** For ancestral cultures, differentially regulated genes between three and two-way competition conditions for *Alteromonas* relative to two-way MIT9312 co-cultures.

**Table S6.** For evolved cultures, differentially regulated genes between three and two-way competition conditions for *Prochlorococcus* MIT9312

**Table S7.** For evolved cultures, differentially regulated genes between three and two-way competition conditions for *Synechococcus CC9311*

**Table S8.** For evolved cultures, differentially regulated genes between three and two-way competition conditions for *Alteromonas* relative to two-way CC9311 co-cultures.

**Table S9.** For evolved cultures, differentially regulated genes between three and two-way competition conditions for *Alteromonas* relative to two-way MIT9312 co-cultures.

### Appendix 1: Three-way coexistence model.

Our culture experiments make certain predictions regarding the stable coexistence between *Prochlorococcus*, *Parasynechococcus*, and *Alteromonas*. Here we develop a mathematical model incorporating these predictions to explore their dynamics and potential evolutionary consequences. The model makes several assumptions:

1. Growth occurs at steady-state, as in a chemostat, with a regular inflow concentration $p_0$ of the limiting nutrient in the system, which is modeled here as phosphorus ($P$) as was shown in our culture experiments, and a regular washout $\omega$ that removes both nutrients and cells.

2. *Prochlorococcus* is a superior competitor for $P$. Thus, the phosphorus half saturation constants $k$ for *Prochlorococcus* ($k_\pi$), *Parasynechococcus* ($k_s$), and *Alteromonas* ($k_a$) obey the constraint $k_\pi < \{k_s, k_a\}$. We assume that all of these constants are much lower than $p_0$.

3. All organisms experience Monod growth with $P$ as the limiting nutrient for *Prochlorococcus* and *Parasynechococcus*, and with $A$ being co-limited by $P$ and carbon ($C$), having $k_c$ as the half-saturation constant for C. Maximum growth rates are given for the three species as $\mu_\pi$, $\mu_s$, and $\mu_a$, and we assume that $\omega < \{\mu_\pi, \mu_s\} << \mu_a$. Producing a new cell consumes P (for all three, with cell quotas $q_\pi$, $q_s$, and $q_a$) and C (for *Alteromonas* only, with cell quota $q_c$).

4. *Prochlorococcus* has the Black Queen dependency on *Alteromonas* to maximize its growth rate. Rather than directly model inhibitor levels in the system (e.g., Lenski and Hattingh 1986), we introduce a death rate $d$ for *Prochlorococcus* alone. All other organisms are assumed to have negligible cell death beyond the steady-state washout term $\omega$. We assume that *Parasynechococcus* has a negligible “helper” impact on *Prochlorococcus* compared to *Alteromonas*, and that the latter reduces the magnitude of $d$ according to an inverse Monod function with $r$ as the cell density half-saturation constant (i.e., the cell density of *Alteromonas* that reduces $d$ by 50%).

5. The only source of $C$ in the system is exudation by phytoplankton, which occurs at a per-cell rate of $x_\pi$ and $x_s$ for *Prochlorococcus* and *Parasynechococcus*, respectively. Based on evidence from our model of the inverse relationship between *Prochlorococcus* growth rate and *Alteromonas* cell density, we introduce a term that reduces $C$ exudation by *Prochlorococcus* at the same rate that *Alteromonas* reduces the death term $d$. We chose this option because we felt it was reasonable to conclude that unhealthy or dying *Prochlorococcus* cells could be a major source of $C$ for *Alteromonas*, and also because it is more mathematically tractable than directly linking $C$ exudation to the instantaneous *Prochlorococcus* growth rate. However, we do not think our conclusions would be substantially impacted by using growth rate instead.

We thus develop the following system of differential equations for the full model, where $\Pi$ is *Prochlorococcus*, $S$ is *Parasynechococcus*, and $A$ is *Alteromonas*, and where the other parameters represent attributes defined in Table A1:

$$\frac{\Delta P}{\Delta t} = \omega(p_0 - P) - q_\pi \left(\mu_\pi \left(\frac{P}{k_\pi + P}\right) \Pi\right) - q_s \left(\mu_s \left(\frac{P}{k_s + P}\right) S\right) - q_a \left(\mu_a \left(\frac{P}{k_a + P}\right)\left(\frac{C}{k_c + C}\right) A\right) \quad (1)$$

$$\frac{\Delta C}{\Delta t} = x_\pi \left(\frac{r}{r+A}\right)\Pi + x_s S - q_C \left(\mu_A \left(\frac{P}{k_a+P}\right)\left(\frac{C}{k_c+C}\right)A\right) - \omega C \quad (2)$$

$$\frac{\Delta \Pi}{\Delta t} = \mu_\pi \left(\frac{P}{k_\pi+P}\right)\Pi - d\left(\frac{r}{r+A}\right)\Pi - \omega \Pi \quad (3)$$

$$\frac{\Delta S}{\Delta t} = \mu_s \left(\frac{P}{k_s+P}\right)S - \omega S \quad (4)$$

$$\frac{\Delta A}{\Delta t} = \mu_a \left(\frac{P}{k_a+P}\right)\left(\frac{C}{k_c+C}\right)A - \omega A \quad (5)$$

***Single-species equilibria.*** We first consider the case where each organism grows by itself in the steady-state system, and solve for equilibrium conditions (i.e., by setting the differential to zero, with solutions indicated below by hat notation for the integrated variables) within the constraints set out in Table A1. Considering a system only containing *Alteromonas*, equations (3) and (4) zero out and equation (2) reduces to:

**Table A1. Variables and parameters in the model.** Variables are given as capitals; parameters are given in lower case. Default/starting values were used in numerical simulations unless otherwise stated.

| Symbol | Variable/parameter | Constraints | Default/Starting Value |
|---|---|---|---|
| $P$ | Phosphorus | >=0 | $2 \text{ x } 10^{-6}$ mol $L^{-1}$ |
| $C$ | Carbon | >=0 | 0 nM |
| $\Pi$ | *Prochlorococcus* | >=0 | $1 \text{ x } 10^{7}$ cells $L^{-1}$ |
| $S$ | *Parasynechococcus* | >=0 | $1 \text{ x } 10^{7}$ cells $L^{-1}$ |
| $A$ | *Alteromonas* | >=0 | $1 \text{ x } 10^{7}$ cells $L^{-1}$ |
| $p_0$ | Phosphorus inflow | >0 | $2 \text{ x } 10^{-6}$ mol $L^{-1}$ |
| $w$ | Washout rate | >0 | 0.24 $d^{-1}$ |
| $k_\pi$, $k_s$, $k_a$ | Phosphorus half-saturation constants | $0 < k_p < \{k_s, k_a\} << p_0$ | $\{5, 10, 10\} \text{ x } 10^{-9}$ mol $L^{-1}$ |
| $k_c$ | Carbon half-saturation constant | >0 | $2 \text{ x } 10^{-8}$ mol $L^{-1}$ |
| $q_\pi$, $q_s$, $q_a$ | Phosphorus cell quotas | $0 < \{q_p,q_s,q_a\}$ | $1 \text{ x } 10^{-16}$ mol $cell^{-1}$ |
| $q_c$ | Carbon cell quota | $0 < q_c$ | $1 \text{ x } 10^{-14}$ mol $cell^{-1}$ |
| $\mu_\pi$, $\mu_s$, $\mu_a$ | Maximum growth rates | $w < \{m_p, m_s\} << m_a$ | $\{0.7,0.7,12\}$ $d^{-1}$ |
| $d$ | Maximum *Prochlorococcus* death rate | >=0 | 0.45 $d^{-1}$ |
| $r$ | *Alteromonas* “helping” half saturation constant | >0 | $1 \text{ x } 10^{8}$ cells $L^{-1}$ |
| $x_\pi$, $x_s$ | Phytoplankton carbon exudation rate | >0 | $1 \text{ x } 10^{-16}$ mol $cell^{-1}$ $d^{-1}$ |

$$\frac{\Delta C}{\Delta t} = -q_C \left( \mu_A \left( \frac{P}{k_a + P} \right) \left( \frac{C}{k_c + C} \right) A \right) - \omega C$$

Since there is no positive term, there is no mechanism by which $C$ can increase above 0. Setting $C$ to 0 in all equations and solving for equilibrium (represented by “hat” variables with capital letters) gives:

$$0 = \omega (p_0 - \hat{P})$$

$$0 = -\omega \hat{A}$$

The only solution is thus: $\{\hat{P} = p_0,\ \hat{C} = 0,\ \hat{A} = 0\}$. As expected without phytoplankton-derived $C$, *Alteromonas* goes extinct in the model.

Considering *Parasynechococcus* pure cultures, equations (3) and (5) zero out and equations (1) and (2) can be simplified as follows:

$$\frac{\Delta P}{\Delta t} = \omega (p_0 - P) - q_s \left( \mu_s \left( \frac{P}{k_s + P} \right) S \right) \quad (6)$$

$$\frac{\Delta C}{\Delta t} = x_s S - \omega C \quad (7)$$

Setting the differentials to 0 to solve for equilibrium, we can derive $\hat{P}$ from equation (4) as a simple function of *Parasynechococcus* Monod growth parameters and system dilution rate $\omega$:

$$\hat{P} = \frac{\omega k_s}{\mu_s - \omega} \quad (8)$$

We may then solve equation (6) to get $\hat{S}$:

$$\hat{S} = \frac{\omega (p_0 - \hat{P})(k_s + \hat{P})}{q_s \mu_s \hat{P}} = \frac{p_0 (\mu_s - \omega) - k_s \omega}{q_s (\mu_s - \omega)} \quad (9)$$

Finally, we can substitute into equation (7) to get $\hat{C}$:

$$\hat{C} = \frac{x_s}{\omega} \hat{S} = \frac{x_s (p_0 (\mu_s - \omega) - k_s \omega)}{\omega q_s (\mu_s - \omega)}$$

By setting equation (9) to 0 we can solve for conditions where *Parasynechococcus* will go extinct:

$$\mu_s < \frac{\omega (p_0 + k_s)}{p_0} \quad (10)$$

Based on our assumption that $p_0 >> k_s$, this reduces to $\mu_s < \omega$, another constraint of the model. Thus, under our system, there is no condition where *Parasynechococcus* will go extinct in pure culture.

For *Prochlorococcus* pure cultures, equations (4) and (5) zero out and the remaining equations reduce to:

$$\frac{\Delta P}{\Delta t} = \omega(p_0 - P) - q_\pi \left( \mu_\pi \left( \frac{P}{k_\pi + P} \right) \Pi \right) \quad (11)$$

$$\frac{\Delta C}{\Delta t} = x_\pi \Pi - \omega C \quad (12)$$

$$\frac{\Delta \Pi}{\Delta t} = \mu_\pi \left( \frac{P}{k_\pi + P} \right) \Pi - d\Pi - \omega \Pi \quad (13)$$

Solving for equilibrium conditions, we derive $\hat{P}$ from equation (13):

$$\hat{P} = \frac{k_\pi (d + \omega)}{(\mu_\pi - d - \omega)}$$

We then solve equation (11) for $\widehat{\Pi}$, or equilibrium *Prochlorococcus*:

$$\widehat{\Pi} = \frac{\omega(p_0 - \hat{P})(k_\pi + \hat{P})}{q_\pi \mu_\pi \hat{P}} = \frac{\omega(k_\pi \omega + p_0(\omega - \mu_\pi) + d(k_\pi + p_0))}{q_\pi (d + \omega)(d + \omega - \mu_\pi)} \quad (14)$$

Finally, substituting into equation (12) gives $\hat{C}$:

$$\hat{C} = \frac{x_\pi}{\omega} \widehat{\Pi} = \frac{x_\pi (k_\pi \omega - p_0(\mu_\pi - \omega) + d(k_\pi + p_0))}{q_\pi (d + \omega)(d + \omega - \mu_\pi)}$$

As for *Parasynechococcus*, we can set equation (14) to 0 to solve for conditions that result in *Prochlorococcus*’ extinction:

$$\mu_\pi < \frac{(\omega + d)(k_\pi + p_0)}{p_0} \quad (15)$$

Assuming that $p_0 >> k_\pi$, this reduces to $\mu_\pi < \omega + d$. Thus, the maximum growth rate of *Prochlorococcus* must exceed the sum of the dilution and death rates to survive on its own. Below this, it requires help from *Alteromonas* (and will always benefit from the presence of *Alteromonas*, which reduces the death rate in a concentration-dependent manner).

Figure A1 shows numerical simulations using default values for *Alteromonas*, *Parasynechoccus*, and *Prochlorococcus* pure cultures, as well as the effect of the $d$ parameter on *Prochlorococcus* equilibrium abundance.

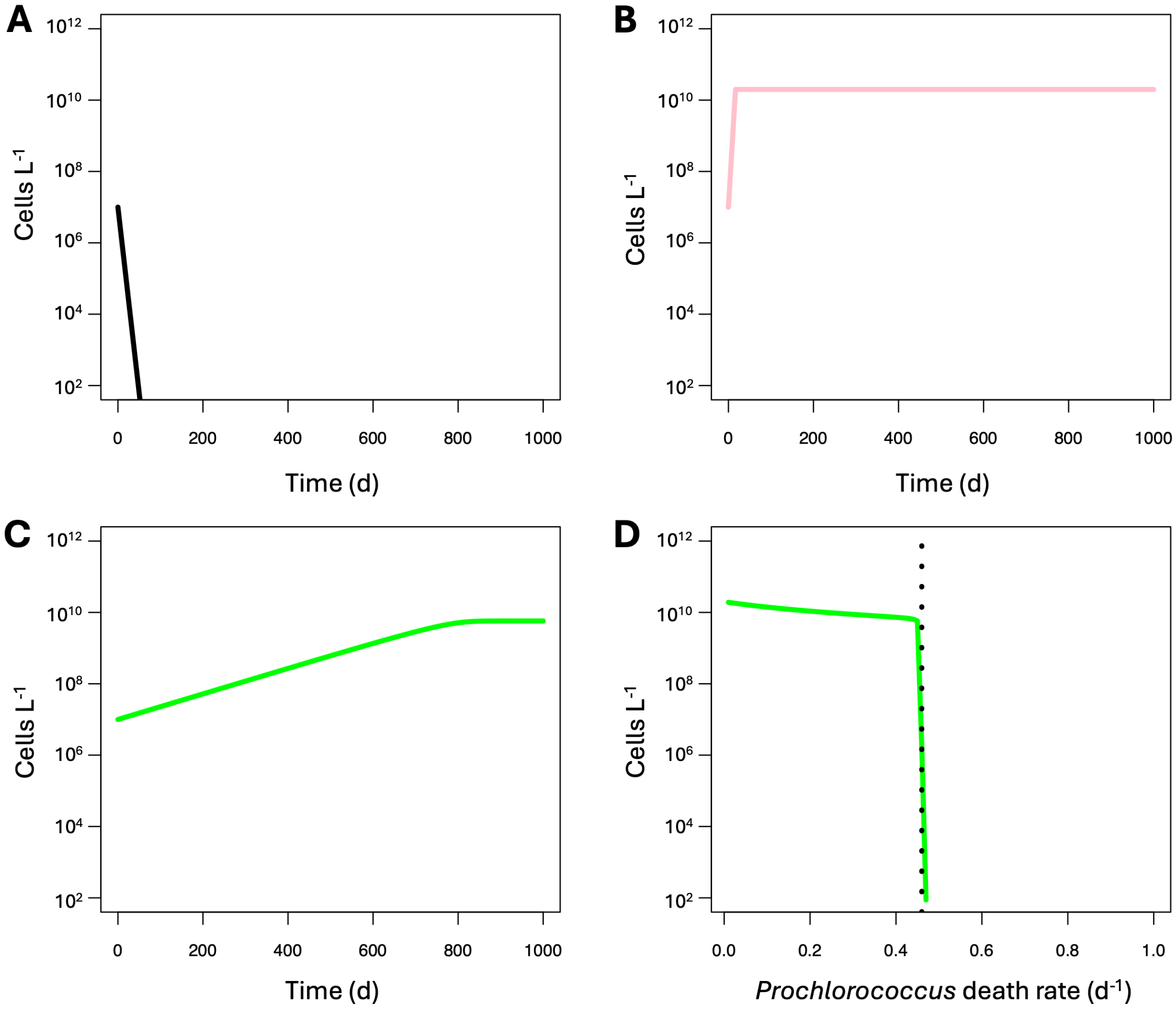


**Figure A1. Single-species model simulations.** The plots in panels (A) through (C) show the time course of cell density in cultures containing only (A) *Alteromonas*, (B) *Parasynechococcus*, or (C) *Prochlorococcus*. All numerical simulations used the parameters and/or starting values in Table S1. Panel (D) shows the effect of the $d$ parameter on the equilibrium cell density of *Prochlorococcus*, with the vertical dotted line representing the extinction condition $d = \mu_\pi - \omega$.

***Two-way equilibria.*** We next examine the conditions for coexistence of each pair of organisms. First, we consider co-cultures with only *Prochlorococcus* and *Parasynechococcus*. In this case, equation (5) zeroes out and equation (3) reduces to the form shown in equation (13). Again, equation (4) can be solved for $\hat{P}$, yielding equation (8). $\Pi$ cancels out from equation (13); substituting in equation (8) for $\hat{P}$ yields

$$k_\pi = k_s \frac{\omega(\mu_\pi - d - \omega)}{(d + \omega)(\mu_s - \omega)} \quad (16)$$

which contains only parameter values. Thus, equilibrium is only possible when this narrow parameter condition is true – an extremely unlikely and evolutionarily unstable scenario. Any deviation from this condition results in one or both species going extinct (Fig. A2).

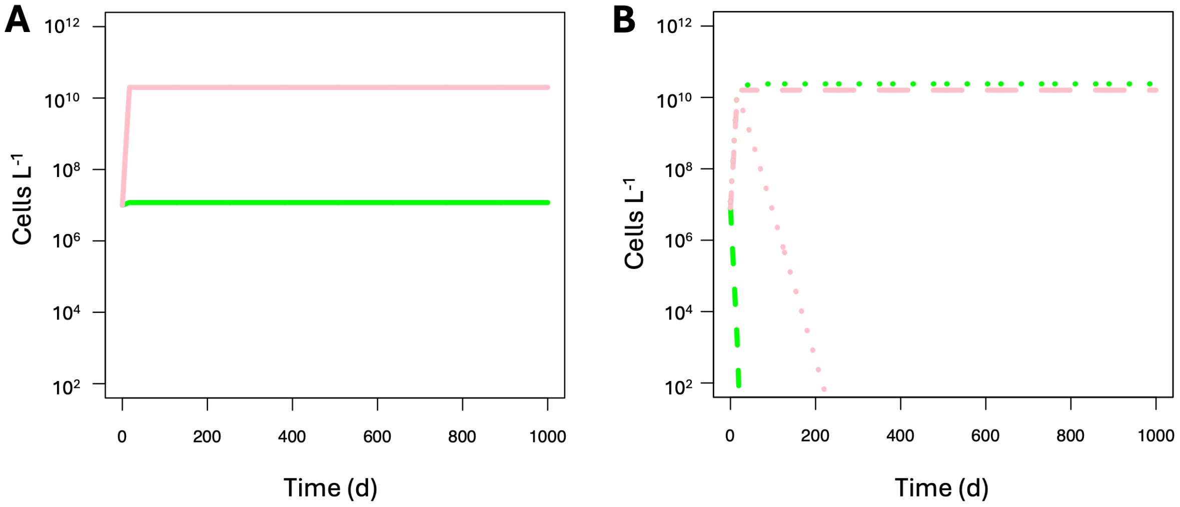


**Figure A2. *Prochlorococcus*/*Parasynechococcus* co-cultures are not stable.** The plots show cell densities of *Prochlorococcus* (green lines) and *Parasynechococcus* (pink lines) over time in numerical simulations based on our model. (A) In this simulation, standard values (Table S1) were used for all parameters except that $k_\pi$ was set to the singular value that fulfills the equilibrium condition in equation (16). (B) Two simulations are depicted; using all standard values (dashed lines) or with the *Prochlorococcus* Black Queen death parameter set to 0 (dotted lines). Both conditions violate equation (16) and result in one of the cyanobacteria being driven to extinction.

In co-cultures with *Parasynechococcus* and *Alteromonas*, we introduce the condition of dependency of the heterotroph on the phototroph for organic C inputs. Equation (3) zeroes out and equations (1) and (2) reduce to

$$\frac{\Delta P}{\Delta t} = \omega(p_0 - P) - q_s\left(\mu_s\left(\frac{P}{k_s + P}\right)S\right) - q_a\left(\mu_a\left(\frac{P}{k_a + P}\right)\left(\frac{C}{k_c + C}\right)A\right) \quad (17)$$

$$\frac{\Delta C}{\Delta t} = x_s S - q_C\left(\mu_A\left(\frac{P}{k_a + P}\right)\left(\frac{C}{k_c + C}\right)A\right) - \omega C \quad (18)$$

Again, equation (4) can be solved for $\hat{P}$, yielding equation (8). Equation (5) may then be set to 0 and solved to yield $\hat{C}$:

$$\hat{C} = \frac{k_c(k_a(\mu_s - \omega) + k_s\omega)}{k_s(\mu_a - \omega) - k_a(\mu_s - \omega)} \quad (19)$$

We can substitute equations (8) and (19) into equation (18) to derive an expression for $\hat{A}$ in terms of $\hat{S}$, which we then substitute along with the other solutions into equation (17) to complete the system. We simplified the resulting $\hat{A}$ equation by removing additive terms that are small within our constraints (e.g., $p_0 \gg k_s, \mu_a \gg \mu_s$; the minimal impact of these simplifications was confirmed by numerical simulation):

$$\hat{A} = \frac{p_0 x_s}{\omega q_c q_s + q_a x_s}$$

We did the same to $\hat{S}$, obtaining

$$\hat{S} = \frac{\omega p_o q_c}{\omega q_c q_s + q_a x_s}$$

Since all of the remaining parameters are constrained to be > 0, there are no solutions that would allow extinction of either organism from one of these co-cultures. Indeed, the two coexist at an easily calculated *Alteromonas*:*Parasynechococcus* ratio $x_s/\omega q_c$, roughly defined by the amount of C available divided by the amount of C required to produce an *Alteromonas* cell (Fig. A3).

Finally, we examine the two-way coexistence of *Prochlorococcus* and *Alteromonas*. In the absence of *Parasynechococcus* there is no straightforward way to solve for equilibrium conditions, as no equation set to 0 contains only a single integrated variable. Indeed, attempts to symbolically solve the equilibrium state for the system failed or produced extremely complex solutions that were difficult to interpret. Attempts to introduce simplifications to make the system more mathematically tractable resulted in poor agreement with numerical simulations.

Since our interest was primarily in the conditions which would allow coexistence vs. exclusion of one or the other species, we began by examining parameter values that would exclude *Prochlorococcus* in a unialgal culture ($\mu_\pi < \omega + d$). Numerical simulations fulfilling this inequality, with otherwise standard parameters from Table A1, resulted in the extinction of both organisms (Fig. A4). Observing the impact of C exudation on the *Alteromonas*:*Parasynechococcus* ratio, we reasoned that parameters that increased the C supply, increased the number of *Alteromonas* cells that could be produced with the available nutrients, or that increased the helping ability per cell would be able to rescue *Prochlorococcus*. We therefore scanned a broad range of realistic values for each model parameter under the exclusionary condition $\mu_\pi = 0.99\,(\omega + d)$. We discovered that only three parameters controlled the ability of *Alteromonas* to rescue *Prochlorococcus*: $x_\pi$, the rate of C exudation by *Prochlorococcus*; $r$, the half-saturation constant for helping by *Alteromonas*; and $q_c$, the C quota per *Alteromonas* cell (Fig. A5). Both $x_\pi$ and $q_c$ were also determinants

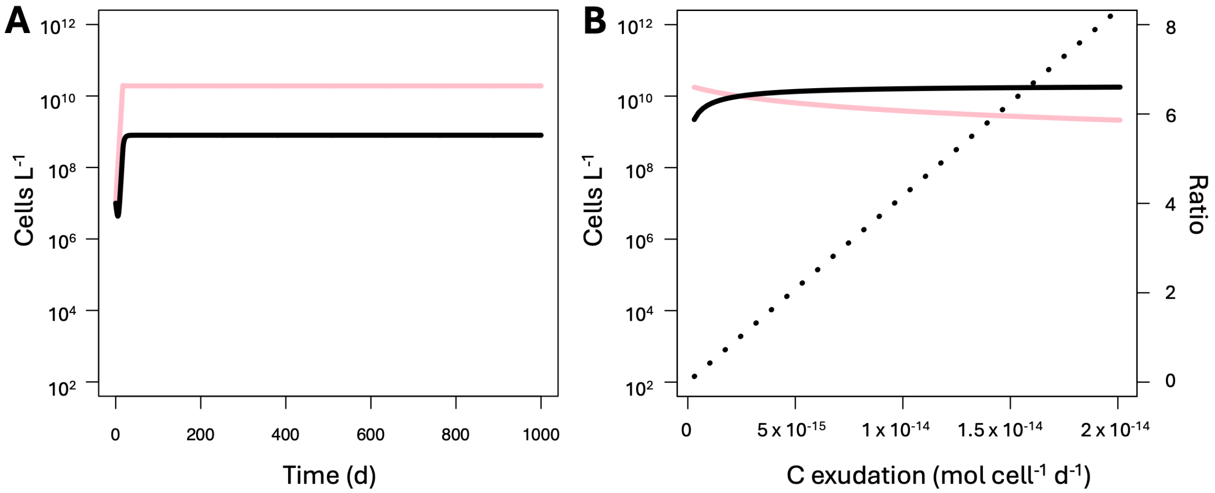


**Figure A3. Carbon exudation controls the balance between *Alteromonas* and *Parasynechococcus* in co-culture.** The plots show cell densities of *Parasynechococcus* (pink lines) and *Alteromonas* (black lines) in numerical simulations based on our model. (A) In this simulation, standard values (Table S1) were used for all parameters and cell densities are plotted over a 100 d time course. (B) Here we scanned values of the C exudation parameter $x_s$ and plotted the equilibrium densities of the two organisms at each value, as well as the *Alteromonas*:*Parasynechococcus* ratio (dotted black line).

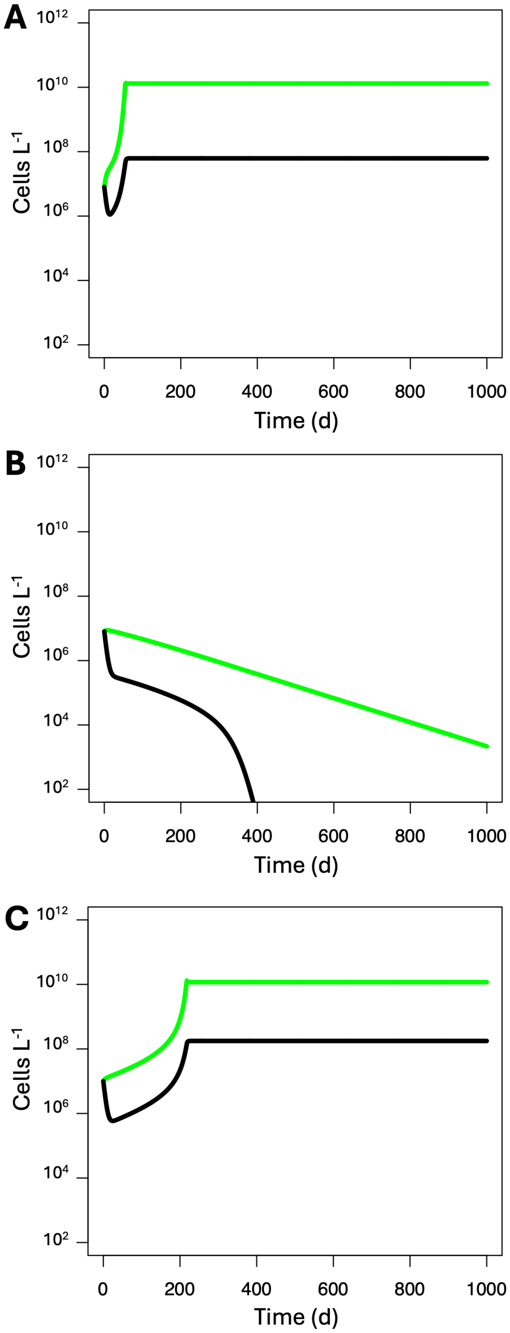


**Figure A4. *Alteromonas* rescues *Prochlorococcus* from extinction.** (A) Two-way cultures reach a stable equilibrium under the standard parameters in Table S1. (B) When $\mu_\pi = 0.99\ (\omega + d)$, both organisms go extinct. (C) Under the same restrictive condition but with the half-saturation helper constant $r$ lowered by an order of magnitude, *Prochlorococcus* is rescued.

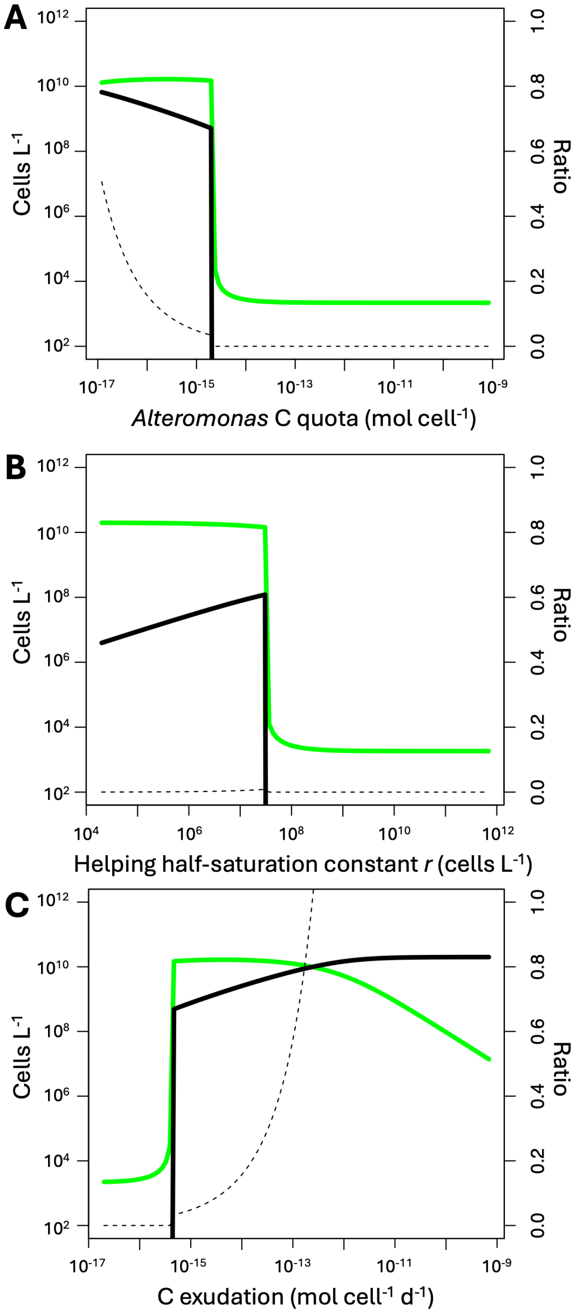


**Figure A5. Influence of model parameters on *Prochlorococcus* rescue.** When simulations were conducted under the extinction conditions shown in Fig. S4B, the organisms could be rescued by changing three model parameters: (A) the C quota per *Alteromonas* cell $q_c$; (B) the half-saturation constant for *Alteromonas*' helping ability $r$; and (C) the C exudation rate per *Prochlorococcus* cell $x_\pi$.

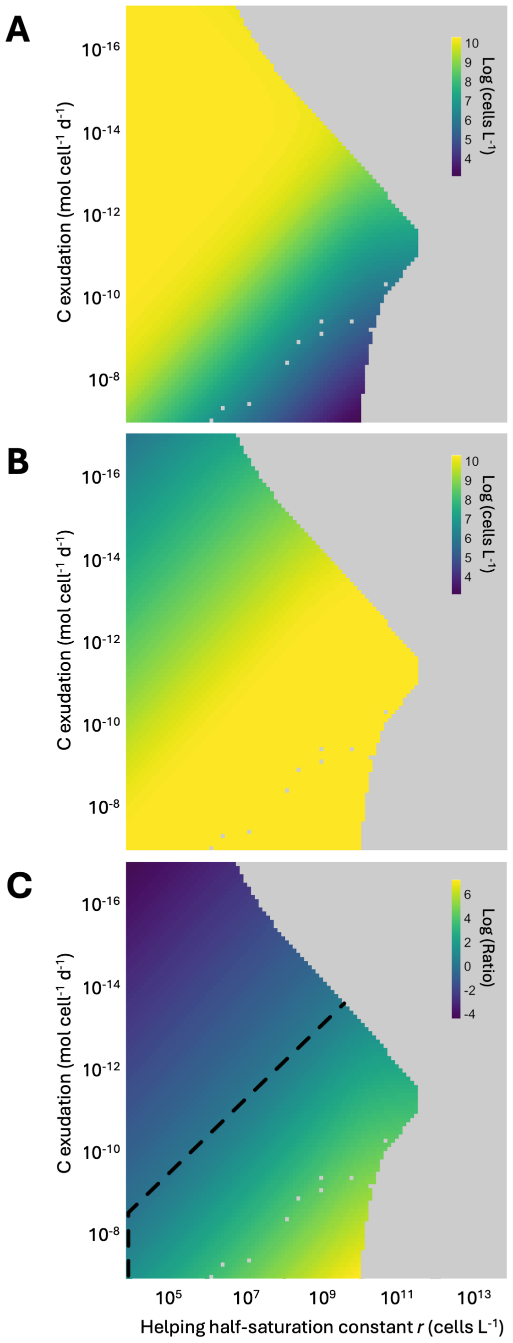


**Figure A6. Influence of carbon exudation and helper ability on the coexistence of *Prochlorococcus* and *Alteromonas*.** Numerical simulations were performed across 10 orders of magnitude of the model parameters $x_\pi$ (y axis) and $r$ (x axis). (A) Color intensity represents log *Prochlorococcus* density at each pair of parameter values. (B) As (A) but for log *Alteromonas* density. (C) Color represents the log ratio of *Alteromonas* to *Prochlorococcus*; the dashed line indicates the isopleth of equal density. In all panels, gray indicates extinction of both organisms.

of the *Alteromonas*: *Parasynechococcus* ratio; they work here because they change the abundance of *Alteromonas* without increasing competition with *Prochlorococcus*. The $r$ parameter, on the other hand, simply increases the effectiveness of each *Alteromonas* cell, improving the helping ability without the need for more cells.

We next consider the evolutionary consequences of the relationship suggested by this model. Reasoning that C quota is relatively invariant for a particular bacterial taxon, we narrowed our focus on $x_\pi$ and $r$ and investigated how they interacted in our model. Scanning across values of both, we found that they produced a Pareto front (Fig. A6); if *Prochlorococcus* provided too little C, or if *Alteromonas* provided too little help, both went extinct. Each of the two parameters represented factors under genetic control of one of the partners, and each organism’s fitness (measured by its share of P in the simulation) would be maximized by moving its trait value opposite the direction that favored coexistence (e.g., reducing C exudation or helper activity). Thus, for any given trait value of one partner, the other partner would be rewarded for moving closer to the Pareto front, and we thus expect the system to progress toward the edge of community collapse if it persists through evolutionary time. In the absence of a private benefit for not reducing these parameters to zero we would thus expect the system to eventually experience a “tragedy of the commons” resulting in mutual extinction.

While we were unable to obtain symbolic equilibrium solutions that would allow us to calculate explicit extinction conditions, our scans of parameter values suggested that, like with *Parasynechococcus*, there were no values within the acceptable ranges where *Prochlorococcus* could drive *Alteromonas* to extinction. In all cases where we observed extinction of one, we also observed extinction of the other species as well.

***Three-way equilibrium***. We at last turn to the coexistence of all three organisms in co-culture. As before, the equilibrium concentration of P is determined exclusively by *Parasynechococcus* and is given by equation (8). Substituting into equation (5) we derive equilibrium C:

$$\hat{C} = \frac{k_c(k_a(\mu_s - \omega) + k_s\omega)}{k_s(\mu_a - \omega) - k_a(\mu_s - \omega)} \quad (20)$$

Substituting equations (8) and (20) into equation (3) we obtain equilibrium *Alteromonas*:

$$\hat{A} = \frac{r\big(k_s\omega(\mu_\pi - \omega - d) - k_\pi(d + \omega)(\mu_s - \omega)\big)}{\omega\big(k_\pi(\mu_s - \omega) - k_s\omega(\mu_\pi - \omega)\big)} \quad (21)$$

Finally, we can substitute equations (8), (20), and (21) into equations (1) and (2) to solve for both equilibrium *Prochlorococcus* and *Parasynechococcus*. The resulting equations were highly complex, but we were able to simplify them by removing terms that were expected to be small within allowed ranges for our variables, e.g., due to the constraint $\mu_a >> \{\mu_\pi, \mu_s\}$ or because of multiple small constants being multiplied together in one additive term but not another:

$$\hat{S} = \frac{p_0 x_\pi \omega \big(k_\pi(\mu_s - \omega) - k_s(\mu_\pi - \omega)\big)^2 - d^2 k_s r \mu_\pi q_c q_\pi (k_\pi(\mu_s - \omega) + k_s\omega) + dr\big(k_s(\mu_\pi - \omega) - k_\pi(\mu_s - \omega)\big)\big(k_s\omega(\mu_\pi q_c q_\pi - q_a x_\pi) - k_\pi q_a x_\pi(\mu_s - \omega)\big)}{\big(k_s(\mu_\pi - \omega) - k_\pi(\mu_s - \omega)\big)\big(k_s(\mu_\pi \omega q_s x_\pi - \omega^2 q_s x_\pi - d\mu_\pi q_\pi x_s) - k_\pi \omega q_s x_\pi(\mu_s - \omega)\big)}$$

$$\hat{P} = \frac{d(k_\pi(\mu_s - \omega) + k_s\omega)\Big(\omega\big(k_\pi(\mu_s - \omega) - k_s(\mu_\pi - \omega)\big)(\omega q_c q_s r + p_0 x_s) + dr(k_\pi(\mu_s - \omega) + k_s\omega)(\omega q_c q_s + q_a x_s)\Big)}{\omega\big(k_\pi(\mu_s - \omega) - k_s(\mu_\pi - \omega)\big)\big(x_\pi \omega q_s\big(k_\pi(\mu_s - \omega) - k_s(\mu_\pi - \omega)\big) + x_s d k_s \mu_\pi q_\pi\big)}$$

The minimal impact of the simplifications was confirmed by comparison with numerical simulations. Under the standard parameter values in Table A1, the three organisms reach a stable equilibrium together (Fig. A7A). Interestingly, the overall cell densities for all three organisms were generally higher in three-way than in two-way cultures (Fig. A7B). The sole exception to this trend was that *Alteromonas* did better in two-way coculture with *Prochlorococcus* than in three-way co-culture (i.e., after the addition of *Parasynechococcus*). We conclude from this observation that *Parasynechococcus*’ competition with *Alteromonas* diverts more P into *Prochlorococcus*, whose greater P efficiency leads to an increase in the overall cyanobacterial abundance and thus the amount of C available for *Alteromonas*.

We may now solve for the conditions that will cause each of the organism to become extinct. Setting the *Alteromonas* equilibrium solution to 0, we obtain:

$$k_\pi = k_s \frac{\omega(\mu_\pi - \omega - d)}{(d + \omega)(\mu_s - \omega)}$$

Because our model is constrained such that $k_\pi < k_s$, the fraction on the right side of the equation must be $\geq 1$. Setting the numerator equal to the denominator and rearranging gives us

$$\mu_s \geq \frac{\omega}{(d + \omega)} \mu_\pi$$

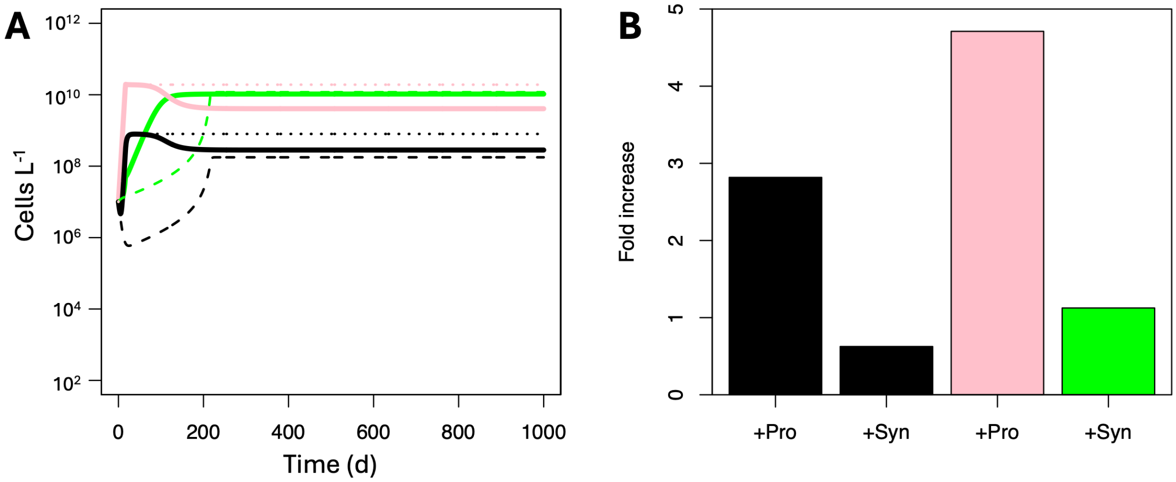


**Figure A7. Changes in cell density between two- and three-way co-cultures.** (A) Numerical simulations under standard parameter values (Table S1) for three-way cultures (solid lines), two-way *Prochlorococcus*/*Alteromonas* co-cultures (dashed lines), or two-way *Parasynechococcus*/*Alteromonas* co-cultures (dotted lines). (B) Fold change in three-way cell density for *Alteromonas* (black bars), *Parasynechococcus* (pink bar), and *Prochlorococcus* (green bar) compared to two-way co-cultures without *Prochlorococcus* (+Pro) or *Parasynechococcus* (+Syn).

Allowable parameters that fulfilled equations (22) and (23) did not, however, result in *Alteromonas*’ extinction in numerical simulations because they also inevitably resulted in the extinction of *Parasynechococcus*, which then reduced the system to a two-way equilibrium. Indeed, scanning across a wide variety of parameter values, we observed that there were no conditions where *Alteromonas* went extinct without one of the cyanobacteria also going extinct, resulting in a single-species equilibrium (Fig. A8). This observation was consistent with our analysis of two-way cyanobacterial cultures, which were unstable in the absence of *Alteromonas*. It was also consistent with our analysis of both kinds of two-way *Alteromonas* co-cultures, where there were no permissible conditions where only *Alteromonas* went extinct. Thus, we concluded that the coexistence of the two cyanobacteria in this system was obligately dependent on the action of *Alteromonas*.

We also computed the parameter values that led to extinction of one or the other cyanobacterium. Here, we set the equilibrium equations to 0 and solved for the value of the helper constant $r$ at which the cyanobacterium became extinct. For *Parasynechococcus* we obtained

$$r = \frac{x_\pi \left(k_\pi(\mu_s - \omega) - k_s(\mu_\pi - \omega)\right)^2}{d\left(d\mu_\pi k_s q_c q_\pi (k_\pi(\mu_s - \omega) + k_s\omega) - \left(k_s(\mu_\pi - \omega) - k_\pi(\mu_s - \omega)\right)\left(k_s\omega(\mu_\pi q_c q_\pi - x_\pi q_a) - x_\pi k_\pi q_a(\mu_s - \omega)\right)\right)}$$

and for *Prochlorococcus* we obtained

$$r = \frac{x_s p_0 \omega \left(k_s(\mu_\pi - \omega) - k_\pi(\mu_s - \omega)\right)}{\omega^2 q_c q_s \left(k_\pi(\mu_s - \omega) - k_s(\mu_\pi - \omega)\right) + d(k_\pi(\mu_s - \omega) + k_s\omega)(\omega q_c q_s + x_s q_a)}$$

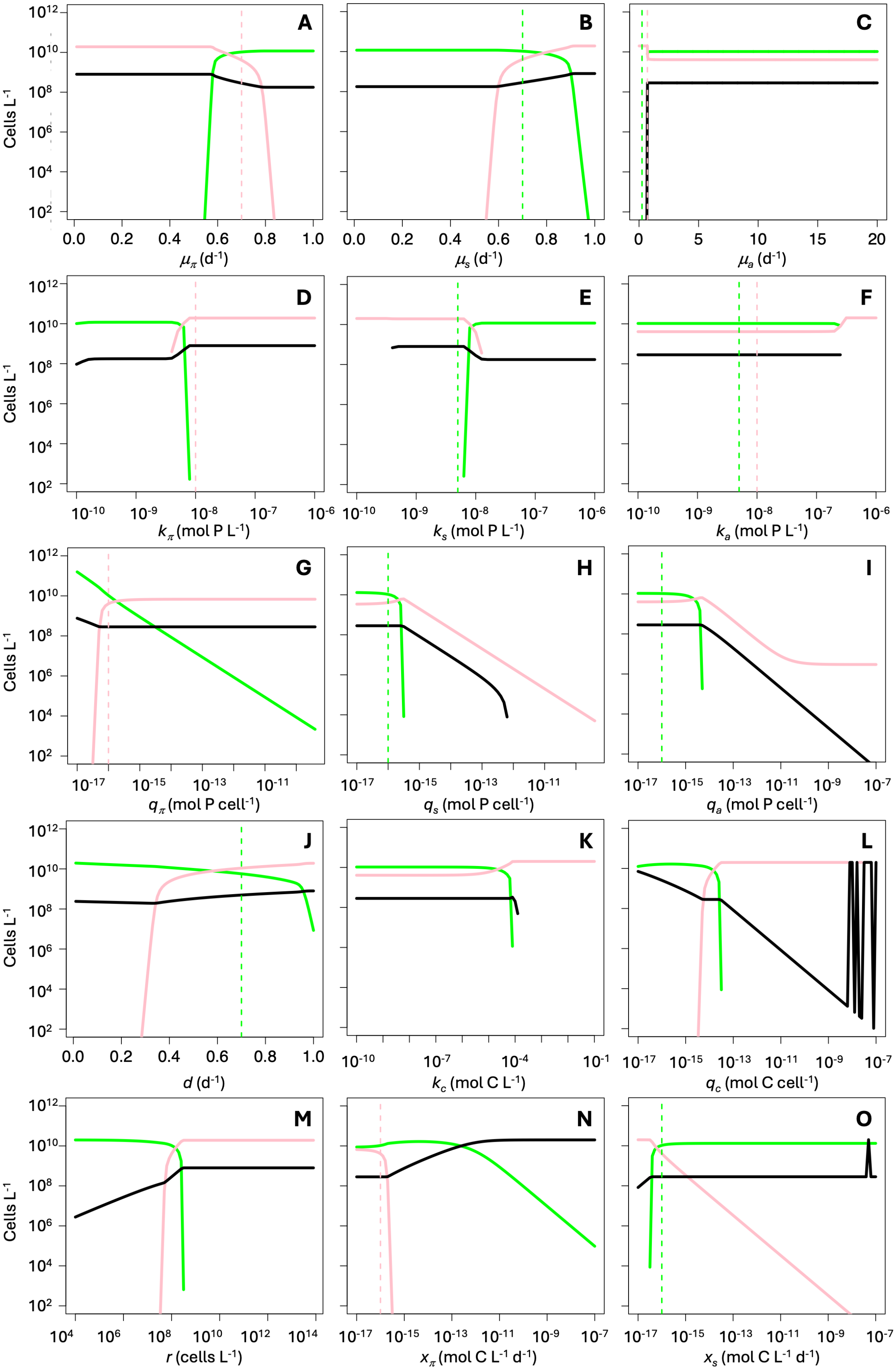

A
Cells $L^{-1}$
$10^{12}$ $10^{10}$ $10^{8}$ $10^{6}$ $10^{4}$ $10^{2}$
0.0 0.2 0.4 0.6 0.8 1.0
$\mu_\pi$ ($d^{-1}$)
B
0.0 0.2 0.4 0.6 0.8 1.0
$\mu_s$ ($d^{-1}$)
C
0 5 10 15 20
$\mu_a$ ($d^{-1}$)
D
Cells $L^{-1}$
$10^{12}$ $10^{10}$ $10^{8}$ $10^{6}$ $10^{4}$ $10^{2}$
$10^{-10}$ $10^{-9}$ $10^{-8}$ $10^{-7}$ $10^{-6}$
$k_\pi$ (mol P $L^{-1}$)
E
$10^{-10}$ $10^{-9}$ $10^{-8}$ $10^{-7}$ $10^{-6}$
$k_s$ (mol P $L^{-1}$)
F
$10^{-10}$ $10^{-9}$ $10^{-8}$ $10^{-7}$ $10^{-6}$
$k_a$ (mol P $L^{-1}$)
G
Cells $L^{-1}$
$10^{12}$ $10^{10}$ $10^{8}$ $10^{6}$ $10^{4}$ $10^{2}$
$10^{-17}$ $10^{-15}$ $10^{-13}$ $10^{-11}$
$q_\pi$ (mol P $cell^{-1}$)
H
$10^{-17}$ $10^{-15}$ $10^{-13}$ $10^{-11}$
$q_s$ (mol P $cell^{-1}$)
I
$10^{-17}$ $10^{-15}$ $10^{-13}$ $10^{-11}$ $10^{-9}$ $10^{-7}$
$q_a$ (mol P $cell^{-1}$)
J
Cells $L^{-1}$
$10^{12}$ $10^{10}$ $10^{8}$ $10^{6}$ $10^{4}$ $10^{2}$
0.0 0.2 0.4 0.6 0.8 1.0
$d$ ($d^{-1}$)
K
$10^{-10}$ $10^{-7}$ $10^{-4}$ $10^{-1}$
$k_c$ (mol C $L^{-1}$)
L
$10^{-17}$ $10^{-15}$ $10^{-13}$ $10^{-11}$ $10^{-9}$ $10^{-7}$
$q_c$ (mol C $cell^{-1}$)
M
Cells $L^{-1}$
$10^{12}$ $10^{10}$ $10^{8}$ $10^{6}$ $10^{4}$ $10^{2}$
$10^{4}$ $10^{6}$ $10^{8}$ $10^{10}$ $10^{12}$ $10^{14}$
$r$ (cells $L^{-1}$)
N
$10^{-17}$ $10^{-15}$ $10^{-13}$ $10^{-11}$ $10^{-9}$ $10^{-7}$
$x_\pi$ (mol C $L^{-1}$ $d^{-1}$)
O
$10^{-17}$ $10^{-15}$ $10^{-13}$ $10^{-11}$ $10^{-9}$ $10^{-7}$
$x_s$ (mol C $L^{-1}$ $d^{-1}$)

**Figure A8. Influence of model parameters on 3-way coexistence.** Each panel shows one model parameter swept across a range of values while other parameters remain at the standard conditions in Table S1. Equilibrium cell densities of *Prochlorococcus* (green), *Parasynechococcus* (pink), and *Alteromonas* (black) are shown. Vertical dashed lines show relevant reference parameters for comparison, demonstrating how changing competitive conditions affect coexistence: A, $\mu_s$; B, $\mu_\pi$; C, $\mu_s$ (pink) and $\mu_\pi$ (green); D, $k_s$; E, $k_\pi$; F, $k_s$ (pink) and $k_\pi$ (green); G, $q_s$; H, $q_\pi$; I, $q_s$ (pink) and $q_\pi$ (green); J, $\mu_\pi$; N, $x_s$; O, $x_\pi$.

The amount of carbon secreted by each cyanobacterium played a major role in determining these extinction values: the less C secreted by the competitor, the more helper activity per cell is required to sustain coexistence. We can rearrange the equations to determine the values of $x_\pi$ and $x_s$ that result in *Parasynechococcus* or *Prochlorococcus* extinction, respectively:

$$x_\pi = \frac{dr\mu_\pi k_s q_c q_\pi \left(\omega\big(k_s(\mu_\pi - \omega) - k_\pi(\mu_s - \omega)\big) - d\big(k_s\omega + k_\pi(\mu_s - \omega)\big)\right)}{\big(k_s(\mu_\pi - \omega) - k_\pi(\mu_s - \omega)\big)\big(k_\pi(\mu_s - \omega)(p_0\omega + drq_a) - k_s\omega(p_0(\mu_\pi - \omega) - drq_a)\big)} \quad (22)$$

$$x_s = \frac{r\omega q_c q_s \left(\omega\big(k_s(\mu_\pi - \omega) - k_\pi(\mu_s - \omega)\big) - d\big(k_s\omega + k_\pi(\mu_s - \omega)\big)\right)}{k_\pi(\mu_s - \omega)(p_0\omega + drq_a) - k_s\omega(p_0(\mu_\pi - \omega) - drq_a)} \quad (23)$$

Both of these equations share a complex term we will simplify as an “extinction coefficient” $X$, which is inversely related to helping ability ($r$) and cell yield per C ($q_c$) for *Alteromonas*, and positively related to the relative competitiveness of *Parasynechococcus*:

$$X = rq_c \frac{\left(\omega\big(k_s(\mu_\pi - \omega) - k_\pi(\mu_s - \omega)\big) - d\big(k_s\omega + k_\pi(\mu_s - \omega)\big)\right)}{k_\pi(\mu_s - \omega)(p_0\omega + drq_a) - k_s\omega(p_0(\mu_\pi - \omega) - drq_a)}$$

Substituting $X$ into equations (22) and (23) and plugging the values into our numerical simulations to determine the direction of the inequalities, we obtain the following extinction criteria:

$$x_\pi > \frac{d\mu_\pi k_s q_\pi}{k_s(\mu_\pi - \omega) - k_\pi(\mu_s - \omega)} X \quad (24)$$

$$x_s < \omega q_s X \quad (25)$$

Interestingly, *Parasynechococcus* goes extinct if *Prochlorococcus* produces too much C, whereas *Prochlorococcus* goes extinct if *Parasynechococcus* produces too little. Basically, the space for *Parasynechococcus* to exist arises when *Prochlorococcus* does not produce enough C to sustain a large enough *Alteromonas* population to increase its steady-state growth rate to parity with *Parasynechococcus*. *Prochlorococcus*, on the other hand, only goes extinct if *Parasynechococcus*’ C supplementation or population density drops below a certain threshold. While the $X$ parameter exerts a strong influence on the

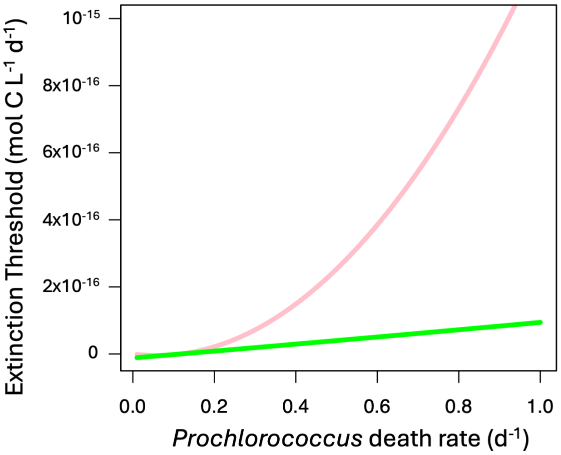


**Figure A9. The space for coexistence increases as *Prochlorococcus'* dependency on *Alteromonas* increases.** Lines represent the carbon exudation rate for the opposite cyanobacterium that leads to *Parasynechococcus* (pink line) or *Prochlorococcus* (green line) extinction.

model (parameter scans reveal numerous thresholds for other parameters that drive one or more partners extinct), it linearly affects the extinction criteria equally, creating a sliding window whose breadth is dictated by equations (24) and (25). Parameters that drive down the *Prochlorococcus* share of the population (e.g., $d$ and $q_p$) or increase the need for *Parasynechococcus* supplementation, give more room for coexistence. Fig. A9 shows how the gap between the extinction criteria increases as the *Prochlorococcus* death parameter $d$ increases, illustrating the widening window for coexistence as *Prochlorococcus* becomes more dependent on *Alteromonas*’ help. Fig. A10 shows the impact of changing $d$ across a broad range of exudation rates, revealing three sectors: top left, *Parasynechococcus* and *Alteromonas* two-way culture; bottom, *Prochlorococcus* and *Alteromonas* two-way culture; and top right, three-way culture. The bottom left quadrant reflects a transition between *Prochlorococcus* and *Parasynechococcus* two-way cultures that was not captured due to our mathematical simplifications, but reflects the point where *Prochlorococcus* exudes sufficient C to sustain a large enough *Alteromonas* population that it can permanently outpace *Parasynechococcus*.

There are several interesting features of this system from an evolutionary perspective. Clearly the core growth parameters ($\mu$, $k$, and $q$) have a substantial impact on the coexistence conditions (Fig. A8); however, these are likely already optimized for these organisms and reflect core constraints in terms of photosynthetic energy yield and surface area:volume ratio that cannot easily be improved evolutionarily. The system parameters $\omega$ and $p_0$ are physical constraints of the system and not amenable to evolutionary change. Thus, the targets for selection are the $x$ parameters and the Black Queen parameters $r$ and $d$. We expect both cyanobacteria to seek to maximize their growth efficiency by minimizing C loss, exerting downward pressure on the $x$ parameters. This process operating in *Prochlorococcus* actually increases the opportunity for *Parasynechococcus* to coexist. Similarly, *Prochlorococcus*’ Black Queen evolution toward dependence increases the tolerable range of C exudation rates that permit *Parasynecococcus* to exist. In principle, sufficient reduction of the *Parasynechococcus* C excretion rate could result in elimination of *Prochlorococcus*, but there are strong constraints (e.g., the need for overflow metabolism) preventing complete elimination of C excretion by either participant. Thus, the system appears to be evolutionarily robust, consistent with the stability of the system across the gradients examined in our laboratory experiments.

***The importance of the Black Queen interaction.*** Here we consider the stability of a three-way co-culture in the absence of the Black Queen interaction between *Prochlorococcus* and *Alteromonas*. Here, equations (2) and (3) become

$$\frac{\Delta C}{\Delta t} = x_{\pi}\Pi + x_s S - q_C\left(\mu_A\left(\frac{P}{k_a + P}\right)\left(\frac{C}{k_c + C}\right)A\right) - \omega C$$

$$\frac{\Delta \Pi}{\Delta t} = \mu_{\pi}\left(\frac{P}{k_{\pi} + P}\right)\Pi - \omega\Pi \quad (26)$$

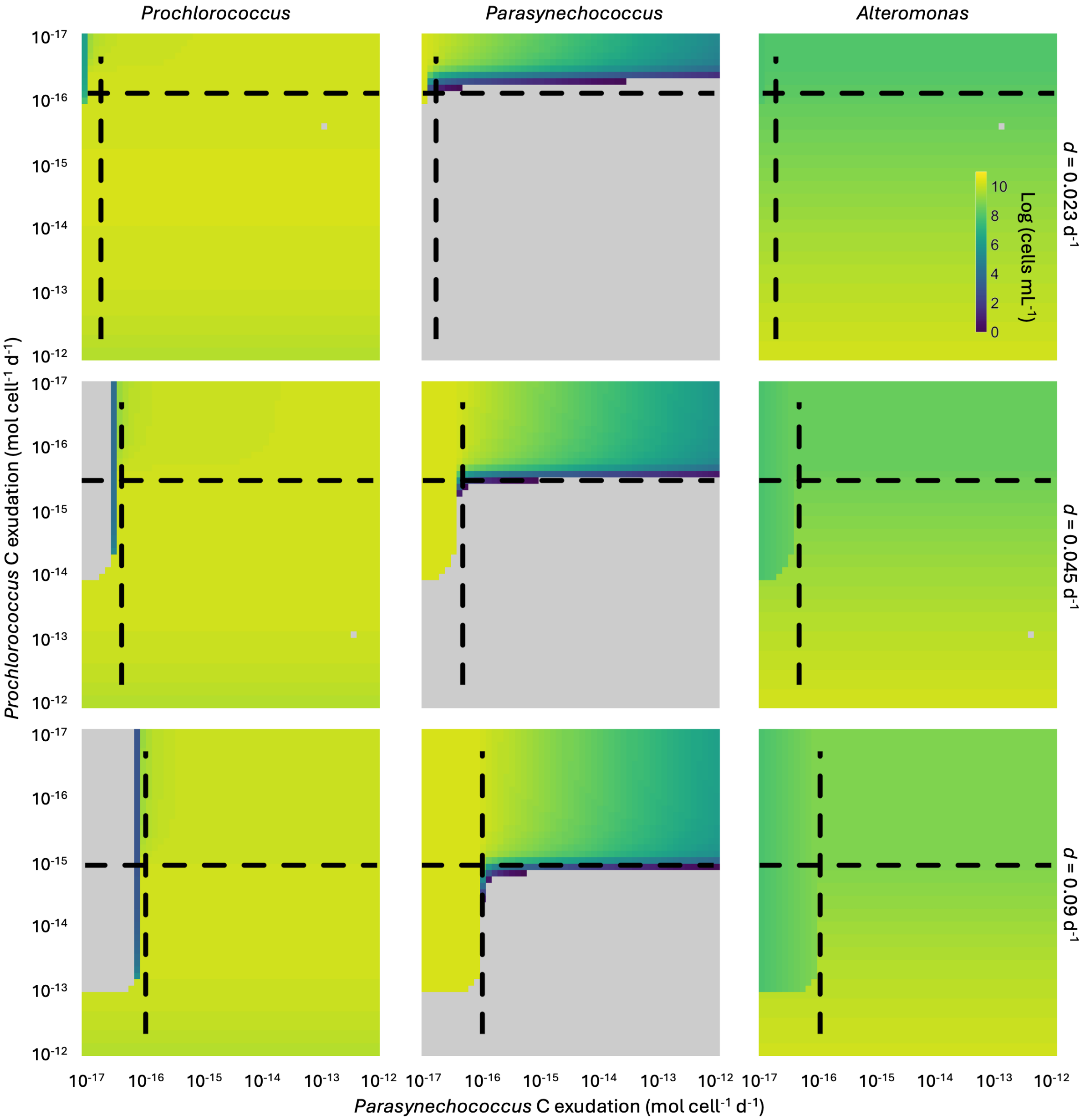



**Figure A10. Influence of C exudation on coexistence of the three organisms.** Each plot depicts cell density for one of the three organisms across a range of C exudation rates for each cyanobacterium. The rows represent different levels of the *Prochlorococcus* death rate parameter $d$. Estimates for the *Prochlorococcus* and *Parasynechococcus* extinction thresholds (vertical and horizontal dashed lines, respectively) divide the plots into sectors reflecting two-way and three-way culture stability.

Now, both equations (4) and (26) produce nearly identical equilibrium solutions for $P$, both of which can only be true if

$$k_s = k_\pi \frac{(\mu_s - \omega)}{(\mu_\pi - \omega)}$$

As in equation (16), this represents a very unstable equilibrium point which is unlikely to persist for long. One cyanobacterium will displace the other in short order, resulting in a two-way culture. Thus, we conclude that 3-way coexistence is obligately dependent on the Black Queen interaction.

***The importance of dynamic C exudation by* Prochlorococcus*.*** To conclude, we examine the impact of scaling *Prochlorococcus*' C exudation parameter $x_\pi$ based on the abundance of *Alteromonas*. Removing this parameter changes equation (2) to

$$\frac{\Delta C}{\Delta t} = x_\pi \Pi + x_s S - q_C \left( \mu_A \left( \frac{P}{k_a + P} \right) \left( \frac{C}{k_c + C} \right) A \right) - \omega C$$

Going through the same process to solve the three-way equilibrium condition in the absence of this dynamic simplifies the mathematics substantially. The solutions for equilibrium P, C, and *Alteromonas* are unchanged from the full model. Solving for *Prochlorococcus* and *Parasynechococcus* extinction conditions produces solutions with a shared $X$ extinction coefficient, as in our full model, but slightly altered:

$$X = \omega r q_c \frac{\omega \left( k_s (\mu_\pi - \omega) - k_\pi (\mu_s - \omega) \right) - d \left( k_s \omega + k_\pi (\mu_s - \omega) \right)}{k_\pi (\mu_s - \omega)(\omega (p_0 + r q_a) + d r q_a) - k_s \omega \left( p_0 (\mu_\pi - \omega) - r q_a (\mu_\pi - d - \omega) \right)}$$

The extinction conditions are now given as:

$$x_\pi > \frac{\mu_\pi k_s q_\pi}{k_\pi (\mu_s - \omega) + k_s \omega} X$$

$$x_s < q_s X$$

Here, the $d$ parameter has disappeared from the *Parasynechococcus* extinction threshold, greatly reducing the gap between the two criteria and generally reducing the opportunity for coexistence. Moreover, the remaining parameters reflect basic scramble competition parameters (growth rates, Monod constants) and therefore evolution will not tend to stabilize coexistence as efficiently as in our full model. Nevertheless, coexistence remains possible across a potentially broad range of parameters and is still strongly affected by the relative amount of C exuded by each phytoplankton.
